# Ligand barcoding identifies LRP1 as a receptor for VGF

**DOI:** 10.64898/2026.12.23.776224

**Authors:** Josh Tycko, Tatiana Schmid, Zachary Barsdale, Anne Liang, Jessica C. Co, John Hintze, Olivia G. Pembridge, Linda Hu, Xiaoli S. Wu, Luisa Quispe, Venya Khare, Lucy Xu, Erin E. Duffy, Alexandra M. Lish, Sebastian Krüttner, Edward Gelernt, Costanza Lo Cascio, Elsa Couvillon, Mariella G. Filbin, Tracy L. Young-Pearse, Katrine T. Schjoldager, Martin R. Pollak, Eric C. Griffith, Michael E. Greenberg

## Abstract

The cell surface interacts with a complex milieu of extracellular proteins. While such interactions play key roles in tissue homeostasis, plasticity, and disease, we lack scalable approaches for systematically mapping these associations. Here, we introduce Barcoded Ligand Sequencing (BLS) for massively multiplexed profiling of soluble ligand-cell interactions. BLS couples secreted protein domains, tiles, and mutant variants to dCas9 loaded with unique sgRNA barcodes, thereby enabling pooled screens in which cell-binding ligands are identified by barcode sequencing. dCas9 serves to display proteins as monomers and protect barcodes from cellular nucleases. Using bulk and single-cell BLS, we screened more than 95,000 barcoded elements comprising secreted protein domains and synthetic minibinder proteins across multiple cell types, identifying diverse cell type-selective ligands, including growth factors and a high-affinity *de novo* minibinder for the transferrin receptor. Further, BLS mapped a previously unrecognized cell-binding region within the neuroendocrine peptide precursor VGF, enabling the discovery of LRP1 as a cell surface VGF receptor. This finding links VGF, an activity-regulated secreted factor associated with cognitive resilience against neurodegenerative disease, to a lipoprotein receptor with established roles in neuronal physiology and neurodegeneration. Binding of VGF, or VGF mimetics, to LRP1 may slow neurodegeneration by redirecting LRP1 activity towards cognitive enhancement pathways.

## Introduction

Secreted protein-receptor interactions at the cell surface are a central mechanism of cellular information processing and intercellular communication. Human secreted proteins comprise over 4,000 protein species, including a wide variety of growth factors, neuromodulators, and cytokines, with many more proteins involved in cell-cell and cell-extracellular matrix interactions ^1–3^. These proteins have proven indispensable for diverse research, diagnostic, and therapeutic applications ^4^. However, the target cell types and receptors of many secreted proteins and their processed peptide fragments remain undefined due to the paucity of high-throughput methods for profiling ligand-cell interactions ^5,6^. Moreover, the expanding repertoire of computationally-designed synthetic minibinder proteins targeting surface receptors ^7,8^ has created a growing need for methods that can assess their binding efficiencies and specificities across diverse cell types.

Traditional cell-binding assays are low-throughput and labor-intensive, relying on individual fluorescently modified or radiolabeled protein ligands ^9^. Mass spectrometry-based protein barcoding ^10–12^ and sequencing-based protein display technologies, including phage, mRNA, and ribosome display ^13–17^, represent more scalable approaches that could potentially be adapted to study secreted protein domain libraries. However, these strategies face key limitations. Mass spectrometry is currently less sensitive than nucleic acid sequencing for the measurement of multiple ligands and cannot easily resolve ligands with similar sequences ^10–12^. Methods employing exposed nucleic acid barcodes, such as ribosome- and mRNA-display, must contend with nuclease-mediated degradation of their barcodes in live-cell contexts ^18–22^. Multicopy display systems such as phage display have been used to test peptide libraries on cells, but these methods can introduce binding artifacts due to avidity effects ^23–25^. Altogether, none of these methods enables testing large libraries of secreted protein tiles and mutant variants to map their cellular binding domains and interfaces.

To address these challenges, we envisioned Barcoded Ligand Sequencing (BLS) as a high-throughput platform for multiplexed measurement of ligand–cell interactions by combining recent advances in protein library synthesis and display. First, pooled oligonucleotide synthesis now permits encoding proteins of a sufficient length (70-120 amino acids) to contain complete folded binding domains of some characterized secreted proteins (e.g. EGF ^26^). Second, we reasoned that the high-affinity Cas9-sgRNA interaction ^27^ would provide an effective basis for protein ligand barcoding in the context of live cell pulldowns given that previous studies have shown that this approach is effective for studying purified protein interactions *in vitro* ^28,29^ and that the spacer region of Cas9-bound sgRNA is protected from exonuclease digestion ^30–33^. In this approach, proteins are expressed as fusions with nuclease-dead Cas9 (dCas9) to form a ribonucleoprotein (RNP) complex with unique sgRNA barcodes. To perform BLS, cells are exposed to such pooled RNP libraries, washed, and the retained barcodes analyzed by sequencing (**Figure 1A**). Thus, unlike all prior approaches, BLS enables pooled measurements of monomeric soluble ligands binding live cells.

**Figure 1.**
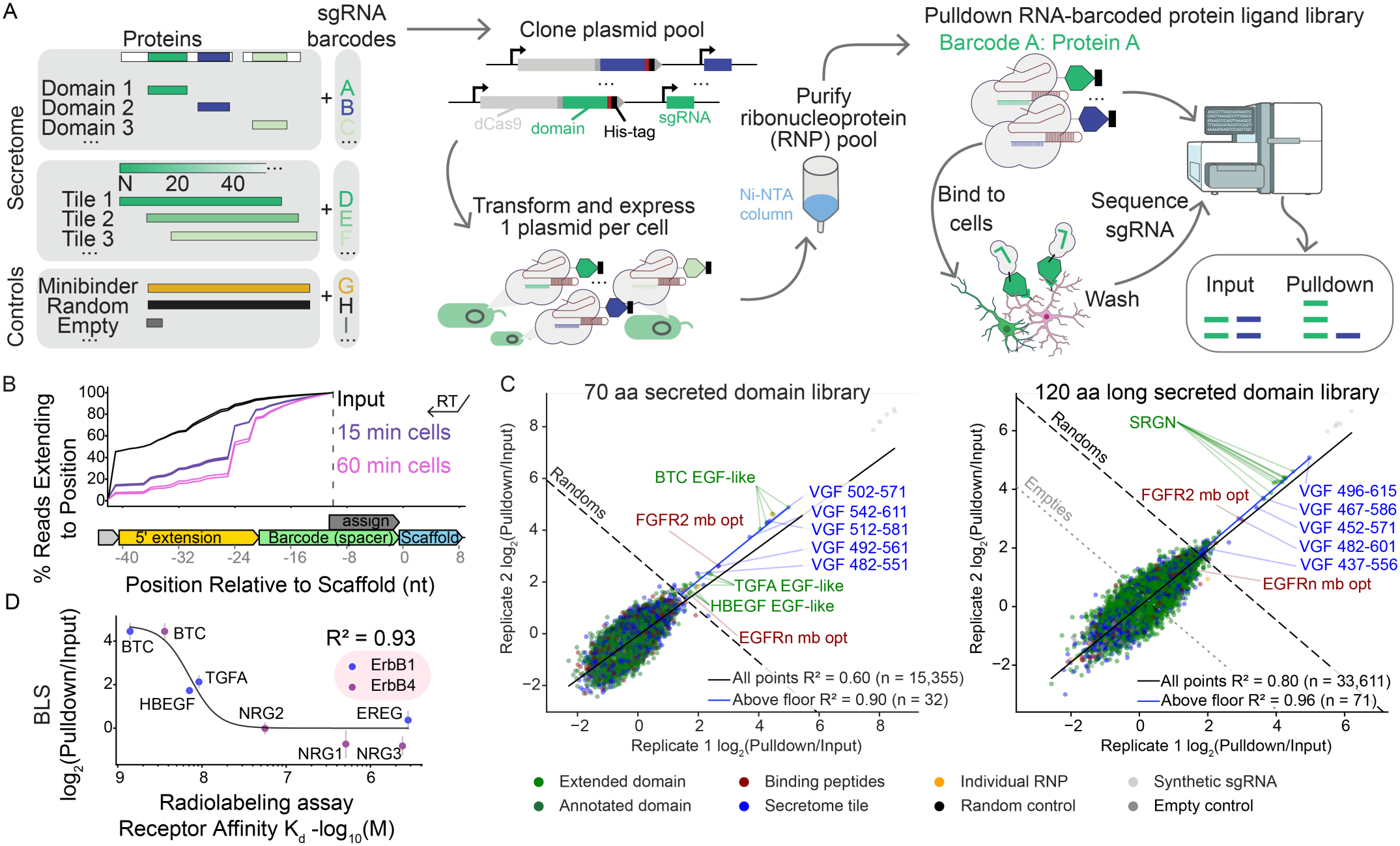
Barcoded Ligand Sequencing (BLS) identifies cell-binding ligands from an unbiased secretome screen. **(A)** BLS workflow. Secreted domains/tiles are fused to dCas9, linked to unique sgRNA barcodes, expressed in bacteria, purified as ribonucleoprotein complexes, applied to cells, and quantified by sgRNA sequencing after washout to measure enrichment versus input. **(B)** Base-resolution sgRNA stability analysis in pulldown samples from cortical cultures incubated at 37°C for 15 min or 1 h (*n*=2 biological replicates; mean 5,146 sgRNAs detected per replicate). RT, reverse transcription primer. **(C)** Replicate BLS enrichments for 70- and 120-aa secreted-domain libraries on mouse cortical cultures (*n*=2). Dashed lines indicate hit thresholds; synthetic sgRNAs serve as spike-in controls. **(D)** BLS-measured EGF ligand binding versus reported ErbB1/4 affinity ^26^. Points show means ± SD (*n*=3; 2–17 barcodes per element).

Here, we applied this approach to diverse cell types, including murine primary cortical cultures, human iPSC-derived neurons, and human peripheral blood mononuclear cells, and identified high-affinity binders, including endogenous secreted proteins and synthetic *de novo* minibinders. Of particular interest, BLS uncovered a previously uncharacterized cell-binding fragment of VGF, a secreted neuromodulator associated with cognitive resilience against neurodegeneration ^34–38^. This fragment enabled efficient pull-down and discovery of a VGF surface receptor – LRP1. This lipoprotein receptor is reciprocally involved in neurodegeneration due to its functions as a receptor for ApoE, amyloid and tau ^39–47^. To dissect the mechanism of this VGF-LRP1 interaction, we used BLS as a tool for deep mutational scanning and identified critical motifs in VGF that position it as a unique multivalent binder of the LRP1 β-propeller domains. These results establish BLS as a scalable platform for mapping extracellular protein-cell interactions at amino acid resolution, with applications spanning cell-surface biology, protein engineering, and targeted therapeutics.

## Results

### Production of barcoded secretome protein libraries

As an initial test of this strategy, we prepared three independently barcoded dCas9-fusion RNP complexes, fusing dCas9 to a positive control binder (an anti-CD32 single-chain variable fragment or Protein G) or to a short linker as an empty negative control. The corresponding sgRNA barcodes were expressed from the same plasmids to allow for co-expression in producer bacterial cells. RNPs were expressed, purified, and applied as a pooled mixture to K562 cells (**Supplementary Figure 1A-E**). After washing to remove unbound protein, sequencing the remaining cell-associated barcodes revealed barcode enrichments of ~8-fold relative to input for each of the two ligands (**Supplementary Figure 1F-I**), validating multiplexed cell-binding readout by sequencing.

To build large, secretome-spanning libraries of barcoded RNPs, we next designed two oligonucleotide libraries encoding secreted protein domains. The first library, which we called the secreted domain library, included all human secreted protein domains annotated in the Pfam database of up to 70 amino acids ^1^, covering 52% of all annotated human secreted protein domains. The second library, called the long secreted domain library, included domains up to 120 amino acids (81% coverage, **Supplementary Figure 2A**,**B**). Reasoning that Pfam annotations could miss uncharacterized cell-binding domains in the unannotated regions of proteins, we also tiled the entire coding sequence of 200 curated secreted proteins across the two libraries, including all 65 UniProt-annotated neuropeptide precursors. In total these two libraries encoded 21,485 distinct protein sequences as 59,995 elements, including minibinder positive controls and random-sequence and empty linker negative controls. These sequences were cloned into plasmid libraries and purified as recombinant barcoded RNPs. This process yielded pools with only 0.7–1.0% barcode dropout and co-transformation-mediated barcode swapping well below 3% (as measured with STOP controls; see **Methods**), which we deemed sufficiently high quality to advance to testing on cells (**Supplementary Figures 2C,D and 3A-D**).

### BLS identifies secreted factors that bind primary cortical cultures

Secreted neuromodulator proteins constitute a major, albeit incompletely mapped, communication channel in the central nervous system ^48–51^. To identify secreted proteins that bind neurons, we evaluated the binding profile of the barcoded protein libraries on primary mouse embryo (E16.5) cortical neuron cultures by BLS (**Supplementary Figure 4A**,**B**). Sequencing reads confirmed that the sgRNAs are chewed back from the 5′ end, with increasing degradation upon longer cell exposure, but the barcode in the spacer region was substantially protected, as predicted (**Figure 1B and Supplementary Figure 4C**). This degradation also removes the 5′ sgRNA extension used to prime barcode amplification ^29^, so we developed a one-sided PCR that primes only within the Cas9-protected region, recovering far more distinct barcode molecules from cell pulldowns (13% versus 93% mean sequencing saturation, **Supplementary Figure 4B**). We quantified ligand-cell binding as log_2_(Pulldown/Input) from sequencing counts, finding that binding enrichments correlated well across replicates, with the strongest binders reproducibly enriched >20-fold across independent barcodes (R^2^=0.90–0.96 for the 32–71 barcodes above the hit threshold, **Figure 1C and Supplementary Figure 5A-D**).

We conservatively called cell-binding hits by determining whether the independent barcodes for an element were concordantly enriched above a null set of random protein sequence controls (one-sided Welch’s t-test and Benjamini–Hochberg FDR<0.1 and mean enrichment over the hit threshold computed using the variance in the negative controls, **Methods**). These random controls in turn scored significantly above empty controls (**Supplementary Figure 5E**,**F**). Hits over this conservative hit threshold were rare (with only 0.15–0.22% of tiled secreted-protein elements and 0.02–0.16% of extended-domain elements exceeding the hit threshold in the two libraries) but highly reproducible. This rarity reflects the stringent threshold and wash conditions that retain only the strongest and most reproducible binders, the subset of ligands compatible with this display format, and the receptor repertoire of these cells.

The recovered hits reproduced across independently prepared RNP batches for neuronal cultures prepared on different days from different animals (Fisher’s exact test, p=1.3e-20, **Supplementary Figure 5A**,**B)**. A positive control, the optimized fibroblast growth factor receptor 2 (FGFR2) minibinder (K_D_=0.24 nM ^7^), cleared the hit threshold in both libraries by a wide margin (7-fold enrichment on average), whereas none of its mutated variants cleared it in either library, as expected (**Supplementary Figure 5G**,**H**). Another control, the optimized EGFRn minibinder (K_D_=1.2 nM ^7^), far exceeded the empty controls but was only marginally above the random controls, reflecting that some true binders do not surpass the conservative hit threshold. The libraries also include 411 KRAB domains, which derive from intracellular transcriptional repressors and should have no cell-surface target. None of this third class of negative controls were called as hits. Altogether, these results indicated that BLS can reproducibly isolate high-confidence cell-binding proteins from non-binders within large ligand libraries.

The secreted protein hits spanned diverse functional classes. We recovered three related ErbB receptor-binding EGF-like domains from secreted growth factors. Their BLS scores agreed with published radiolabeling assays that measured their affinities for soluble ErbB1/4 receptors ^26,52–54^ (R^2^=0.93, **Figure 1C,D**), whereby the strongest binding EGF-like domain, betacellulin (BTC), is the most enriched by BLS. Other hits included the proteoglycan Serglycin as well as a previously uncharacterized region in the neuroendocrine peptide precursor VGF. Thus, BLS can identify known secreted ligands and previously undescribed cell binders.

### BLS mutational scanning maps the betacellulin receptor-binding interface

To further probe the ability of BLS to report ligand-cell binding, we used a mutational-scanning approach to interrogate the sequence requirements for several of these hit ligands (R^2^=0.95 between biological replicates across 4,679 elements, **Figure 2A-C and Supplementary Figure 6A-C**). In the BTC growth factor, substitutions across the variable N-terminal region were largely tolerated, whereas substitutions in the conserved core of the EGF-like domain significantly reduced pulldown scores. These per-position scores significantly correlated with conservation and AlphaMissense pathogenicity scores, as expected for functionally important residues. Moreover, the BLS enrichments were highly correlated with the variants’ affinity for recombinant EGF receptor (EGFR) *in vitro* (Spearman ρ=-0.95 across *n*=8 BTC variants, **Figure 2D and Supplementary Figure 7A**,**B**). The same approach applied to the optimized FGFR2 minibinder showed substitutions in residues 50–57 significantly reduce scores; this span forms the FGFR-binding helix and contains the two residues most deeply buried at the interface in the minibinder–receptor co-structure (**Supplementary Figure 8A**,**B**). These results thus demonstrate that BLS mutational scanning can localize residues that are critical for ligand-receptor binding.

**Figure 2.**
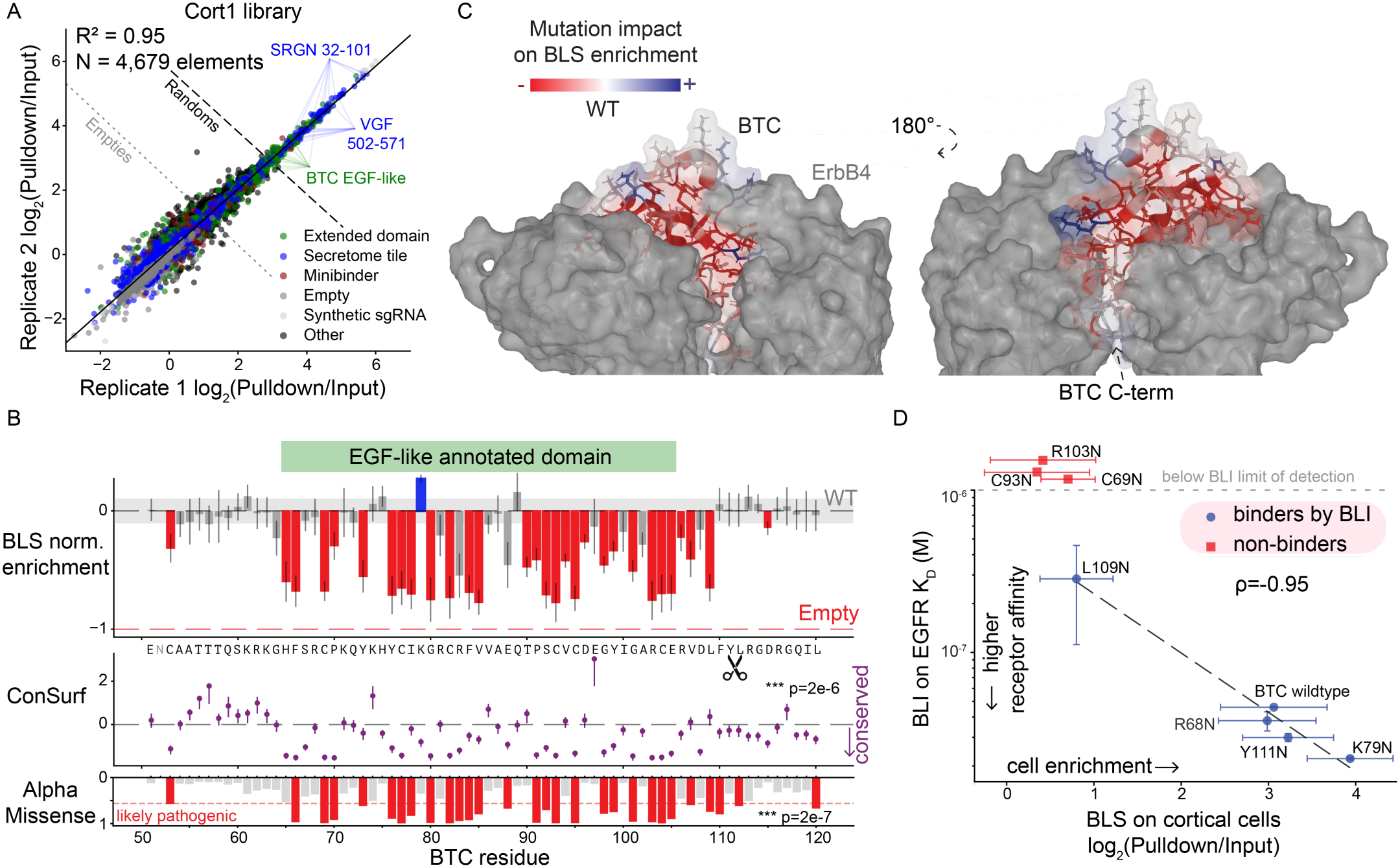
Mutational scanning maps the betacellulin receptor-binding interface. **(A)** Reproducibility of Cort1-library BLS on cortical cultures (2 of 3 biological replicates shown; 1 h, 37°C). **(B)** BTC N-scan mutational analysis. Each position in the 70-aa extended BTC domain, except N52, was substituted with asparagine. Bars show mean mutational effect ± SD (*n*=3–5 barcodes/mutant; 17 WT barcodes; 3 biological replicates). Significant decreases or increases versus WT are indicated with red or blue bars, respectively, for variants with two-sided Welch’s *t*-test p<0.01 and effects outside the WT ±1 SD interval. Dashed lines indicate mean empty-control and WT effects; shading indicates WT ±1 SD. The Pfam EGF-like domain and endogenous ADAM10 cleavage site are annotated ^52,137^. ConSurf conservation scores and AlphaMissense predictions for N substitutions are shown below. P-values are from two-sided Mann–Whitney U tests comparing positions with significantly reduced binding against all other positions. **(C)** BTC–ErbB4 structure (PDB 8U4J), with BTC residues colored by normalized BLS mutational effects. **(D)** Comparison of BLS enrichment with biolayer interferometry measurements of BTC-variant affinity for recombinant EGFR. Points show means ± SD (BLS: *n*=3 biological replicates; 4–5 barcodes/mutant, 17 WT; BLI: *n*=2 replicates at two analyte concentrations).

### HaloTag assays validate individual cortical ligands

To validate the pooled screens, we employed orthogonal methods to individually test whether several of the hit ligands bind neuronal cultures. First, we tagged select cell-binding domains with an N-terminal signal peptide and HaloTag ^55^ and a C-terminal hemagglutinin (HA) epitope tag. The resulting secreted fusion proteins were purified from mammalian Chinese hamster ovary (CHO) cells and incubated with cortical cultures. Subsequent immunostaining and flow cytometry confirmed that VGF-, serglycin-, and BTC-derived fusions bound cortical cultures in a manner in accordance with their BLS enrichments (**Figure 3A-C and Supplementary Figure 9A-H**). VGF- and serglycin-derived fusions bind MAP2+ neuronal dendrites and cell bodies, as well as SOX9+ glial progenitors, whereas BTC binding is largely restricted to SOX9+ cells. In line with this selectivity, untagged forms of BTC and the other EGF-like hits induce immediate-early gene expression in SOX9+ glia and increase the abundance of these cells, consistent with the known mitogenic effects of EGF-family ligands on astrocytes and neural progenitors ^56–58^ (**Supplementary Figures 10A-I and 11A-C**). Supporting a receptor-based explanation for this response, SOX9+ glial precursors exhibit the highest levels of EGFR expression ^59^ (**Supplementary Figure 12A**). Taken together, these findings establish BLS as an effective platform for the discovery of cell-binding proteins including functional signaling ligands.

**Figure 3.**
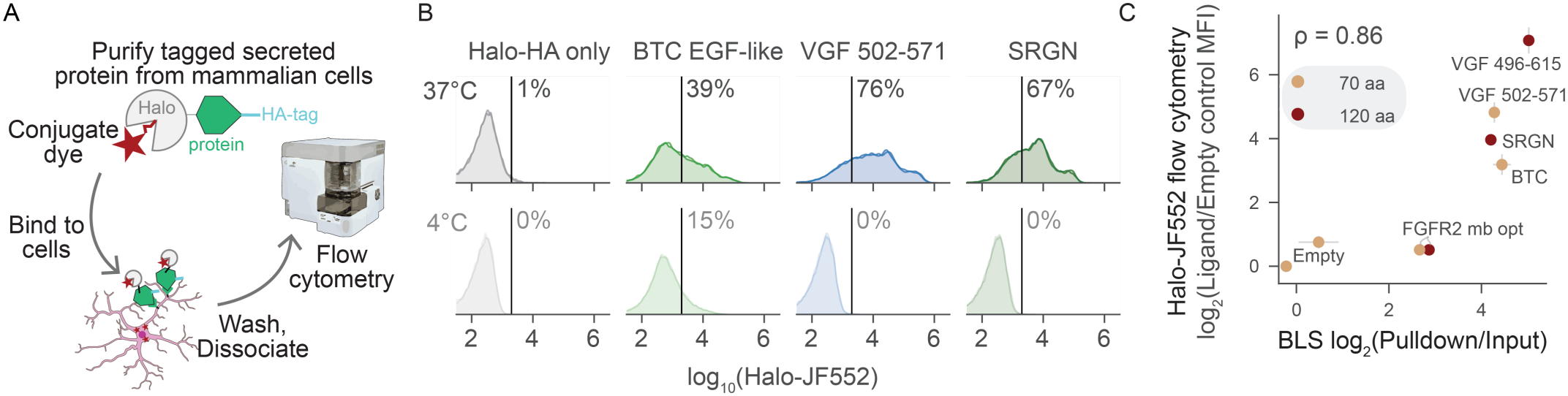
Individual HaloTag-ligands confirm BLS-identified cell-binding proteins. **(A)** Schematic of the flow-cytometry-based validation assay using recombinant HaloTag-domain-HA proteins. **(B)** DIV7 cortical cultures were treated with 180 nM JaneliaFluor552 (JF552)-conjugated HaloTag proteins for 1 h at 37°C or 4°C, washed, then dissociated and analyzed by flow cytometry (curves show *n*=2 biological replicates). **(C)** Comparison of pooled BLS enrichments with individual protein measurements by flow cytometry. Horizontal error bars show SD (*n*=1–4 barcodes with 2 screen replicates), and vertical error bars show range (*n*=2 biological replicates).

### BLS resolves the cell-type specificity of designed minibinders

To test whether BLS could report cell-type-specific interactions from complex cell mixtures, we focused on computationally designed minibinders. These compact, stable, single-chain affinity reagents have applications in research and targeted therapeutics ^7,8,60^ but are typically screened against purified target protein rather than on intact cells. We reasoned that BLS would enable pooled minibinder screening directly on live cells expressing endogenous receptors in their native context. We therefore applied a barcoded RNP library containing 146 published minibinders to human peripheral blood mononuclear cells (PBMCs), cortical cultures, and K562 cells, and confirmed that BLS binding profiles across the cell types separated in accordance with expression of the corresponding target receptors. In this regard, an optimized IL-7Rα minibinder binds strongly to PBMCs (enrichment +4.4, FDR 7.7e-8) but exhibits negligible binding to cortical cultures. By contrast, an FGFR2 minibinder shows the opposite binding pattern (+3.4, FDR 1.8e-5), matching target receptor transcript levels (**Supplementary Figure 13A-E**). These results provided a proof-of-principle that BLS can identify cell-type-specific ligands.

To test whether this approach could resolve ligand-cell binding events within a heterogeneous cell population, we adapted BLS to a single-cell format in which cell-bound sgRNA barcodes are sequenced alongside single-cell transcriptomes (**Figure 4A,B and Supplementary Figure 14A**,**B**). After applying the same library to PBMCs and performing stringent washing, we jointly recovered cellular transcriptomes and associated sgRNA barcodes using direct guide-RNA capture ^61^ (see **Methods**). Across two biological replicates, 890–1,189 cells were recovered, predominantly comprising T cells and monocytes, with a median of 11–19 sgRNA UMIs per cell (**Supplementary Figure 14A**,**C-E**). Single-cell BLS resolved distinct ligand-binding patterns: Protein G is enriched on monocytes, the optimized IL-7Rα minibinder selectively binds IL-7Rα–expressing T cells, and two gp130 minibinders bind both populations (**Figure 4B and Supplementary Figure 14E**). These enrichments were reproducible across independent sgRNA barcodes and biological replicates, and, despite sparse single-cell barcode counts, ligand abundance correlated with expression of the expected surface partner in individual cells for some interactions, including IL-7Rα minibinder–IL7RA binding (**Figure 4C and Supplementary Figure 14F**). Again, flow cytometry with individually expressed dCas9- or HaloTag-fusion proteins independently confirmed the cell-type-specificity of these interactions (**Figure 4D and Supplementary Figure 14G**,**H**). Thus, single-cell BLS recapitulated bulk ligand enrichment while additionally identifying the cell populations engaged by individual ligands and linking binding to endogenous receptor expression (**Supplementary Figure 14I**).

**Figure 4.**
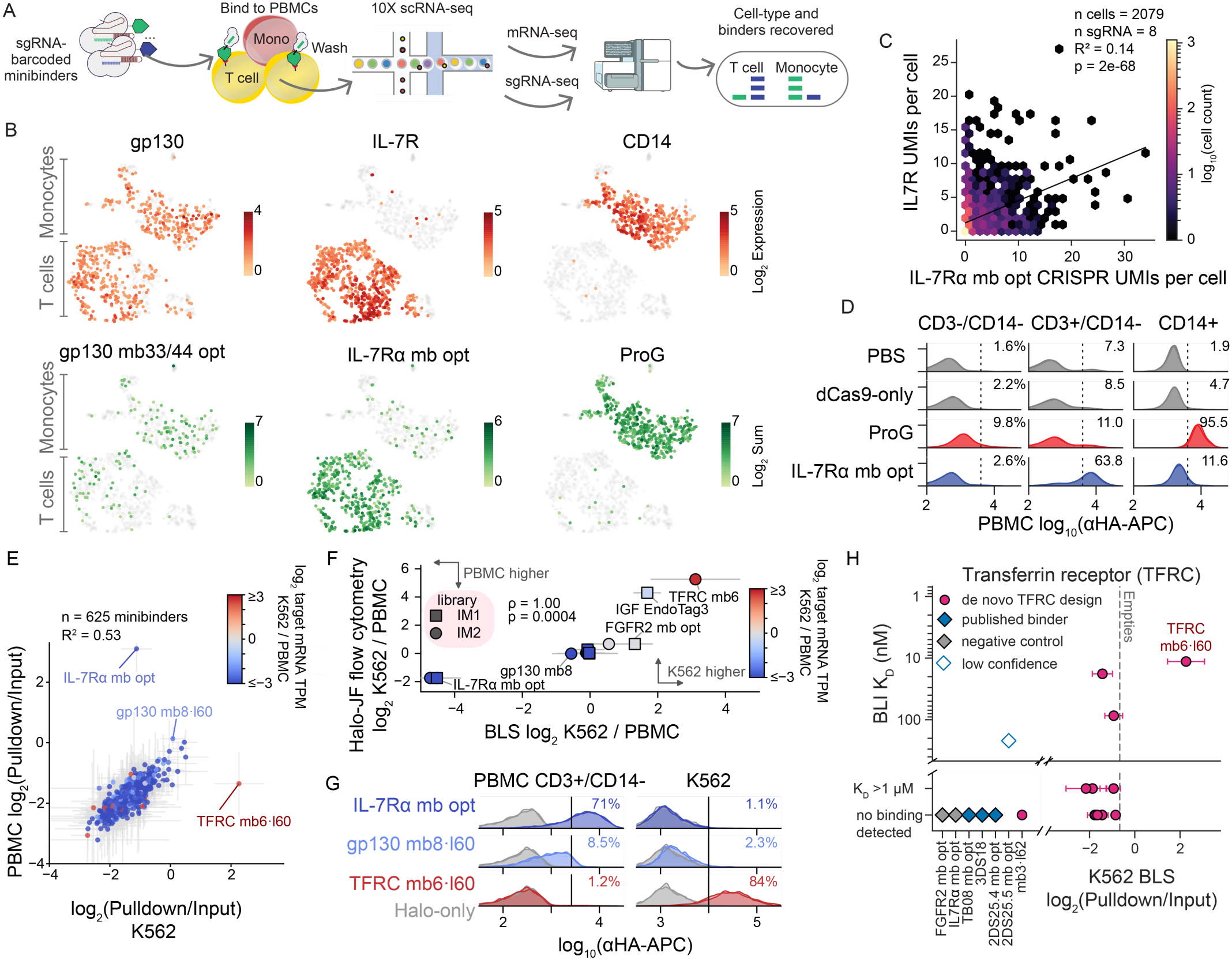
Bulk and single-cell BLS identify cell-type-specific minibinders. **(A)** Single-cell BLS workflow. PBMCs exposed to the IM1 RNP library were profiled by 10X scRNA-seq to jointly recover cellular transcripts and bound-ligand sgRNA barcodes. **(B)** t-SNE of aggregated single-cell screens (*n*=2), showing receptor mRNA expression (top) and summed ligand sgRNA counts (bottom); monocyte and T-cell clusters are indicated. **(C)** Per-cell correlation between *IL7R* mRNA and IL7Rα-minibinder sgRNA UMIs. **(D)** Flow cytometry validation of individual RNPs on PBMC subsets after ligand treatment (2 µg/mL) and anti-HA staining (*n*=2). **(E)** IM2 de novo minibinder enrichment on PBMCs versus K562 cells (*n*=2 K562, 3 PBMC; 1–10 barcodes/minibinder), shown as pairwise enrichment. **(F)** BLS enrichment versus HaloTag-ligand flow cytometry for individual minibinders, each shown as the log2 ratio between K562 cells and PBMCs. Shape shows BLS library, and color indicates the log2 ratio of the cognate target’s mRNA (RNA-seq TPM) between the two cell types. **(G)** Cells were treated with 45 nM HaloTag-minibinder fusions at 37°C for 1 h, washed, then stained with anti-HA-APC, with PBMCs co-stained with CD3-FITC and CD14-PE to gate the CD3+/CD14- population. Replicates drawn as curves, percentages show the fraction of cells above the threshold (n=2 replicates per protein). **(H)** BLS enrichment versus biolayer interferometry-measured affinity for TFRC minibinders. The dashed line denotes the BLS hit threshold.

### Large-scale screening of new synthetic minibinders

We next tested whether BLS could enable scalable discovery of *de novo* designed cell-binding proteins. Using an automated design pipeline, we generated 776 candidate minibinders targeting 20 receptors expressed on PBMCs and/or K562 cells and screened them in parallel by BLS (**Figure 4E**). Comparison across the two cell types identified receptor-appropriate binding profiles, including a transferrin receptor (TFRC) minibinder selectively enriched for binding to K562 cells (+2.3, FDR = 6.5 × 10−3), consistent with higher TFRC expression, and a gp130 minibinder enriched for binding to both cell types (**Figure 4E-G and Supplementary Figure 15A**,**B**). Individual validation by biolayer interferometry showed that the top BLS hits for TFRC and gp130 were also the highest-affinity designs tested, with K_D_ values of ~11 nM and 4.0 nM, respectively, which exceeded previously reported *de novo* minibinders against these receptors ^62–64^ (**Figure 4H and Supplementary Figure 15C**). By contrast, several weaker *in vitro* binders were not enriched by BLS. The BLS hits scored favorably by computational design metrics, but several similarly ranked designs failed to bind, indicating that *in silico* scores alone were insufficient to predict cell-surface binding (**Supplementary Figure 15D**). Thus, BLS enables pooled screening of hundreds of *de novo* designs directly on primary human cells to identify high-affinity binders.

### BLS maps a functionally uncharacterized VGF region that binds LRP1

BLS identifies ligands without requiring pre-existing information concerning the relevant receptor(s), and some BLS hits are orphan ligands without known receptors. To explore whether BLS could facilitate receptor discovery, we focused on the C-terminal region of VGF, which our initial screens showed binds strongly to murine cortical neurons (**Figure 5A**). VGF expression in neurons is strongly upregulated by diverse stimuli including neurotrophins, exercise, and learning ^65–67^ and VGF has recently garnered attention as a cognitive resilience factor during aging that could be protective against neurodegeneration ^34–37,68–75^. VGF C-terminal peptides are abundant in brain and cerebrospinal fluid ^70,75–79^, where their higher levels correlated with cognitive resilience ^36–38,68,69,71,75,80,81^. Inversely, VGF is among the single most reduced transcripts and proteins measured in Alzheimer’s disease patient brains ^34,80,82^. In a mouse model of Alzheimer’s disease, treatment with VGF significantly ameliorated cognitive performance ^34^. However, the VGF propeptide is proteolytically processed into at least twelve peptides ^65,76,83–86^, and which peptide species underlie VGF bioactivity in the brain and their relevant cellular receptor(s) remain unclear.

**Figure 5.**
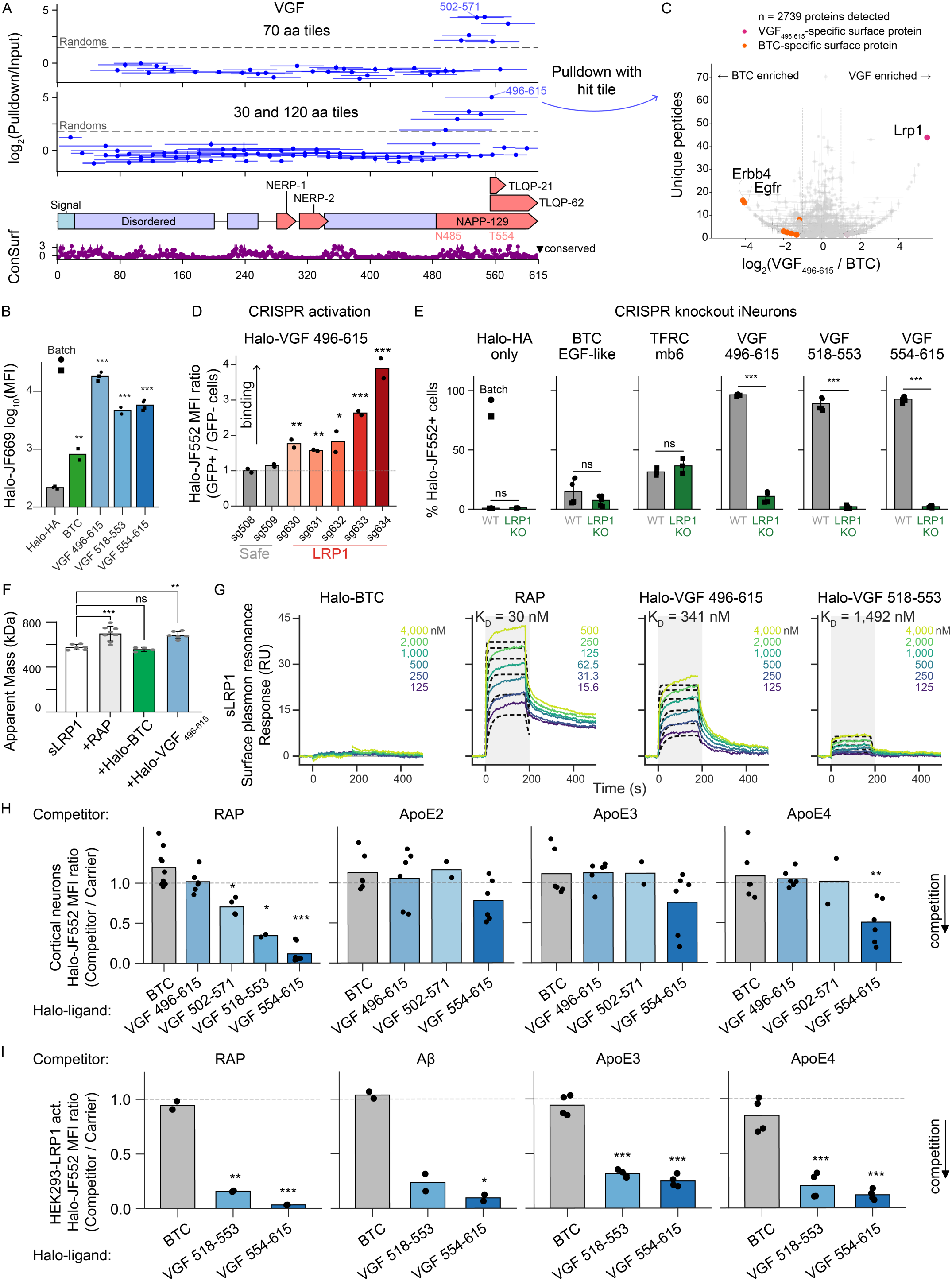
A BLS-identified VGF fragment interacts with low-density lipoprotein receptor-related protein 1 (LRP1). **(A)** BLS tiling of VGF using 70- and 30-/120-aa tiles. Bars indicate tile boundaries and points indicate enrichment; dashed line denotes the hit threshold. Mature VGF peptides are annotated in red. **(B)** HaloTag-JF669 ligand treatment of DIV7-8 cortical cultures with 70 nM ligand at 37°C for 1 h. Bars show mean MFI, points denote replicates, and shapes indicate independent neuron batches (*n*=2–4 replicates per ligand from 1–2 batches). Significance was determined by two-sample Student’s *t*-test on log_10_(MFI) versus Halo-HA (**p<0.01, ***p<0.001). **(C)** Co-immunoprecipitation/mass spectrometry from neuronal lysates using HaloTag-VGF_496–615_ or -BTC control as bait (*n*=2 technical replicates). **(D)** HaloTag-VGF_496–615_ binding to GFP+ K562 CRISPRa cells expressing the indicated sgRNAs, normalized to GFP- parental cells. Cells were treated with 100 nM HaloTag protein conjugated to JF552 dye at 37°C for 1 h. Bars show mean GFP+/GFP- JF552 fluorescence intensity ratios and points denote transduction replicates. Asterisks show Student’s two-sample t-test of each LRP1 sgRNA versus pooled safe-targeting controls (*p<0.05, **p<0.01, ***p<0.001, ns=not significant). **(E)** HaloTag-JF552 ligand binding in LRP1 KO and WT iPSC clonal lines differentiated to neurons and assayed at DIV18. Cells were treated with 40 nM ligand at 37°C for 1 h. Bars show the mean percentage of cells above a JF552-positive threshold, set at the 99th percentile of the batch Halo-HA control cells. Points denote wells and shape denotes the independent batch (*n*=3–6 replicate wells per genotype per ligand). Asterisks show a two-sample Student’s t-test of knockout versus wild type on log10 of the per-well percentage (*p<0.05, **p<0.01, ***p<0.001, ns=not significant). **(F)** Apparent mass from mass photometry for soluble LRP1 (sLRP1) measured alone and after incubation with RAP or Halo-ligands. Bars show the mean fitted mass and dots show individual acquisitions (*n*=6 for sLRP1 alone, 8 for sLRP1 with RAP, 6 for sLRP1 with VGF_496–615_, 4 for sLRP1 with the BTC EGF-like domain). Ordinary one-way ANOVA with Dunnett’s multiple comparisons test versus sLRP1 alone. ns=not significant, **p<0.01, ***p<0.001. **(G)** Surface plasmon resonance of the LRP1 antagonist RAP and recombinant HaloTag ligands binding to soluble LRP1 (sLRP1) amine-coupled to a CM5 sensor chip at low density to minimize ligand rebinding. Colored traces show analyte titration series (125–4,000 nM for the HaloTag fusions and 15.6–500 nM for RAP), and dashed lines show model fit. **(H)** Competition of HaloTag-JF552 ligand binding by RAP and indicated LRP1 ligands in cortical cultures. Cells were pre-treated with 500 nM competitor, then with 80 nM HaloTag-JF552-ligand at 37°C for 1 h. Bars show MFI normalized to the carrier control and points denote biological replicates (*n*=2–9 pooled replicates from 3–4 neuron batches). Asterisks show a one-sample t-test versus 1.0 (*p<0.05, **p<0.01, ***p<0.001). (I) As in (H), for HEK293-6E cells edited to transcriptionally activate endogenous LRP1, treated with 500 nM competitor and 40 nM HaloTag-JF552-ligand (*n*=2–4 pooled biological replicates from 1–2 batches).

Our BLS tiling screen on cortical cultures revealed a prominent cluster of neighboring highly enriched binding tiles at the human VGF C-terminus (**Figure 5A**). The shorter tiling screen revealed two separable fragments sufficient for cell binding, with no binding observed with the intervening tile. The same pattern of VGF binding was observed when the barcoded protein libraries were incubated with human iPSC-derived neurons, and by BLS tiling of mouse VGF (**Supplementary Figure 16A-D**). It was further confirmed by HaloTag validation studies (**Figure 5B**). These assays demonstrated that two adjacent regions within the VGF C-terminus are each sufficient to mediate cell binding: 1) an uncharacterized fragment VGF_518–553_, and 2) the region VGF_554–615_ that corresponds to the processed peptide TLQP-62 (**Figure 5B**). Together, these two fragments are encompassed by a longer processed peptide called NAPP-129 (VGF_485–615_), which has not previously been functionally characterized ^87^. These results demonstrate how unbiased tiling of a long pro-peptide can identify an unannotated binding domain and nominate a candidate peptide for searching for a VGF receptor.

To identify VGF cell-surface receptors, we used a HaloTag fusion protein with the strongest cell-binding VGF tile (HaloTag-VGF_496–615_) to perform co-immunoprecipitation/mass spectrometry (co-IP/MS) from cortical neuron lysates. We reasoned that this VGF peptide would be particularly effective because it encompasses two independent BLS-positive binding regions. The most strongly enriched VGF interactor identified by this experiment was the low-density lipoprotein receptor-related protein 1 (LRP1) (**Figure 5C and Supplementary Figure 17A**). A parallel control pulldown with HaloTag-BTC identified the known BTC receptors EGFR and ErbB4. LRP1 is a large multifunctional receptor that is broadly expressed throughout the brain in both neurons and glia ^88,89^ (**Supplementary Figure 17B**,**C**). LRP1 is also expressed in NIH/3T3 fibroblasts that bind VGF by BLS, and by co-IP/MS analysis, we found that VGF also pulls down LRP1 from 3T3 cell extracts (**Supplementary Figure 17D**,**E**). By contrast, HEK293T cells express low levels of LRP1, and we found VGF binds them at correspondingly low levels (**Supplementary Figure 18A-C**). Together, these experiments identified LRP1 as a candidate receptor for VGF.

Modulation of LRP1 expression levels across multiple cellular contexts supports its role as a VGF receptor. Cells engineered to overexpress LRP1 exhibit increased VGF binding (**Figure 5D and Supplementary Figure 19A-I**). Conversely, LRP1 knockout in iPSC-derived neurons or Lrp1 knockdown in cortical cultures and 3T3 cells significantly reduces VGF binding (**Figure 5E and Supplementary Figure 20A-J**). Across all analyses, the two independent VGF cell-binding regions both bind cells in an LRP1-dependent manner. These findings identify VGF as a multivalent LRP1 ligand containing two separable receptor-binding modules: VGF_518–553_ and VGF_554–615_.

Finally, we tested the interaction of VGF with LRP1 using mass photometry and surface plasmon resonance. These *in vitro* experiments confirmed that HaloTag-VGF forms a complex with soluble LRP1 (**Figure 5F,G and Supplementary Figure 21A**). Together, these studies establish LRP1 as a receptor for VGF.

### VGF converges with neurodegeneration-associated ligands on surface LRP1

LRP1 has also been identified as a receptor for several proteins implicated in neurodegenerative disease, including amyloid-β (Aβ), apolipoprotein E (ApoE), tau, and α-synuclein ^39–47^. Specifically, LRP1 mediates Aβ clearance in the brain ^39–42,90^, acts as an ApoE receptor whose deletion from neurons reverses the increased amyloid deposition caused by the ApoE4 allele ^43^, and facilitates the uptake and propagation of tau and α-synuclein aggregates ^44–46^. Neuronal LRP1 is also required for synaptic integrity, as its deletion in forebrain neurons causes progressive spine and synapse loss with accompanying memory impairment ^91^. This convergent disease association raises the possibility that the reported neuroprotective effects of VGF may arise, at least in part, through competition for LRP1.

To test this idea, we first used the lipoprotein receptor associated protein (RAP), a chaperone protein that binds LDL receptor family members with high affinity and serves as the standard antagonist for testing whether an interaction is mediated by this lipoprotein receptor family ^89,92–94^. RAP treatment significantly reduced fluorescence signal in the HaloTag flow cytometry assay using the two minimal LRP1-binding VGF fragments in both cortical cultures and HEK293 cells engineered to overexpress LRP1 (**Figure 5H,I and Supplementary Figure 21B**,**C**). ApoE3, ApoE4, and Aβ also competed with the minimal VGF peptides (**Figure 5I**). Moreover, ApoE4, the Alzheimer’s disease risk allele, competed more strongly than ApoE3, matching their reported LRP1 affinities ^95^. We note, however, that competition in this context need not reflect direct occlusion of a shared LRP1 binding site insofar as LRP1 ligands are known to be internalized ^89,92^, leading to LRP1 loss from the cell surface which could secondarily lead to decreased VGF binding. Regardless, these results link VGF, a secreted, cognitive-resilience-associated factor, to a receptor implicated in neurodegeneration.

### Deep mutational scanning reveals VGF binds LRP1 through a distinct binding mode

The VGF C-terminal region lacks the lysine-rich motifs that are characteristic of canonical LRP1 ligands ^96^ and shows no detectable binding by biolayer interferometry to the recombinant LRP1 complement-type repeat cluster IV that binds other LRP1 ligands including RAP and Tau (**Supplementary Figure 21D**). This suggests that VGF engages LRP1 through a distinct mode of interaction. Having shown that pooled BLS-based mutational scanning can identify the amino acids that mediate the interaction of ligands with their receptors (**Figure 2A-D, Supplementary Figures 6A-C, 7A**,**B, and 8A**,**B**), we used BLS-based mutational scanning to identify the VGF residues that mediate binding to LRP1.

We assayed 1,534 single amino acid variants and 157 truncation and internal deletion variants of VGF for their binding to cortical neurons (**Figure 6A,B and Supplementary Figure 22A-D**). The results suggest that VGF employs a distinct mode of binding to LRP1 that differs from that of known LRP1 ligands. Specifically, the mutation scanning revealed that three N-x-[I/V] motifs within VGF each significantly contribute to cell binding (**Figure 6A,B and Supplementary Figure 23A**). In line with N-x-[I/V] being the exact motif, our deep mutational scan showed that only valine can substitute for I607 without loss of binding (**Figure 6B**). This motif was noteworthy because it is found in the ligands of other LDL-receptor-family members that contact Shutter Binding NxI (SBiN) recognition motifs within β-propeller domains of their receptors ^97^. We therefore suspected that VGF binds the SBiN motifs in LRP1. Notably, these N-x-[I/V] motifs in VGF and the putative cognate SBiN recognition motifs in LRP1 are highly evolutionarily conserved compared to other regions of these proteins (**Supplementary Figure 23B**,**C**). AlphaMissense predicts that variation at these sites is more pathogenic compared to surrounding sequences (**Supplementary Figure 23D**). In human populations, the SBiN motif-containing propeller 3 (P3) is the only LRP1 domain that is significantly depleted of missense variation (o/e=0.41, p=1.6e-9, relative to whole-gene background; **Supplementary Figure 23E**). Together, these three lines of evidence converge on the same motifs in VGF and LRP1 as being functionally important.

**Figure 6.**
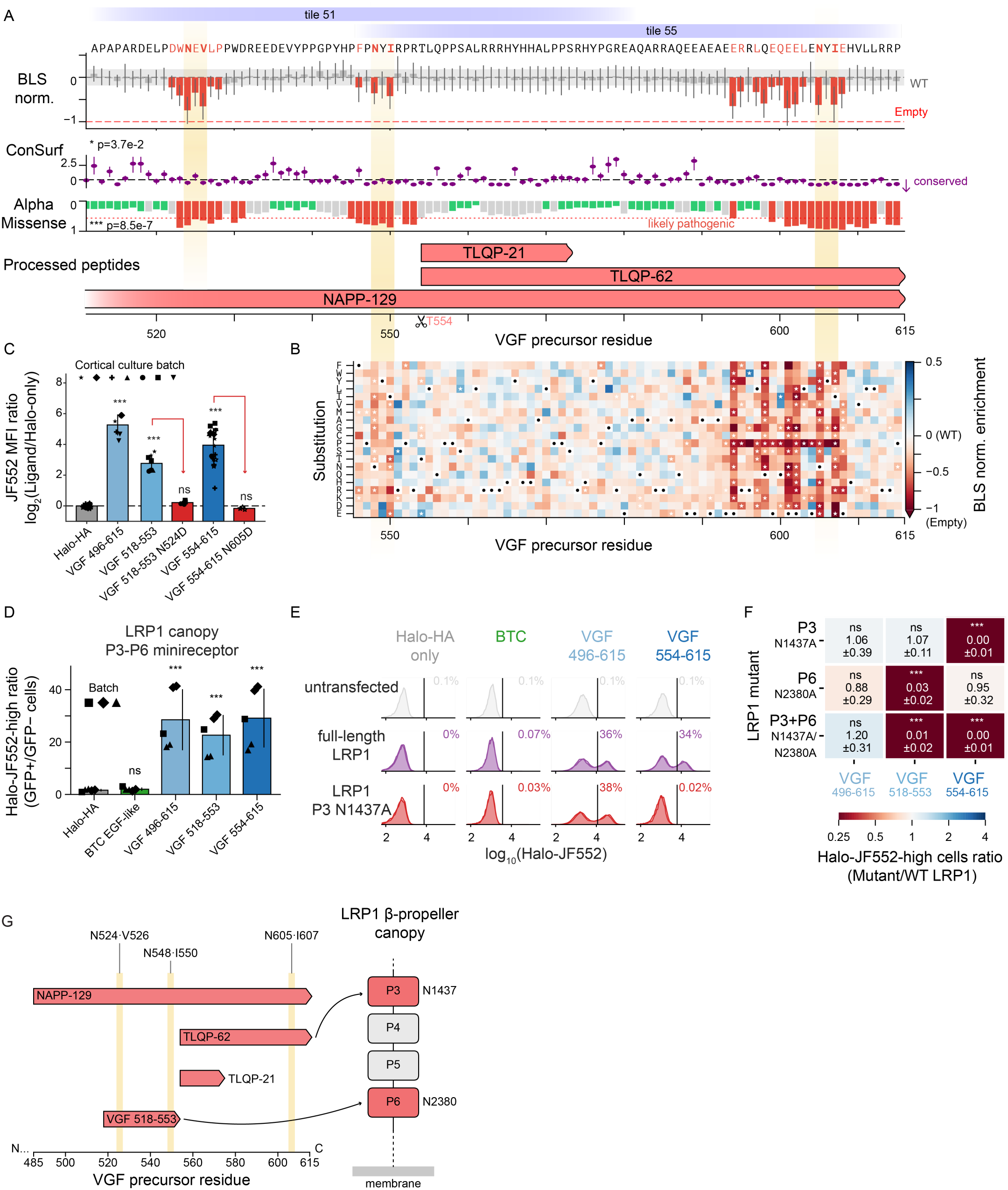
VGF N-x-[I/V] motifs pair with specific LRP1 β-propellers. **(A)** BLS mutational scan across VGF_512–615_. Bars show mean substitution effects ± SD; residues with pooled substitutions significantly below WT are indicated in red (two-sided Welch’s *t*-test, p<0.01, with effects outside the WT ±1 SD interval; *n*=1–10 barcodes/variant, 17–18 WT barcodes/tile, 2–3 biological replicates). VGF sequence, three N-x-[I/V] β-propeller–binding motifs, processed peptides, ConSurf conservation, and AlphaMissense scores are shown. Two-sided Mann–Whitney U tests compare ConSurf and AlphaMissense scores at BLS-critical positions against all other positions. **(B)** Deep mutational scan of VGF_546–615_. Cells show mean normalized BLS enrichment for each substitution; black dots mark WT residues and stars indicate substitutions differing from WT (p<0.01 and outside WT ±1 SD; median 4 barcodes/substitution, 18 WT barcodes). **(C)** HaloTag-JF552 uptake of VGF variants in cortical cultures (80 nM, 1 h, 37°C). Bars show the mean log2 ratio of JF552 MFI over the Halo-only wells from the same batch, error bars show the SD across wells, dots show individual wells, shape shows the neuron batch. Asterisks show Student’s two-sample t-test on log10(MFI) versus the Halo-only wells of the same batches (***p<0.001, ns=not significant; *n*=3–20 wells across 1–7 independent cortical cultures per ligand). **(D)** Ligand binding of HEK293T cells stably expressing an LRP1 minireceptor that displays the P3-P6 β-propellers and co-expressing GFP. Bars show the mean ratio of the fraction of JF552-high cells among GFP+ cells to that among the parental GFP- cells of the same well, where JF552-high is above the 99th percentile of the internal GFP- control cells. Points denote replicates and marker shape denotes the lentiviral batch. Asterisks show Student’s two-sample t-test on log10 of the per-well ratio versus the Halo-HA wells of the same construct (**p<0.01, ***p<0.001, ns=not significant; *n*=5 replicates per ligand across three batches from two independent lentiviral transductions). **(E)** Flow-cytometric ligand binding of HEK293T cells that were transfected with plasmids encoding full-length LRP1 or the P3 β-propeller mutant, then treated with 80 nM HaloTag-JF552-ligands at 37°C for 1 h. Curves show individual wells and percentages show the fraction of cells above the JF552-high gate (vertical line), set per ligand at the 99.9th percentile of that ligand’s untransfected cells (*n*=2 wells per ligand for each LRP1 construct and *n*=1 for untransfected). Bimodal signal is expected because transient transfection delivers LRP1 to only a fraction of cells. **(F)** Heatmap shows the mean ratio of the fraction of JF552-high cells in the mutant over the wild-type LRP1-transfected wells, treated as in (E). Text shows the mean and standard deviation across wells (*n*=6–10 wells from 3–5 transfections per condition). Asterisks show a one-sample t-test of the per-well ratio against 1 (***p<0.001, ns=not significant). **(G)** Schematic of the VGF C-terminal region and the LRP1 β-propeller canopy consisting of P3 through P6. Yellow bands mark the three N-x-[I/V] motifs. Arrows show the pairing of each fragment with an LRP1 β-propeller. The SBiN motif asparagine of each propeller is labeled.

Imaging and flow cytometry analyses confirmed that a single N-to-D mutation in an N-x-[I/V] motif in either minimal VGF fragment effectively abolishes cell binding (**Figure 6C and Supplementary Figure 24A-I**). Reciprocally, an LRP1 β-propeller minireceptor spanning P3 to P6 expressed on the cell surface binds to VGF, but not BTC (**Figure 6D**). In cells expressing either this minireceptor or full-length LRP1, we found mutation of a single asparagine in the SBiN motif of the P3 propeller abolishes binding of VGF_554–615_ but not of VGF_518–553_ (**Figure 6E,F and Supplementary Figure 25A-D**). Mutating the equivalent asparagine in LRP1 P6 instead leaves VGF_554–615_ binding intact while abolishing binding of VGF_518–553_. In contrast, the longer VGF_496–615_ peptide (harboring three N-x-[I/V] motifs) is largely unaffected by mutation of P3, P6, or both, consistent with a multivalent binding mode including additional interactions. These results show the LRP1 β-propellers are sufficient for binding VGF and that the N-x-[I/V] and SBiN motifs are required for the interaction. Together, these results define VGF as a ligand of the LRP1 β-propellers, which sets VGF apart from all previously known LRP1 ligands (**Figure 6G**). More generally, they demonstrate a scalable process for dissecting uncharacterized secreted peptides and their targets with increasing molecular resolution from cell type to receptor to interface.

## Discussion

The systematic characterization of protein-cell interactions remains a longstanding challenge. Traditional biochemical approaches are labor-intensive and limited in throughput, while previous protein barcoding strategies suffer from barcode degradation or restricted protein length. Previous extracellular-interaction screens either tested individual proteins against purified receptors ^98–100^ or used phage display ^101,102^. To our knowledge, none screened a pooled library of monomeric soluble ligands for binding live cells – a context where receptor clustering, coreceptors, and membrane microdomains influence binding outcomes ^103–105^. Here, we addressed these limitations by introducing BLS as a versatile method for interrogating protein-cell interactions.

BLS complements methods such as virus-, yeast- and mammalian-display in uniquely permitting soluble ligand screens directly on primary cells. Using cells confers advantages for high-throughput characterization of both synthetic minibinders and secreted proteins. For minibinders, BLS simultaneously measures on-target efficiency and off-target specificity. Using cells opens possibilities for targeting receptors that resist purification, including those that are large, multi-pass and difficult to solubilize, heavily post-translationally modified, or dependent on co-receptors ^106–108^. In the case of secreted proteins, BLS maps the binding domains within long pro-peptides to their target cell-types, which facilitates discovery of their target cell surface receptor. After receptor nomination, BLS can define the ligand-receptor interface by mutation scanning.

We used this approach to discover that VGF-derived peptides, including TLQP-62 and NAPP-129, engage LRP1 β-propellers. This finding represents, to our knowledge, both the first human receptor for VGF and the first ligand for the LRP1 β-propellers ^92^. (While prior work identified the complement receptor C3aR1 as a receptor for the shorter VGF-derived peptide TLQP-21, this activity appears to be rodent-specific ^109–113^). The LRP1 β-propellers were historically considered to be spacer sequences, and they remain understudied relative to the other LRP1 domains. However, some evidence for the plausibility of our discovery of a propeller-binding ligand was found by cryo-EM of the paralog giant lipoprotein receptor LRP2; this data showed the presence of endogenous ligand densities at the centers of some β-propellers, albeit without the resolution to identify the ligand(s) that bind ^114,115^. The other precedent for ligand binding to β-propeller domains was established in studies of Wnt signaling. In this case, the Dickkopf ligands and sclerostin bind LRP5/6 β-propellers via N-x-[I/V] and SBiN motifs leading to an inhibition of the Wnt pathway ^97,116–119^. VGF may likewise activate or inhibit LRP1 signaling and/or trafficking by binding the β-propellers. These specific β-propellers (P3 and P6), when free of ligand, abut face to face across LRP1 monomers at the apex of the proposed receptor dimer, forming its principal homodimer interface at the cell surface ^120,121^. When LRP1 is internalized, this interface is thought to dissolve, with the propellers moving apart, freeing them to form intramolecular bonds that displace LRP1 cargoes, which could promote endosomal release of disease-associated proteins such as tau ^120,121^. An interesting possibility is that when VGF is present, this process is inhibited. One possible model then is that when VGF is expressed at normal levels it functions, in an activity-dependent manner, to promote synaptic plasticity and cognitive function ^65,122^, in line with the role of LRP1 in maintaining synapses and memory ^91,123,124^. When VGF levels drop in Alzheimer’s disease, neuronal LRP1 could instead increasingly interact with amyloid and tau, promoting neurodegeneration. VGF mimetics may therefore be useful in diverting LRP1 towards an endogenous cognitive resilience pathway that would complement existing aggregate-directed therapies.

In sum, BLS enables high-throughput discovery of cell-binding proteins and systematic structure-function analysis of their ligand-receptor interfaces. For biological discovery, its compatibility with existing CRISPR sgRNA capture methods opens the door to multi-modal measurements of cell surface interactions linked to transcriptional and chromatin cell states. For therapeutic applications, its ability to identify modular binding domains with cell-type-specificity offers direct opportunities for ligand engineering ^8,125–128^. For example, TFRC- and LRP1-binding peptides are being pursued therapeutically as blood–brain barrier shuttles ^129–131^, suggesting that the binders identified here, or engineered variants thereof, could serve as targeted-delivery modules. Altogether, ligand barcoding promises to advance our understanding of the secretome and cell surface in health and disease.

### Limitations of the study

We recognize that the current version of BLS suffers from limitations and will not recover all classes of ligand-cell interactions. First, hits in the initial screens were rare due to a hit rate that depends on several aspects of library design, RNP production, cell pulldown, and analysis. Domains function as binders depending on exactly how they are encoded in the BLS library (e.g. a 70 aa domain centered on the BTC EGF-like domain was a hit, but not a 45 or 120 aa domain), while other secreted peptides will require a free N- or C-terminus to bind their receptor ^132,133^. The bacterial expression systems we used lack the capacity for many post-translational modifications associated with secreted factors ^134^, such that some natively folded binders may be missed in the current libraries. This constraint could be addressed in the future using engineered strains ^135^ or eukaryotic expression systems. Our pulldown and analysis pipeline was optimized for high-affinity interactions under stringent washing and a conservative random control hit threshold, but modified protocols may reveal additional classes of interaction. While such modifications could further increase sensitivity, BLS already detects high-affinity interactions. The median previously measured secreted protein-receptor interaction K_D_ is approximately 1 nM ^99,136^, which is within the affinity range that BLS recovered, as benchmarked against radiolabeled-ligand affinities for the EGF-like family. Second, BLS screens can have false positives, although the analysis here focused on high-confidence binders. The assay could report non-specific interactions driven by charge or hydrophobicity. One approach we used to distinguish these interactions from more relevant hits is to compare binding across cell types to resolve specific interactions.

## Methods

### Cell lines and cell culture

Experiments presented here were carried out in K562 cells (ATCC CCL-243), HEK293T (ATCC CRL-3216), NIH/3T3 fibroblasts (ATCC CRL-1658), human iPSC-derived neurons, and primary mouse cortical cultures. Cells were cultured in a controlled humidified incubator at 37°C and 5% CO_2_. K562 cells were grown in RPMI 1640 (Gibco) with 10% HI-FBS (Hyclone) and L-glutamine (2 mM), and HEK293T in DMEM (Gibco) with 10% Cosmic Calf Serum (Cytiva, SH3008704), both supplemented with penicillin (100 I.U./mL) and streptomycin (100 µg/mL). Stable LRP1-overexpressing HEK293-6E cell lines were previously generated ^144^.

Cryopreserved human peripheral blood mononuclear cells (PBMCs, StemCellTech 70025.1) were purchased as commercially sourced, deidentified material. Vials of up to 1.5e7 cells were thawed into RPMI-1640 (ATCC modification; Thermo Fisher Scientific, A1049101) with 10% (v/v) FBS and spin-washed twice with 20 mL warm media before experiments.

Primary mouse cortical cultures were grown as previously reported ^59^. Briefly, embryonic cortices from C57BL/6 mice (Jackson Laboratory, 000664) were dissected at ages E16.5-E17 and then dissociated with papain (Sigma Aldrich; 10108014001). Cultures were generated by combining multiple embryos (~7–30) of both males and females (mixed sex cultures). Papain digestion was terminated with the addition of ovomucoid (trypsin inhibitor; Worthington). Cells were gently triturated through a P1000 pipette and passed through a 40-µm filter. Neurons were plated onto cell culture dishes pre-coated for 2 h to overnight with poly-D-lysine (20 µg/mL) and laminin (4 µg/mL). Cells were grown in Neurobasal medium (Gibco) containing B27 supplement (2%), penicillin-streptomycin (50 U/mL penicillin and 50 U/mL streptomycin) and GlutaMAX (1 mM). Cells were harvested in all experiments at DIV7, and half the media was replaced with fresh media at DIV3-4, unless otherwise indicated. Batch replicates were generated by preparing primary cultures from pools of embryos dissected on different days and maintained in culture for DIV7. To prevent spurious activity in stimulation experiments, DIV7 neurons were silenced at DIV6 overnight by the addition of 1 µM TTX (Abcam ab120055) and 100 µM AP5 (Thermo Fisher 01-061-0). Mice were housed in ventilated micro-isolator cages in a temperature- and humidity-controlled environment under a standard 12-h light/dark cycle, with food and water provided ad libitum. All mouse procedures were approved and overseen by the Harvard University Institutional Animal Care and Use Committee and the Harvard Center for Comparative Medicine and carried out in accordance with the NIH Guide for the Care and Use of Laboratory Animals.

Human iPSC-derived neurons were cultured as follows. Induced pluripotent stem cell lines were obtained from the Boston Children’s Hospital Human Neuron Core with all appropriate permissions for use, and induced neurons were generated from the GON0515-03 line following established protocols ^145^. Briefly, iPSCs were plated at 95,000 cells per cm^2^ on Geltrex in mTeSR1 medium (StemCell Technologies 85850) and transduced with lentiviral FUdeltaGW-rtTA (Addgene #19780), pTet-O-Ngn2-puro (Addgene #52047) and Tet-O-FUW-eGFP (Addgene #30130) (Alstem, ~1×10^9^ TU/mL, 0.13 µL per 50,000 cells each), then replated at 200,000 cells per cm^2^ with 10 µM ROCK inhibitor (day 0). Doxycycline (2 µg/mL) was added on day 1 and maintained throughout, alongside BDNF (10 ng/mL), NT3 (10 ng/mL) and laminin (0.2 µg/mL) in N2 medium and then, from day 2, N2B medium with 2 µM Ara-C and puromycin (1 µg/mL, raised to 5 µg/mL with 1× B27 from day 3), with half-media changes every other day. Around day 6, puromycin was withdrawn and the neurons were dissociated (Papain Dissociation System, Worthington LK003150) and replated on poly-D-lysine- and laminin-coated 6-well plates with iPSC-derived human astrocytes (Ncardia M0605) spiked in at approximately 10% of the total neuron density. Neurons were used for BLS at DIV18.

LRP1 knockout and wild-type control human iPSC-derived neurons were generated in the BR24 iPSC line, which derives from a non-cognitively-impaired female participant in the Religious Orders Study and Rush Memory and Aging Project ^146^, by CRISPR-Cas9 editing as previously described ^147^. The isogenic wild-type control is the unedited clone from an editing experiment in the same line. Knockout and control neurons were thawed from banked day-4 induced-neuron stocks of each line, plated at 100,000 cells per well in 0.5 mL on poly-ornithine- and laminin-coated 24-well plates, and matured to DIV18 in neurobasal medium with B27, doxycycline, BDNF, GDNF, CNTF and puromycin, with cytosine arabinoside added at day 8 and without astrocyte co-culture. For ligand binding assays, neurons were treated with HaloTag-JF552-conjugated ligands at 40 nM at 37°C for 1 h, washed once in PBS with 1% BSA, dissociated with TrypLE, and analyzed by flow cytometry on a Cytek Aurora with DAPI as a viability stain.

### Cloning individual dCas9-fusion-sgRNA expression plasmids

The individual plasmids that co-express a dCas9-fusion and sgRNA were cloned with three strategies as follows: (v2 plasmids pJT416-418 and pJT425-430, v4 plasmids pJT434, pJT436, and pJT438, and v5 plasmids pJT467-478, pJT502-504, and pJT581-584). The first two strategies use two rounds of cloning, whereas v5 uses a single Golden Gate reaction.

For v2 plasmids, we used two rounds of cloning. In the first round, a synthesized insert encoding the protein domain, internal SalI and SpeI sites, and the sgRNA spacer barcode, flanked by homology arms, was assembled by NEBuilder HiFi DNA Assembly (New England Biolabs) into a dCas9 scaffold backbone (Addgene #171798) that had been digested to remove an mRFP1 stuffer, then carbenicillin-selected to yield the precursor plasmids (pJT419-424). In the second round, a cassette encoding the guide-RNA promoter, transcriptional terminators, and a chloramphenicol-resistance gene was excised (Addgene #171799) by SalI and SpeI digestion, ligated into the SalI/SpeI-digested precursor with T4 DNA ligase, and selected on carbenicillin and chloramphenicol to yield the completed RNP-expression plasmids (pJT425-430).

Subsequently, for v4, we modified the dCas9-fusion plasmids to have TypeIIS restriction sites for GoldenGate cloning, a longer serine-glycine linker between dCas9 and the protein domain, a longer XTEN linker between the domain and the HA-tag, flanking sequences around the T7 promoter that were optimized for high expression ^148^, and a 5′ extension on the sgRNA for PCR, resulting in the dCas9 backbone plasmid pJT431, and a second plasmid pJT432 that contains the sequences which are inserted between each element’s domain and sgRNA in the second round of cloning to generate the complete RNP expression plasmid. GoldenGate overhangs were checked with the NEBridge Ligase Fidelity software tool to have >95% predicted ligation fidelity.

Lastly, v5 expression plasmids were cloned into the pJT431 backbone with a single-round Golden Gate protocol using a longer insert gene block (~700 bp) containing all sequences from the domain through the sgRNA, where the plasmid does not have chloramphenicol resistance.

This dCas9 construct lacks a nuclear localization signal, which has been reported to potentially contribute to non-specific cell surface accumulation ^149^. The Cas9-sgRNA RNP is also highly anionic ^150^, which reduces non-specific electrostatic interactions with the cell-surface glycocalyx.

### Purifying individual dCas9-fusion RNPs

Individual dCas9-fusion RNPs (**Supplementary Table 1**) were expressed in T7 Express lysY/Iq Competent cells (NEB), grown in 2xYT with carbenicillin to OD600 0.5–1.0, induced with 100 ng/mL anhydrotetracycline and 0.1 mM IPTG, and expressed at 16°C for 18–22 h with shaking at 225 rpm. Cells were lysed in 50 mM Tris pH 7.5, 500 mM NaCl, 10% glycerol, 100 µM DTT, 1x BugBuster (Millipore Sigma, 70921-4), rLysozyme (Millipore Sigma, 71110-4), a nuclease (see below) and 1x cOmplete EDTA-free protease inhibitor cocktail (Millipore Sigma, 5892953001) at 25°C for 20 min with end-over-end mixing. Lysates were clarified at 5,000 × g for 20 min and the supernatant was bound to 500 µL bed volume of equilibrated Ni-NTA agarose (Qiagen, 30210) at 25°C for 20 min. The resin was washed twice with 10 mL wash buffer (50 mM Tris pH 7.4, 500 mM NaCl, 10% glycerol, 100 µM DTT, 20 mM imidazole), and protein was eluted in two 500 µL volumes of elution buffer (wash buffer with 500 mM imidazole). The eluate was buffer-exchanged three times into 4 mL storage buffer on an Amicon Ultra centrifugal filter and concentrated to a final volume of 50–100 µL.

Preparations differed in the nuclease and storage buffer used. The first batch (pJT416-418) used Benzonase (Millipore Sigma, 70746-3), an Amicon Ultra-4 30-kDa molecular weight cutoff filter (Millipore Sigma, UFC803024), and storage in 25 mM HEPES pH 7.5, 200 mM NaCl and 1 mM DTT. Subsequent batches (pJT418, pJT425-430, and the v5 lots) replaced Benzonase with DNase I, to avoid cleaving the sgRNA at its exposed loop and 5′ extension, used additional Ni-NTA resin to reduce loss in the flow-through, and raised the storage buffer to 300 mM NaCl with 0.1 mM EDTA and 25–50% glycerol to improve solubility and stability. The individual minibinder validations on PBMC (pJT581-584) used v5 plasmids. These were prepared at larger scale with Turbo DNase I and 2 mM MgCl2, overnight Ni-NTA binding at 4°C, and a 100-kDa molecular weight cutoff filter.

### BLS library design

The secreted domain (SD) library combines annotated and extended protein domains, full-length tiles of curated secreted proteins, and previously published peptides. The Human Protein Atlas (HPA) secretome defines secreted proteins according to the HPA classification ^151^ as those proteins that have a signal peptide but lack a transmembrane region. We used the HPA secretome but note that 69% of the unique domains derived from the HPA secretome are also present in the Human Plasma Peptide Atlas ^3^, which is defined by mass-spectrometry detection of peptides in plasma. Within these proteins, we included all the domains annotated by Pfam and ≤70 amino acids long in the library. For each, we also included extended domain elements that encode a region centered on the annotated domain together with flanking sequence on both sides, which we reasoned could retain function in cases where the annotation is too short ^152^. We also curated a list of 159 secreted proteins that were tiled across their full length to capture functional regions not represented by annotated domains. This set comprised the 65 secreted human proteins annotated as neuropeptides in UniProt (reviewed entries matching a “neuropeptide” text search with subcellular location SL-0243, retrieved April 2023), together with peptide hormones, granins, ephrins, neurotrophins, bone morphogenetic and fibroblast growth factors, cytokines, and chemokines, proprotein convertases, shed receptor ectodomains, and secreted proteins implicated in neurodegenerative disease. Consecutive tiles were offset by a 10 aa tiling step, with the final tile of each protein positioned flush to its C-terminus. We also included 541 random controls and 2,082 peptide sequences from previous studies. These spanned peptides selected for tissue or vascular tropism by phage-display ^153–155^, AAV capsid-display peptides selected in vivo ^156,157^, therapeutic peptides catalogued in ThpDB ^158^, HLA-presented peptides ^159^, and minibinders ^7^. We then selected a unique sgRNA barcode for each protein sequence, except the category of Pfam domains for which we paired each protein with four unique barcodes. Note the library contained many EGF-like domains, but the EGF protein itself is annotated as a membrane protein and thus was absent from this initial library. In sum, SD contains 24,000 oligos, each encoding one library element.

The long secreted domain (LSD) library included all ≤120 aa Pfam-annotated domains from Human Protein Atlas annotated secreted proteins with 5 barcodes each, 30 and 120 aa tiles across 185 curated secreted proteins with 1 barcode each, 700 random controls with 1 barcode, 1,104 empty controls, and 1,882 control binding peptide oligos. These encoded the same 532 control peptides as the SD library, including its 64 synthetic minibinders, re-tiled or concatenated to fit within 120 aa, plus 22 single-domain antibodies from the sdAb-DB database ^160^ against six cell-surface receptors (TNFR1, EGFR, HER2, VEGFR2, G-CSF receptor, and adenosine A2A receptor), which at 114–175 aa could not be encoded within the SD library’s 70 aa limit. Serglycin (SRGN) included two C-terminal domains (called Disordered and a Ser/Phe-Gly tandem-repeat region) that were both extended by this pipeline, resulting in the same C-terminal 120 aa sequence, so the library includes 10 barcodes for that protein sequence. The ≤70 aa and ≤120 aa domain length limits for the SD and LSD libraries were set by the synthesis limits of the DNA oligonucleotide pools encoding each domain and its paired barcode, which were 300 and 450 nucleotides long, respectively. In sum, LSD contains 35,995 oligos.

We designed two BLS libraries to identify minibinders and secreted proteins that bind immune system-related cells. The ImmuneMinibinder-1 (IM1) library was designed to include better coverage of immune-related secreted proteins and publicly available minibinders. A curated set of 136 immunity-associated extracellular proteins (including cytokines and chemokines) was derived from literature ^2^ and tiled with 70 aa tiles with a 15 aa tiling step, each with 3 barcodes. Minibinder sequences were retrieved from published de novo binder design studies ^7,8,161,162^. 146 of these minibinders were ≤70 aa and included in the library with 8 barcodes each. The ImmuneMinibinder-2 (IM2) library added a de novo minibinder panel to the immune-focused design. It included 776 de novo minibinders designed against 19 PBMC-expressed immune receptors and the transferrin receptor (TFRC), each paired with four barcodes (Methods). The library also included cytokine tiles and 100 empty and 80 random controls (**Supplementary Table 2**). Altogether, the IM1 library includes 6,143 elements and the IM2 library includes 8,343 elements.

We designed three BLS libraries to further dissect the cortical binders. First, the cortical batch retest library (Cort1) includes an asparagine scan of the BTC EGF-like domain to map its receptor-binding interface, a deeper survey of the EGF-like domains across human and mouse, tiling SRGN, and a batch retest of previous hits with more barcodes per element for improved statistical power, totaling 5,411 elements. Specifically, an expanded set of 44 human EGF-like extended domains (including EGF itself, which was absent from the SD library), and 31 mouse EGF-like extended domains was included with 10 barcodes each. We included an asparagine mutational scan ^163^ of the 70 aa hit BTC EGF-like domain with 5 barcodes per variant. The library also includes 381 microproteins that were previously identified to be translated in human brain ^164^ and that have a signal peptide predicted by SignalP-6.0 ^165^. Microproteins >70 aa were divided into overlapping 70 aa tiles, and each microprotein element had 4 barcodes. We also tiled SRGN and VGF with 70 aa tiles with a 10 aa tiling step, with 10 barcodes each. The library included synthetic minibinders and random controls with 10 barcodes each, and 500 empty controls.

Second, the cortical mutation scanning library (Cort2) systematically substituted individual residues to map binding determinants, totaling 6,000 elements. For the SRGN and VGF peak tiles, the FGFR2 minibinder, and three brain microproteins, we substituted each position to asparagine and, separately, to aspartate (the N-scan and D-scan), with 10 barcodes per variant and 18 barcodes per wild-type tile. We chose these substitutions because they are broadly disruptive at ligand-binding interfaces ^163^. The library also included 32 human and mouse betacellulin (BTC) point variants with 8 barcodes each, along with wild-type, empty, and random controls.

The third cortical follow-up library (Cort3) dissected the VGF–LRP1 interaction and related neurodegeneration ligands, totaling 9,655 elements. It included a complete deep mutational scan of the VGF peak tile (all 19 substitutions at each of its 70 positions, with four barcodes per variant), sliding 5-amino-acid deletion scans of the VGF and SRGN peak tiles, and charge-reversal mutants of the VGF TLQP peptides.

The Empties library comprised 446 elements that each carry a unique sgRNA barcode but no displayed protein domain. This set was purified separately and spiked into the other plasmid or RNP pools as an internal negative-control distribution against which element enrichment was measured.

The sgRNA barcodes were selected from a previously sequenced Cas9-display guide library ^29^, keeping spacers that were well-represented in the input pool. We then removed spacers containing poly-thymine terminator tracts, spacers already used in other libraries, and spacers predicted to introduce restriction sites in the cloning context. Insert DNA sequences were codon-optimized and constrained to avoid internal restriction sites using DNA Chisel ^166^.

### Automated large-scale minibinder design

#### Target Selection and Structure Preparation

Twenty-one cell-surface receptors were selected for minibinder design based on expression in peripheral blood mononuclear cells (PBMCs), availability of structural data for the extracellular domain (ECD), and therapeutic or biological relevance. The panel comprised 19 immune-cell receptors, plus EGFR and TFRC as non-PBMC targets. For each target, experimental crystal or cryo-EM structures were obtained from the Protein Data Bank: CD14 (4GLP, 4.0 Å), CD19 (6AL5), CD25/IL2RA (1Z92, 2.80 Å), CD27 (7KX0, 2.69 Å), CD28 (1YJD, 2.70 Å), CD3E (1XIW, 1.90 Å), CD40 (7P3I, 2.29 Å), CD79A (7XQ8, 3.3 Å), CD93 (8A59, 1.92 Å), EGFR Domain III (1MOX, 2.5 Å), FCGR2A (3RY6, 3.8 Å), gp130 D2-D3 (1BQU, 2.0 Å), IL-7Rα (3DI2, 2.70 Å), NKG2D (1HYR, 2.7 Å), NKP30 (3PV6, 2.30 Å), NKP46 (1OLL, 1.93 Å), BTLA (2AW2, 2.80 Å), TFRC (3KAS, 2.4 Å), TIGIT (3Q0H, 1.70 Å), TIM-3 (6DHB, 1.70 Å), and VISTA (6OIL, 1.85 Å). Target chains were trimmed to the relevant ECD or functional subdomain (ranging from 84 to 257 residues). For difficult targets (CD19, CD40, CD79A, CD93), structures were further trimmed to expose binding-competent surfaces. For each target, surface-accessible hotspot residues were defined based on published co-crystal structures, mutagenesis data, and antibody epitope mapping, prioritizing residues at known ligand-binding interfaces with experimentally validated functional roles.

#### Binder Design with BindCraft

De novo minibinders were designed using BindCraft ^8^, which employs AlphaFold2-based hallucination ^167^ to simultaneously generate backbone conformations and design sequences for binder proteins against a fixed target structure, followed by sequence optimization with ProteinMPNN ^168^. Most binders were designed to be 60–70 aa in length (and a smaller number of shorter binders were 50–65 aa) and were generated with the BindCraft default four-stage settings. Default quality filters required interface predicted template modeling score (ipTM) ≥ 0.5, predicted local distance difference test (pLDDT) ≥ 0.80, shape complementarity >0.60, RMSD <3.5 Å, and at least 3 interface hydrogen bonds.

Campaigns were run on the Harvard Medical School O2 cluster using NVIDIA L40S, A6000, and A100 GPUs, each submitted as 4–16 parallel SLURM jobs of 6–25 independent design trajectories. 67 productive campaigns yielded 3,745 designs from 2,221 unique backbones across 21 targets that were accepted after filtering. All accepted designs had zero cysteines and 97.5% carried no homopolymeric aggregation-prone motif.

#### Design Ranking

Accepted designs were ranked using the BindCraft internal AlphaFold2 metrics and PDB-derived structural features and the highest-ranked design from each of the top 50 backbones per target was selected for inclusion in the IM2 library, giving 776 designs across 20 targets; the 50 EGFR designs were instead included in the Cort3 library (**Supplementary Table 3**).

The de novo backbone generation and sequence design were performed by the dedicated deep-learning models described above (BindCraft/AlphaFold2 and ProteinMPNN). The surrounding computational pipeline (target structure preparation, hotspot validation, parallel campaign submission and monitoring, design aggregation, ranking, and structural feature extraction) was developed and operated with Claude Code (Anthropic), run primarily with the Claude Opus 4.6 model.

### Cloning pooled BLS libraries

For pooled cloning of BLS libraries, we used the v4 plasmids that enable Golden Gate assembly for efficient cloning. Libraries were synthesized as single-stranded 300-mer oligonucleotide pools or double-stranded 450-mer multiplexed gene fragments (Twist Biosciences; **Supplementary Table 2**) and then amplified with sub-library-specific primers by PCR after determining the optimal number of cycles that resulted in sufficient amplification without higher molecular weight recombination products. The LSD library was ordered as double-stranded 450-mer multiplexed gene fragments (Twist Biosciences) but otherwise cloned similarly. Six 50-µL PCR reactions were assembled, each containing 2.5 ng of the oligo pool, 1 µM sub-library-specific forward and reverse primers (**Supplementary Table 4**), and NEBNext Q5 Hot Start HiFi 2× Master Mix (New England Biolabs, M0543S). PCR cycling conditions used were 13-17x cycles (depending on library) of 98°C for 10 s, 61°C for 10 s, 72°C for 180 s; followed by 72°C for 1 min. The long extension time is intended to reduce PCR recombination and mitigate barcode swapping. PCR reactions were then combined and run on a 2% (w/v) agarose (TopVision Agarose, Invitrogen) gel supplemented with SYBR Safe DNA Gel Stain for 55 min at 140 V, then gel extracted following standard protocols (ThermoScientific GeneJET Gel Extraction Kit).

Libraries were then cloned into precursor plasmid pJT431 containing the dCas9 and sgRNA scaffold with GoldenGate cloning using NEBridge Golden Gate Assembly Kit (BsaI-HF v2) (New England Biolabs, E1601). 10x reactions were used for larger libraries (SD, LSD), and 4x for smaller libraries (Cort1, IM1, IM2, Empties, Cort2, Cort3). Reactions were combined and desalted with the minElute PCR Purification kit (Qiagen, 28004).

The cloned precursor plasmids were then transformed into OneShot electrocompetent TOP10 *E. coli* cells (Invitrogen, C404050) via electroporation, using 3.8 µL reaction per 50 µL cells. Transformations were recovered with 2 mL warm S.O.C. Medium at 37°C for 1 h. A 1:10,000 dilution was plated on LB Agar plates with carbenicillin, while the remainder was either plated on four larger 245 × 245 mm plates (SD, LSD) or seeded into a 200 mL culture with LB and carbenicillin (others). Cultures were grown at 37°C for 14–18 h shaking at 225 rpm. Liquid cultures were processed using the HiSpeed Plasmid Maxiprep Kit (Qiagen, 12663) following manufacturer’s instructions.

The precursor plasmid pool was then spot-checked for protein-barcode linkage by full-plasmid sequencing of individual colonies per library (Plasmidsaurus). Upon verifying >90% correct linkage, they were then cloned into the pJT432 plasmid containing the sgRNA insert expression scaffold (**Supplementary Table 5**) using GoldenGate cloning with PaqCI (New England Biolabs, R0745) and T4 DNA ligase (New England Biolabs, M0202) at 37°C for 1 h followed by 5 min at 60°C heat inactivation. The cloning reactions were purified and concentrated as for the precursor plasmid pools. The completed plasmid pools were then transformed and purified using the same method as the precursor plasmid pools and similarly sequenced to confirm correct assembly.

### Preparing dCas9-fusion ribonucleoprotein pools for BLS

To measure barcode swapping, we designed STOP controls that use a cassette of STOP codons in all three frames in place of a domain. Three STOP-control plasmids (pJT502–504) with unique sgRNA barcodes were cloned and individually confirmed not to produce HisTagged-dCas9 protein that was visible by SDS-PAGE after Ni-NTA purification. These plasmids were then mixed and spiked into the library plasmid pool at 5% of DNA molecules before transforming expression *E. coli*.

For the libraries used in the screens, completed plasmid libraries were electroporated into E. cloni EXPRESS BL21(DE3) cells (Lucigen) using 25-µL aliquots per reaction. Briefly, 1 µL plasmid DNA was added to pre-chilled cells, transferred to an electroporation cuvette, and pulsed using program Ec1. Cells were immediately recovered in 1 mL Expression Recovery Medium at 37°C for 1 h with shaking at 225 rpm. Transformation efficiency was estimated by plating 50 µL of a 1:1000 dilution on LB agar with 100 µg/mL carbenicillin to confirm >30× coverage of the library, while the bulk culture was inoculated into 50 mL LB + carbenicillin and grown at 30°C for ≤16 h. For the comparison with chemically competent cells, the SD library was transformed into T7 Express LysY/Iq cells (New England Biolabs) by heat shock, using two 50-µL tubes per reaction with 75 ng of plasmid library, which were combined for overnight growth and then induced at 37°C for 3 h (**Supplementary Figure 2A**).

Expression cultures were then scaled up and induced. Cultures were expanded by inoculating 10 mL overnight culture into 250 mL 2×YT broth supplemented with 100 µg/mL carbenicillin and grown at 37°C until OD_600_ reached 0.7–1.0. Aliquots were harvested as uninduced controls, and cultures were then induced with 100 ng/mL anhydrotetracycline and 0.1 mM IPTG, followed by incubation at 16°C with shaking for 18–22 h. Cells were pelleted (6000 rpm, 15 min, 4°C), washed in PBS, and stored at −80°C for at least 12 h.

RNP pools were then purified from the induced cultures by nickel affinity chromatography. After thawing cell pellets on ice, they were lysed in BugBuster buffer (5 mL per g wet pellet) supplemented with rLysozyme, DNase I (final 5 U/mL), and protease inhibitors (Roche, Cat. #: 4693132001). Lysates were clarified by centrifugation (16,000 × g, 20 min, 4°C) and incubated with Ni-NTA agarose (Qiagen) pre-equilibrated in BugBuster buffer (1 mL slurry per 4 mL lysate). After a 30-min rotation at room temperature, bound proteins were washed twice in Tris wash buffer (50 mM Tris-HCl pH 7.5, 500 mM NaCl, 10% glycerol, 0.1 mM DTT, 20 mM imidazole), then eluted in Tris elution buffer containing 333 mM imidazole. Eluates were passed through 0.45-µm filters and concentrated using Amicon Ultra centrifugal filters (100-kDa cutoff) with repeated buffer exchange into storage buffer (50 mM Tris-HCl pH 7.5, 300 mM NaCl, 5% glycerol, 1 mM DTT, 0.1 mM EDTA). Final RNP libraries were stored at −20°C. RNP concentration at the protein level was determined by SDS-PAGE measurement of the 163–172 kDa dCas9 protein band using ImageLab (BioRad) analysis and a standard curve of BSA protein at known concentrations (500, 250, 125, and 62.5 ng).

For pools used in the Cort1 and IM1 library experiments, we added in the separately purified Empties library at 80% (Cort1 pool) or 30% (IM1 pool) by mass, to increase the number and abundance of controls in the pool. For the Cort2 experiment, we added in the Empties library at 70% by molarity at the plasmid step, before transforming bacteria for RNP expression. For the Cort3 and IM2 pools, we similarly added the Empties library at the plasmid step, at 10% by molarity alongside 5% STOP controls and 85% library.

### BLS library production optimization

We optimized the production of RNP libraries to achieve high coverage, low dropout, low barcode swapping, and low sequence errors. Electroporation was superior to chemical transformation in the expression step for avoiding bottlenecking, and overnight growth at 16°C, instead of 3 h at 37°C, reduced library skew (**Supplementary Figure 2A,B**). We note, however, that E. cloni EXPRESS cells lack the pLysS plasmid, which could potentially help better express SpCas9 ^169^. Barcode swapping across dCas9-protein fusions can occur if an expression cell takes up more than one plasmid, so plasmid libraries were introduced into E. coli for RNP production under transformation and growth conditions chosen so that most cells carry a single plasmid (**Supplementary Figure 2A**). Electrocompetent expression cells maintain higher transformation coverage than the chemically competent cells conventionally used for protein expression ^29^, but the high DNA doses that give that coverage also raise the co-transformation rate ^170^. To monitor co-transformation and mitigate barcode swapping, we included STOP-control plasmids with unique sgRNA barcodes lacking the C-terminal 6xHis-tag such that finding those barcodes in the resulting RNP pool serves as a proxy for co-transformation-mediated barcode swapping (**Supplementary Figure 3C**,**D**). By adjusting conditions, we reliably obtained transformation doses (1–3 ng per 25 µL of cells) that achieved library coverage of >100 colonies per element while keeping the estimated co-transformation frequency well below 3% as measured with the STOP-controls. The combination of electrocompetent expression cells with DNA doses informed by STOP controls thus provides high coverage libraries with low dropout and low barcode swapping.

We also confirmed the great majority of protein-encoding sequences in the plasmids were error-free, with assistance from an internal proofreading mechanism. This mechanism relies on the fact that, after transformation and expression, the resulting barcoded proteins were subsequently purified via their associated 6xHis-tag. The 6xHisTag is located at the C-terminal end of the dCas9-fusions, after the domains. This location provides a reduction in errors in the final RNP pool because frameshift and nonsense mutations in the domain that arise, for example, during oligonucleotide synthesis, will result in protein without a 6xHisTag. Such errors are relevant because the oligonucleotide pools carried an expected nucleotide error rate of 1:3000. Historically, synthesis errors have been biased toward the 5′ end of the oligo (which encodes the domain here), and most of these errors are deletions (which would shift the reading frame here) ^171^. Those proteins will lose the HisTag and not be collected during the Ni-NTA purification.

Plasmid sequencing of colonies picked from the complete maxiprepped pools found that this mechanism would eliminate the 10.1%, on average, of RNPs in the pool containing such errors (**Supplementary Figure 3A**,**B**). Another 5.1% contained errors in the sgRNA spacer that would prevent a sequencing read from aligning with the library reference. With those errors eliminated, we found that, across nine library clonings (91 colonies), 1.4% and 6.5%, on average, of the remaining plasmids contain a missense mutation or sgRNA swap, respectively, that would be included and undetectable in the final BLS data (**Supplementary Figure 3B**). Therefore, o*n* average, 92.1% of BLS reads are associated with error-free constructs (n=9 libraries, **Supplementary Figure 3A**,**B**).

### BLS pulldowns

On K562 cells, we tested a mini-pool of RNPs consisting of an Empty negative control and ProG and anti-CD32 scFv positive controls. Cells were treated with this pool for the time and temperature indicated in each figure legend. Cells were pelleted by centrifugation at 400 × g for 3 min at 4°C and the media containing RNPs was aspirated. Cells were then washed four times by resuspending cells in 1 mL wash buffer (PBH; 0.01 g/mL BSA, 0.5 mg/mL Heparin Sodium (Sigma-Aldrich, H3393), and 1 cOmplete EDTA-free protease inhibitor tablet from Roche per 50 mL buffer in PBS, filter-sterilized), pelleting cells by centrifugation at 400 × g for 3–4 min at 4°C, and aspirating the supernatant before sgRNA extraction.

For mouse cortical cultures, all BLS pulldowns were performed on DIV7 cultures prepared as described above, except for the LSD screen, where DIV8 cultures were used that had been silenced on DIV7. RNP pools were added directly to cells in media, at 1 million cells per well of a 6-well plate in 2 mL (SD, LSD) or 1.5 mL (Cort1, Cort2, Cort3, IM1, after removing 0.5 mL to concentrate the dose), for 15 min (SD, LSD) or 1 h (SD, LSD, Cort1, Cort2, Cort3, IM1) at 37°C. The dose of RNP pool added was 1561 and 6517 ng/mL (SD), 1572 ng/mL (LSD), 2569 ng/mL (Cort1) and 3290 ng/mL (Cort2), corresponding to dCas9-fusion protein concentrations of 9 to 38 nM. Immediately following pulldowns, media was aspirated from cells before gently washing four times with 2 mL cold PBH wash buffer.

For human iPSC-derived neurons, BLS pulldowns were performed on cells plated at 2–3 million per well in 6-well plates. RNP pools (SD, LSD, Cort1) were added directly to cells in media for 1 h at 37°C at 4,500 ng/mL.

To conduct BLS on PBMCs, 1 million freshly thawed cells per sample in cell culture media were transferred to 15-mL conical tubes prior to the addition of RNPs, which were bound at 37°C for 15 min. RNP media was then aspirated, and cells were washed 4x with 10 mL wash buffer, spinning down at 300 × g for 4 min at 4°C. Cells were then resuspended in 1 mL 1% BSA in PBS at a concentration of 200–400 cells/µL and filtered through a 40-µm cell strainer. A fraction of this single-cell suspension was used for single-cell RNA sequencing as described below, while the remainder went towards bulk sgRNA extraction.

We also included two sets of spike-in control sgRNAs, which are purified, chemically modified synthetic sgRNAs (Synthego) carrying stabilizing 2′-O-methyl analogs and 3′-phosphorothioate linkages at their ends. These sgRNAs are unbound by any Cas9 protein (**Supplementary Table 6**). The “pre” set of synthetic sgRNAs was spiked into the RNP pool before treating cells at 20% by volume from a ~1 ng/µL stock and 1 µL (~1 ng) of the “post” set was spiked into both the pulldown and input samples when they were in lysis buffer (i.e. the first step of RNA extraction). The post spike-ins thus estimate the maximal enrichment scores possible with a barcode that suffers no loss, while the pre-spike-ins estimate the minimal enrichment if apo-sgRNA does not bind cells more than RNP.

### Bulk sgRNA extraction from cell pulldown

To recover cell-bound barcodes for sequencing, total RNA (including sgRNA) was extracted using the miRNeasy Tissue/Cell Advanced Mini Kit (Qiagen). In brief, residual wash buffer was removed completely, and cells were transferred to an RNase-free area. Adherent cells were lysed directly on the surface of the plates with Buffer RLT (260 µL), and cells were homogenized by pipetting up and down, then vortexing for 1 min. 1 µL of the input RNP library was identically added to Buffer RLT to serve as an input control. Then, post-spike synthetic sgRNAs (1 µL of pSg8-13 pool, ~1 ng) were spiked into samples. Then, homogenized lysates from cell pulldown samples were passed through gDNA Eliminator spin columns, whereas input samples bypassed this step. Kit instructions were then followed and sgRNA was eluted in 30 µL of RNase-free water, then the elution step was repeated with the same eluted water to maximize sgRNA recovery. Recovered sgRNA was immediately transferred to ice for use downstream or −80°C for long-term storage.

### sgRNA-sequencing library preparation using single-sided priming

We prepared single-sided sgRNA-sequencing libraries with the xGen RNA-seq kit (IDT 10009866), following the manufacturer’s instructions except for the following modifications. Before the RNA fragmentation step, a custom gene-specific primer mix (**Supplementary Table 4**) diluted to 2 µM was used in place of the F1 reagent to specifically prime from the sgRNA scaffold region and to omit the default random RT primers. Reactions were incubated at 94°C for 10 s followed by 65°C for 5 min. The 10-min incubation at 25°C was omitted for the reverse transcription reaction. Post-reverse transcription, residual single-stranded sgRNA was removed via Exonuclease I digestion with a 30-min incubation as extended digestion times could improve degradation of residual single-stranded primers ^172^. cDNA was purified using SPRIselect beads according to the manufacturer’s instructions (Beckman Coulter) with a 1.5x bead ratio to optimize cDNA selection corresponding to the sgRNAs of interest.

Following adaptor addition, indexing PCR was performed using NEBNext 2× PCR Master Mix and xGen Unique Dual Index (UDI) Primers (10 µM). A PCR master mix comprising 25 µL of NEBNext 2× PCR Master Mix and 10 µL nuclease-free water was prepared and combined with 5 µL of UDI primer and 10 µL of adaptase-treated cDNA. Thermal cycling conditions were as follows: 98°C for 2 min, 14–16 cycles (input) or 23 cycles (cell pulldown) of 98°C for 20 s, 60°C for 30 s, and 72°C for 30 s, followed by 72°C for 1 min.

Indexed libraries were size-selected, quantified and sequenced. The entire post-indexed PCR sample volumes were run on a 2–2.5% (w/v) agarose (TopVision Agarose or UltraPure Agarose 1000, Invitrogen) gel supplemented with SYBR Safe DNA Gel Stain for 55–75 min. DNA fragments ~265 bp were extracted under a blue gel illuminator (ThermoScientific GeneJET Gel Extraction Kit). Purified libraries were quantified using a Qubit 3.0 Fluorometer (Invitrogen, Q33216) and sequencing was performed on an Illumina NextSeq500 or NovaSeq X Plus with appropriate read lengths for the experiment (R1 ≥ 12 cycles for the UMI, i7, and i5 indices at ≥8 cycles each, and R2 ≥ 63 cycles for the guide barcode). For sequencing runs consisting of only bulk BLS samples, we added 20% PhiX for sequence diversity. This library preparation method was used for all bulk BLS screens.

For the base-resolution analysis of sgRNA stability, reads that contained a perfect 9-nucleotide anchor sequence and the first 10 anchor-proximal nucleotides of a unique spacer sequence were mapped to the sgRNA library, and then checked base-by-base for matches to the reference sequence at each position, working 3′→5′. The plotted value at each position reflects the fraction of reads in that category that match the reference up to at least that position. The T7 promoter was included in the reference to determine the transcription start site.

### sgRNA-sequencing library preparation using two-sided PCR off 5′ extension

For comparison, we prepared two-sided sgRNA-sequencing libraries that include priming off the exposed 5′ sgRNA extension. Reverse transcription (RT) was performed using SuperScript IV First-Strand Synthesis System (Thermo Fisher Scientific) with the same gene-specific primer mix (equimolar pool of JT1091 and JT1126–1130) diluted to 2 µM. Input RNA amounts were 50 ng for reference samples and 1 µg for pulldown samples. Each 20-µL RT reaction contained 13 µL RNA with annealed primer, 4 µL 5× SSIV buffer, 1 µL 100 mM DTT, 1 µL RNase inhibitor, and 1 µL SSIV reverse transcriptase (200 U/µL). Reactions were incubated at 65°C for 5 min, chilled on ice for 2 min, and then cycled at 50°C for 10 min and 80°C for 10 min. cDNA was purified using SPRIselect beads (Beckman Coulter). Briefly, RT reactions (20 µL) were brought to 40 µL with Low EDTA TE buffer and incubated with 1.5× volumes (60 µL) of SPRIselect beads at room temperature for 5 min. Beads were immobilized on a magnetic rack, washed twice with freshly prepared 80% ethanol, and eluted in 12 µL Low EDTA TE. After a 2-min incubation, eluates were cleared on the magnet and 10 µL was transferred to a new PCR tube for indexing PCR.

Libraries were indexed using NEBNext 2× PCR Master Mix (New England Biolabs) and either custom i7 primers (JT1132–JT1143) or Takara SMARTer RNA dual index primers (D501–D508). Indexing primers were used at 10 µM (2.5 µL each) or 12.5 µM for Takara primers (2 µL each). Each 50-µL reaction contained 25 µL NEBNext Master Mix, primers as described, 2 µL purified cDNA, and nuclease-free water. PCR cycling conditions were 98°C for 2 min; 14 cycles (input) or 23 cycles (pulldown) of 98°C for 20 s, 57°C for 30 s, and 72°C for 30 s; followed by 72°C for 1 min and hold at 4°C.

### BLS analysis by BinderFinder

A custom analysis pipeline named BinderFinder was built to analyze BLS reads. First, the sequencing reads were aligned to an index of sgRNA spacers using bowtie1 ^173^. UMI_tools ^174^ was applied to deduplicate the reads based on a 12-bp UMI (which is added within an extension of the reverse transcription primer). Deduplication used the default direction method except for samples where the UMI network was too large, so the unique method was used. For each sequencing library we then computed the alignment rate (uniquely aligned reads as a percentage of all raw reads) and the sequencing saturation (the fraction of aligned reads removed as duplicates of an already-observed UMI-spacer molecule).

We modeled co-transformation with the STOP controls using a Poisson model of per-cell plasmid uptake. Because a STOP-control barcode (spiked in at 5% of plasmids) is recovered in the purified RNP pool only when a cell also takes up a functional His-tagged plasmid, the expected STOP-count fraction follows from the Poisson probabilities of single- and multi-plasmid uptake.

A barcode was retained only if it had at least 10 counts in both the Input reference and the Pulldown. Read counts were normalized by total sequencing depth, and enrichment values (ρ) were computed as the log2 ratio of normalized Pulldown to normalized Input counts.

Hits were called independently for each screen condition and RNP pool. Barcode enrichments (ρ) were averaged across biological replicates within each barcode and were then collapsed by unique protein sequence, taking the mean across that sequence’s barcodes as its effect size. For the cortical secreted domain and long secreted domain screens, the null distribution was the pooled barcode-level enrichment of the random-sequence controls, which are dCas9 RNPs displaying an arbitrary peptide of matched design length and therefore measure the carrier together with the nonspecific stickiness that any peptide contributes. The empty controls served as the null for the mutational scanning libraries, where each variant is compared against its own parent and the empties represent the fully disrupted end of the scale. The hit threshold used throughout was set at three robust standard deviations (median absolute deviation × 1.4826) above the median of that null.

Elements represented by two or more distinct barcodes were tested by a one-sided Welch’s t-test (greater) of their barcode enrichments against the null, with Benjamini–Hochberg correction across all such elements in that condition and were called hits when they both exceeded the hit threshold and reached FDR < 0.10. Elements represented by three or more barcodes were also called hits when every one of their barcodes exceeded the hit threshold, independent of the t-test. Elements represented by a single barcode were only assessed by ρ. For the secreted domain and long secreted domain tiling libraries, where each tile carries a single barcode, independent evidence instead came from overlapping tiles. A tile exceeding the hit threshold was called a hit only when another tile of the same protein that also exceeded the hit threshold shared a contiguous stretch of at least 10 aa with it. Single-barcode elements that exceeded the hit threshold without such supporting evidence, including isolated tiles, are reported as candidates rather than hits.

When analyzing mutation scanning data, we averaged ρ across biological replicates within each barcode and then averaged over each variant’s barcodes. To compare variants from different libraries on one common axis, we expressed each effect as a BLS normalized enrichment relative to the wild-type-to-Empty span of that library. Writing 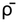 for the mean enrichments, we defined normalized enrichment = (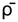(variant) − 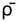(WT)) / (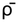(WT) − 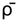(Empty)). For the VGF C-terminal region, substitution scans of tile 51 with N, D, and K substitutions and a saturating deep mutational scan of tile 55 from the Cort2 and Cort3 screens on cortical cultures were analyzed and visualized together. In these experiments, BLS enrichment is normalized to the abundance of each variant in the input library but not to any measure of its folding.

### Single-cell BLS library preparation

For single-cell BLS, the IM1 RNP pool was purified by size-exclusion chromatography and combined with empty-control RNPs at a 70:30 ratio. Freshly thawed PBMCs (1×10^6^ per sample) were blocked in RPMI with 10% FBS at room temperature for 10 min and then incubated with the pool at 7,529 ng/mL in 1 mL culture media in a 15-mL conical tube at 37°C for 15 min. Cells were heavily washed four times with 10 mL cold PBH wash buffer and passed through a 40-µm strainer. Viability was confirmed to exceed 95% before loading, and dead cells were included in the count used for loading. Cells were loaded on a Chromium controller using the Chromium GEM-X Single Cell 5′ Kit v3 with the GEM-X 5′ Feature Barcode Kit v3 and GEM-X 5′ Chip Kit (10X Genomics, user guide CG000735), targeting 3,000 cells per sample. 5′ capture was used because it is compatible with the unmodified sgRNA scaffold present in BLS libraries. Gene-expression and sgRNA-barcode libraries were prepared according to the manufacturer’s instructions using emulsion-safe consumables through the GEM-RT step, with 13 cycles of cDNA amplification and 16 cycles of gene-expression library construction. Feature-barcode amplification required more cycles than the default: the sgRNA-barcode library was amplified with 15 cycles of feature PCR followed by 10 cycles of sample-index PCR. Because the sgRNA amplicon (252 bp) co-migrated with a 200-bp primer-only product, the final library was gel-extracted from a 2.5% agarose TBE gel rather than SPRI-selected. Libraries were quantified by Qubit and Bioanalyzer before sequencing.

### Single-cell BLS analysis

The single-cell sequencing data from the PBMC screen was analyzed using CellRanger count (10X Genomics) with the parameter min-crispr-umi lowered to 1. Screen replicates were aggregated. Cell types were annotated in Loupe using the AMLbloodcell.csv available on the 10X Genomics website. Data was filtered to remove cells with extreme outlier counts of sgRNAs (≥1000 total sgRNA UMIs per cell), which may be due to an RNP aggregate being captured. Cells were re-clustered and t-SNE visualizations generated in Loupe. For single-cell BLS, sgRNA enrichments were computed by normalizing sgRNA UMIs in the single-cell data against bulk sgRNA-sequencing of the input library, and enrichments and hit thresholds were calculated on T-cell and monocyte pseudobulk populations separated by cell-type marker expression in the matched single-cell mRNA data, with the hit threshold set against the empty controls as above.

### HaloTag-HA recombinant proteins

Recombinant HaloTag- and HA-tagged individual proteins were purified using mammalian expression. Plasmid constructs encoding a signal-HaloTag-linker-Ligand-linker-HA-6xHis were cloned and expressed in CHO cells or HEK293T. Then secreted protein was collected from the supernatant and purified using Ni-NTA (TurboCHO service from Genscript or HEK IgG service from Twist Biosciences).

### Surface binding flow cytometry with HA tag

Surface binding of individual dCas9-fusion RNPs was measured by anti-HA staining and flow cytometry. For K562 cells, individual RNPs were mixed with the cells, allowed to bind, then washed with either PB (PBS 1% BSA) or PBH (PBS 1% BSA with 0.5 mg/mL heparin sodium) ^175^ (specific conditions described in legends). Binding was measured with an APC-conjugated antibody targeting the HA-tag (anti-HA.11, BioLegend, 901524; antibodies are listed in **Supplementary Table 7**). Surface binding of purified Halo-HA-tagged fusion proteins on cortical cultures was measured similarly, with the following modifications. Cortical cultures were dissociated and incubated with the purified proteins at 37°C for 15 min (10 µg/mL, 179–259 nM, or 2 µg/mL, 36–52 nM, depending on the experiment), then washed with PBH, stained with the anti-HA APC antibody, and washed twice more. The cells were measured on a Cytek Aurora, with >5k events passing a tilted-oval FSC-A/SSC-A viability gate (P1) fitted per experiment and cell line, followed by SSC-A/SSC-H doublet exclusion (P2). Surface binding on human PBMCs was measured with the same protocol, with the following modifications: freshly thawed PBMCs were incubated with 2 µg/mL individual dCas9- or HaloTag-fusion proteins at 37°C for 15 min, washed once, then stained at 4°C for 2 h with the anti-HA APC antibody together with cell-type marker antibodies against CD3 (FITC, clone OKT3, Thermo Fisher, 11-0037-41) and CD14 (PE, clone 61D3, Thermo Fisher, 12-0149-41), and washed twice more before flow cytometry. Surface binding on 3T3 fibroblasts was measured with the same protocol: cells were dissociated, incubated with 2 µg/mL Halo-HA-tagged protein (40–52 nM, dose-matched by mass) at 37°C for 15 min, washed, stained with the anti-HA APC antibody at 4°C for 90 min in the dark, washed twice more, and analyzed on the Cytek Aurora.

### Ligand binding and competition assays with HaloTag

To measure ligand uptake in 3T3 and HEK293T cells, cells were first seeded in multi-well plates the night prior. Halo-tagged recombinant proteins were conjugated with the Janelia Fluor HaloTag ligands JF552 or JF669 (Lavis laboratory at the Janelia Research Campus, HHMI ^176^), at a 1:1 ratio at RT for 10 min, then added directly to cells in media for 1 h at 37°C at the concentrations noted in the figure legends. Media was then aspirated and cells were washed 2x with 1% BSA in PBS, then dissociated with TrypLE Express (Gibco, 12604021) at RT for 3 min. Dissociated cells were strained through 70-µm mesh 96-well plate strainers (Bulldog Bio ARMS9670) into U-bottom 96-well plates. Flow cytometry was performed using the Cytek Aurora in conventional mode.

Assays in mouse primary cortical cultures were performed similarly with the following modifications: 60,000 freshly dissociated cells were plated on coated 96-well plates as previously described and assays were conducted on DIV7, DIV8, or DIV12. Uptake assays in K562 cells were performed similarly, with the following modifications: using cold PBS containing 1% BSA as the wash buffer, with three washes, and without dissociation. For PBMC, cells were treated with HaloTag proteins for 1 h at 37°C in suspension, washed in cold RPMI with 10% FBS, stained overnight at 4°C with CD3-FITC and CD14-PE (and HA-APC when applicable), and washed twice with cold PBH wash buffer before flow cytometry.

Competition assays were performed similarly, but with a second protein lacking a HaloTag that was added to cells first. Untagged competitors were recombinant mouse RAP/LRPAP1 (Fisher Scientific, 501621688), recombinant human ApoE2, ApoE3, and ApoE4 (PeproTech, 350-12, 350-02, and 350-04), and human amyloid-β (1–42) (AnaSpec, AS-60479-01). We note that not all fluorescent signal necessarily comes from internalized dye, and surface-bound dye could contribute to the fluorescence.

### Protein treatments followed by immunostaining and microscopy

DIV7 E16.5 primary mouse cortical cultures plated in glass-bottom 24-well plates (Cellvis, NC0397150) were treated with either commercially purchased untagged proteins resuspended in 0.1% BSA in PBS or custom-ordered Halo-HA-tagged proteins from Genscript diluted in PBS, which were added directly to culture media at varying concentrations. 15-min and 1-h treatments were used to measure binding of Halo/HA-tagged proteins. Treatments were stopped by removing media and washing cells twice with 1% BSA in PBS, after which cells were immediately fixed as described below.

Following protein treatment, DIV7 primary cortical cell cultures were fixed directly in their glass-bottom plates with a 4% (v/v) paraformaldehyde (Electron Microscopy Sciences, 5710) and 4% (w/v) sucrose solution in PBS at RT for 15 min, then washed three times with 1x PBS and stored at 4°C until staining. For staining, the cells were first blocked with 1% (w/v) BSA and 0.3% (v/v) Triton X-100 in PBS (blocking buffer) at RT for 1 h, then incubated in primary antibodies diluted in blocking buffer overnight at 4°C. The next day, cells were washed three times with PBS then incubated with secondary antibodies in blocking buffer at 4°C overnight. Cells were washed three times with PBS prior to mounting with Fluoromount G (Southern Biotech, 0100-01) and stored covered at 4°C until imaging. Immunostained cultures were imaged on the Leica Stellaris X5 confocal microscope (Neurobiology Imaging Facility) with a 40x objective at 512×512 or 1024×1024 resolution and 16-bit depth, using Leica Application Suite X (LAS X).

Primary antibodies used are as follows: mouse anti-MAP2 (1:3000, Sigma, MAB3418), rabbit anti-NeuN (1:500, Sigma, ABN78) or mouse anti-NeuN (1:1000, Sigma, MAB377), goat anti-SOX9 (1:500, R&D, AF3075), anti-HA from rat IgG1 (1:1000, Sigma, ROAHAHA). Secondary antibodies used are as follows, at a dilution of 1:1000: donkey anti-rabbit AlexaFluor488 (Invitrogen, A21206), donkey anti-rat AlexaFluor488 (Jackson, 102649852), donkey anti-mouse AlexaFluor568 (Invitrogen, A21202), donkey anti-mouse Cy3 (Jackson, NC98427940), donkey anti-rabbit AlexaFluor568 (Invitrogen, A10042), donkey anti-goat AlexaFluor647 (Invitrogen, A21447).

### Microscopy analysis

Raw images were processed in ImageJ, and Z-stack projections were generated for HA-tagged binding experiments.

We used the QuPath Subcellular Detection plugin and custom macros to quantify the percentage of SOX9-overlapping HA puncta, and ImageJ custom macros to determine the percentage of MAP2-overlapping HA puncta. The reported total puncta counts are based on the QuPath counts, which highly correlate with ImageJ counts (data not shown). Overlap percentages were calculated only for proteins with more than 10 called puncta. The puncta counts are from 1.35 × 10^4^ µm^2^ fields (1024 × 1024 pixels at 0.114 µm per pixel, 116 × 116 µm).

To quantify the proportion of different primary cortical cell types expressing a given immediate-early gene, the Positive Cell Detection plugin in combination with custom macros in QuPath was used to identify SOX9+ or NeuN+ nuclei, then determine if those nuclei co-expressed the immediate-early gene of interest (c-Fos or EGR1). For images that used MAP2 as a neuronal cell marker instead of NeuN, we could not automate cell identification due to MAP2’s morphology. For those images, we manually counted all markers (i.e., MAP2, SOX9, c-Fos, and/or EGR1). We also confirmed that QuPath automated quantification of the nuclear markers (e.g., SOX9, EGR1) yielded results that were not significantly different from the manual counts for those images (data not shown). In all cases, ≥5 frames were quantified per biological replicate.

For mitogenic effect measurements, to quantify many cells and avoid potential positional biases, ~10 mm^2^ tiled images were taken with the Leica Stellaris X5 and cell type proportions were determined for each condition by quantifying the number of SOX9+ and NeuN+ nuclei in QuPath as described above. A single tiled image was quantified per well, with three biological replicate wells.

### Western blotting

Cortical cultures were washed twice with ice-cold PBS and lysed directly in the well in 1× Laemmli (LDS) buffer, using 250 µL per 10^6^ cells in a 6-well plate or 140 µL per 5×10^5^ cells in a 12-well plate. Lysates were heated at 72°C for 10 min and then at 95°C for 10 min, cleared at 21,000 × g for 5 min, and 10–30 µL was resolved on 4–12% SDS NuPAGE gels at 150 V for 75–80 min in pre-chilled MOPS buffer. Proteins were transferred to ethanol-activated PVDF membranes and detected by enhanced chemiluminescence. LRP1 knockout iPSCs (BR24 clone 219, carrying a single-base insertion and premature stop codon on both alleles) and the isogenic wild-type clone 220 were lysed and blotted on the same system, probing the LRP1 β-chain (rabbit anti-LRP1, 1:1,000; expected 85 kDa) with GAPDH as a loading control (mouse anti-GAPDH, 1:10,000; expected 37 kDa).

### Cell proliferation assay

Proliferation of cortical cultures was measured with CellTiter-Glo (Promega). Cells were plated at 2.5×10^4^ per well in 100 µL of Neurobasal complete medium in white opaque-walled 96-well plates. On DIV3 the medium was fully exchanged and proteins were added at the doses given in the figure legend, then the assay was read on DIV7. Wells containing medium without cells provided the background luminescence control. Plates were equilibrated to room temperature for 15 min, an equal volume (100 µL) of CellTiter-Glo Reagent was added, contents were mixed for 2 min on an orbital shaker at 250 rpm to lyse the cells, and plates were incubated for a further 10 min at room temperature before luminescence was recorded on a BioTek plate reader.

### mRNA-seq after protein stimulation or CRISPRi/a perturbation

RNA-seq was performed using two methods. In one experiment, DIV7 silenced primary cortical cultures or K562 cells were treated with EGF-like proteins and other ligands for 6 h. RNA extraction was then performed with the miRNeasy Tissue/Cell Advanced Mini Kit (Qiagen) as described above. Polyadenylated mRNA was then isolated from 250 ng total RNA with the NEBNext Poly(A) mRNA Magnetic Isolation Module (New England Biolabs, E7490). Library preparation was carried out with the NEBNext UltraExpress RNA library prep kit (New England Biolabs, E3330) and NEBNext Multiplex Oligos for Illumina (Dual Index Primers Set 1) (New England Biolabs, E7600) according to manufacturer’s instructions. Thirteen cycles were used for the PCR enrichment of adaptor-ligated DNA, and bead-purified libraries were then sequenced on an Illumina NextSeq.

All other RNA-seq experiments were performed by Plasmidsaurus. Samples were stored in Zymo DNA/RNA Shield until processing by Plasmidsaurus, which comprised RNA extraction, cDNA synthesis incorporating unique molecular identifiers (UMIs), and Illumina sequencing to approximately 2×10^7^ raw reads per sample, yielding up to 1×10^7^ UMI-deduplicated reads.

For Plasmidsaurus-sequenced datasets, the alignment was performed by Plasmidsaurus as follows: reads were quality-trimmed with fastp (v0.24.0; poly-X trimming, Q15 threshold, 50-bp minimum length) and aligned with STAR (v2.7.11) to the GRCm39 mouse or GRCh38 human genome, deduplicated by UMI sequence with UMIcollapse (v1.1.0), and quantified at the gene level with featureCounts from the Subread package (v2.1.1, strand-specific) against the Ensembl gene annotation. Quality metrics from RSeQC (v5.0.4), Qualimap (v2.3), and FastQC (v0.12.1) were aggregated with MultiQC (v1.32). For NEBNext UltraExpress (NEB E3330S) libraries, transcript-level abundances were quantified with salmon (v1.11.4) by selective alignment against a k=31 index built with gffread (v0.12.9) from the mm39 and hg38 NCBI RefSeq annotations, with the library type auto-detected as ISR and GC-bias correction enabled, and transcript-level TPM and estimated counts were aggregated to gene level by summing across transcripts using transcript-to-gene mappings extracted from the GTF with gffread. These salmon gene-level counts were the input to differential expression for these libraries. For Plasmidsaurus-sequenced datasets, gene-length-normalized TPM was instead computed from the featureCounts gene counts using union-exon gene lengths.

For differential gene expression, gene-by-sample count matrices from both upstream pipelines were re-analyzed identically downstream. Differential expression was performed in Python using PyDESeq2 v0.5.2 ^177,178^. For each dataset and cell type, one model was fitted across all conditions, with condition as the only term and the carrier-treated or control samples as the reference level. Genes with fewer than 10 counts across all samples in a comparison were filtered out. Size factors were estimated by the median-of-ratios method, dispersions by the DESeq2 shrinkage estimator, and significance by the Wald test with Benjamini–Hochberg correction. Cook’s-distance outlier refitting was retained (refit_cooks=True), while the post-hoc Cook’s-distance and baseMean independent filters were disabled. Genes were considered differentially expressed at adjusted p-value < 0.05 and |log2 fold change| > 1.0. Log2 fold-change estimates were shrunk with the apeGLM method ^179^ for visualization and gene ranking only, and significance calls used the unshrunk estimates.

For comparing baseline expression of receptor genes across cell types, we pooled untreated/negative-control samples from separate experiments. The samples included are PBS- and Halo-HA-treated replicates for 293T and 3T3, HA-only/carrier-treated replicates for cortical cultures, untreated PBMCs, and safe-targeting-CRISPRa plus carrier replicates for K562.

### Biolayer interferometry (BLI)

BLI was performed by AdaptyvBio starting with DNA optimization to promote adequate expression of all sequences, followed by a cell-free expression protocol, then BLI. Each target was introduced at 100 nM and 1000 nM against the immobilized binder. The targets were human EGFR (Acro Biosystems EGR-H5222), human transferrin receptor 1 (Acro Biosystems CD1-H5243), gp130 (Acro Biosystems ILT-H52H2), and the human LRP1 complement-type repeat cluster IV ectodomain (Acro Biosystems LR1-H5256, residues 3332–3779). Running buffer was 10 mM HEPES, 150 mM NaCl, 0.2% Tween-20 with 3 mM EDTA, except for LRP1, which was run EDTA-free with 2 mM CaCl2 because its complement-type repeats coordinate calcium. BLI binding kinetics data were analyzed using a custom Python pipeline built on matplotlib and scipy libraries. Each trace was referenced by subtracting the median of the 0 nM reference sensors from the same run, interpolated onto the trace’s time grid. Association was taken to begin at the first time point, and dissociation to begin at the response maximum. Each trace was fit independently by non-linear least squares with a 1:1 Langmuir model, excluding the first 2 s of association and the first 20 s of dissociation. A trace was fit only when its response at the highest concentration reached 0.4 nm and its dissociation dropped by at least 0.02 nm. The reported K_D_ is the geometric mean across replicates, and the error is the replicate range.

### Receptor identification by co-immunoprecipitation and LC-MS/MS

Cell lysates were prepared from either primary cortical cultures (150 million cells) or NIH/3T3 fibroblasts (~200 million) by lysis in buffer containing 50 mM HEPES pH 7.5, 150 mM NaCl, 1 mM EDTA, 1% Triton X-100, and protease inhibitors. Lysis proceeded by incubation at 4°C for 30 min with rotation followed by probe sonication (3 × 5-second pulses at 20–30% amplitude) and clarification at 10,000 × g for 10 min at 4°C. Clarified lysate was stored at −80°C, and protein concentration was measured using the Pierce Dilution-Free Rapid Gold BCA Protein Assay (Thermo Fisher Scientific, A55861).

HaloTagged ligands were conjugated to Magne HaloTag Beads (Promega, G7281) as follows: 150–200 µL bead slurry was washed twice with 1 mL Bead Binding Buffer (50 mM HEPES pH 7.5, 150 mM NaCl, without protease inhibitors), then resuspended in 250 µL buffer and incubated with purified HaloTagged ligand (1090 nM final concentration) at 4°C for 2–4 h with rotation. Lysate was then incubated with ligand-conjugated beads overnight at 4°C with rotation (for neurons we used 100 µL conjugated beads with 0.15 mg protein per IP; for 3T3 cells we used 75 µL beads with 1 mg protein per IP).

Beads were washed five times with Wash buffer (50 mM HEPES pH 7.5, 150 mM NaCl, 0.05% Tween-20), then buffer-exchanged into 50 mM Tris-HCl pH 8.0. Residual Triton X-100 was removed by incubation with Bio-Beads SM-2 (Bio-Rad, 1523920) at 4°C for 30–60 min, followed by two additional Tris buffer washes. Each bait condition was performed in duplicate alongside a HaloTag-only negative control. Beads were submitted in 100 µL of 50 mM Tris-HCl pH 8.0 to the Harvard Taplin Mass Spectrometry Facility for on-bead digestion and LC-MS/MS analysis.

At the facility, beads were washed at least five times with 100 µL 50 mM ammonium bicarbonate then 5 µL (200 ng/µL) of modified sequencing-grade trypsin (Promega, Madison, WI) was spiked in and the samples were placed in a 37°C room overnight. The samples were then centrifuged or placed on a magnetic plate if magnetic beads were used and the liquid removed. The extracts were then dried in a speed-vac (1 h). Samples were then re-suspended in 50 µL of HPLC solvent A (2.5% acetonitrile, 0.1% formic acid) and desalted by STAGE tip ^180^. On the day of analysis, the samples were reconstituted in 10 µL of HPLC solvent A (2.5% acetonitrile, 0.1% formic acid).

A nano-scale reverse-phase HPLC capillary column was created by packing 2.6-µm C18 spherical silica beads into a fused silica capillary (100 µm inner diameter x 30 cm length) with a flame-drawn tip ^181^. After equilibrating the column, each sample was loaded via a Thermo EASY-LC (Thermo Fisher Scientific, Waltham, MA). A gradient was formed and peptides were eluted with increasing concentrations of solvent B (90% acetonitrile, 0.1% formic acid). As peptides eluted, they were subjected to electrospray ionization and then entered an Orbitrap Fusion Lumos mass spectrometer (Thermo Fisher Scientific, Waltham, MA). Peptides were detected, isolated, and fragmented to produce a tandem mass spectrum of specific fragment ions for each peptide. Peptide sequences (and hence protein identity) were determined by matching protein databases with the acquired fragmentation pattern by the software program Sequest (Thermo Fisher Scientific, Waltham, MA) ^182^. All databases include a reversed version of all the sequences, and the data was filtered to between a one and two percent peptide false discovery rate.

### HEK293 LRP1 cell lines and ligand uptake

HEK293-6E lines stably overexpressing LRP1 either from its endogenous locus by promoter knock-in (HEK293-6E-Act) or from a recombinant LRP1 transgene (HEK293-6E-Rec), were originally described elsewhere ^144^. For transient overexpression, HEK293T-LentiX cells were transfected with 1.5 µg of an LRP1 expression plasmid (pJT651) or a GFP-marked control plasmid (pJT625, encoding a synthetic IgG surface marker) using polyethylenimine and assayed 3 days post-transfection. Uptake assays were then performed as described above with 80 nM pre-labeled HaloTag-JF552 ligand. Surface LRP1 on transfected HEK293T cells was measured by staining with the anti-LRP1 antibody clone 8G1 (Thermo Fisher, MA1-27198, 5 µg/mL) and an Alexa Fluor 647-conjugated anti-mouse secondary (2 µg/mL), followed by flow cytometry.

The LRP1 canopy minireceptor (pJT676) spans the P3 to P6 β-propellers and includes the LRP1 signal peptide, an HA epitope, a transmembrane segment, and a cytoplasmic tail. The minireceptor, and versions carrying asparagine-to-alanine substitutions in the SBiN motif, were delivered to HEK293T cells by lentivirus, selected with puromycin, and then GFP-positive transduced cells were mixed with untransduced cells before ligand treatment so that each well carried its own internal control. Surface expression of the HA-tagged canopy minireceptors was measured on live, unpermeabilized cells with the APC-conjugated anti-HA antibody described above (1 µL per test), alongside untransduced cells.

### Lentivirus production and transduction

Lentivirus was produced in HEK293T-LentiX cells (Lenti-X 293T, Takara Bio, 632180) seeded at 6–8×10^5^ cells per well of a 6-well plate, or 5×10^6^ cells per 10-cm dish for large-scale preparations and transfected the next day with the transfer plasmid and 3G packaging plasmids using polyethylenimine. Viral supernatant was harvested, filtered through a 0.45-µm low-protein-binding PVDF filter (Millipore, SLHV033RB), and concentrated with Lenti-X Concentrator (Takara, 631231) by combining one volume of concentrator with three volumes of clarified supernatant, incubating at 4°C for 30 min to overnight, and centrifuging at 1,500 × g for 45 min at 4°C. Target cells were transduced in the presence of polybrene at 8 µg/mL.

### CRISPR activation of LRP1

CRISPRa experiments targeting LRP1 were performed in stable K562-pJT258 CRISPRa (dCas9-NFZ) cell lines generated by lentiviral delivery and blasticidin selection. sgRNAs targeting LRP1 or safe-targeting controls were stably delivered by lentivirus that also encodes GFP. Cells were then selected with puromycin. Before performing flow cytometry assays, parental cells were mixed with sgRNA-transduced cells to provide an internal control. Halo-tagged proteins labeled with JF552 HaloTag ligand (200 nM) were added to cells at 80–100 nM and incubated at 37°C for 1 h. Cells were then washed three times with 1 mL cold PBS containing 1% BSA (400 × g, 3 min, 4°C) and measured by flow cytometry on a Cytek Aurora spectral analyzer. A GFP gate was set to separate CRISPRa-transduced (GFP+) from parental (GFP-) cells. All MFI ratios represent median fluorescence intensity ratios after P1 (viability) and P2 (doublet exclusion) gating. In addition, cells expressing LRP1 guides (pJT633, pJT634) or safe controls were stained with anti-LRP1 primary antibody (clone 8G1, Thermo Fisher, MA1-27198, 5 µg/mL) followed by anti-mouse Alexa647 secondary (Invitrogen A31571) and flow cytometry. As a positive control for CRISPRa, activation of CD2 was similarly measured by staining with the conjugated CD2-APC antibody (clone LT2, 8 µg/mL, Invitrogen, MA1-10132) and flow cytometry.

LRP1 expression in sgRNA-transduced cells was also measured by RNA-seq by Plasmidsaurus and analyzed with PyDESeq2 as described above.

### CRISPR interference of LRP1

CRISPRi experiments targeting LRP1 were performed in 3T3 mouse fibroblasts and primary cortical cultures using an all-in-one lentivirus encoding dCas9-ZNF705F-KRAB ^183^, an sgRNA, and a GFP marker. 3T3 cells were transduced and used in uptake assays ~15 days post-infection. Cortical cultures were transduced at DIV2 and used at DIV8–DIV9. Halo-tagged proteins labeled with JF552 HaloTag ligand were added at 80 nM final concentration and incubated at 37°C for 1 h. Cells were then kept on ice and washed twice on the plate with PBS + 1% BSA (250 µL/well for 96-well plates, 500 µL/well for 24-well plates), then resuspended and measured by flow cytometry on a Cytek Aurora spectral analyzer. A GFP gate was set to separate CRISPRi-transduced (GFP+) from uninfected (GFP–) cells. All MFI values represent median Halo-JF552 fluorescence in the GFP+ subpopulation after P1 (viability) and P2 (doublet exclusion) gating.

To measure CRISPRi-mediated reduction in LRP1 protein, transduced 3T3 cells and cortical cultures expressing LRP1 guides or the safe control were dissociated and fixed overnight at 4°C in 4% paraformaldehyde + 4% sucrose in PBS. Cells were then permeabilized with 0.3% Triton X-100 in PBS + 1% BSA for 30 min on ice, washed once with PBS + 1% BSA, and stained overnight at 4°C with rabbit anti-LRP1 primary antibody (clone SA0290, Invitrogen, MA5-31959, 1:200 dilution). Cells were then washed twice with PBS + 1% BSA, incubated with Alexa Fluor 568-conjugated anti-rabbit secondary antibody (8 µg/mL final, Invitrogen, A10042) at 4°C for 1 h, washed twice more, and analyzed by flow cytometry on the Cytek Aurora.

To measure CRISPRi efficiency and specificity at the transcriptional level, cortical cultures were transduced with CRISPRi lentivirus at DIV2, and at DIV8 cells were washed twice with cold PBS and lysed in Zymo DNA/RNA Shield for storage until RNA-seq analysis was performed by Plasmidsaurus and analyzed with PyDESeq2 as described above.

### Mass photometry

Soluble LRP1 (sLRP1), comprising the LRP1 ectodomain followed by a TEV protease site, a 3xStrep-tag II and a 6xHis tag, was expressed in HEK293-6E cells co-expressing RAP, purified by Strep-Tactin XT affinity chromatography followed by size-exclusion chromatography, and buffer-exchanged into the measurement buffer ^144^. His-tagged RAP was produced as described ^95^.

Mass photometry was performed on a OneMP mass photometer (Refeyn) as described previously ^144^. High-precision No. 1.5 glass coverslips (Thorlabs, CG15KH) and reusable silicone gaskets (3 mm diameter x 1 mm depth, Sigma-Aldrich, GBL103250) were cleaned by five alternating rinses of HPLC-grade isopropanol and Milli-Q water, then dried under a nitrogen stream. For each measurement, 15 µL of buffer (25 mM HEPES pH 7.5, 150 mM NaCl, 4 mM CaCl_2_, 1 mM TCEP) was added to a well and the focal position was locked using the instrument autofocus, after which 5 µL of diluted protein was added. HaloTag-tagged ligands were measured at 125 nM and RAP at 250 nM. Contrast was calibrated to mass in the same buffer using the 66, 146, 242 and 480 kDa species of NativeMark unstained protein standard (Thermo Fisher, LC0725), and movies were acquired with AcquireMP (Refeyn, v2.2).

For complex measurements, ligand was added in molar excess to sLRP1 and incubated at room temperature for 30 min before dilution into the well. Events with masses above zero were binned at 10 kDa, and the reported masses are the mean and standard deviation of the Gaussian fitted to each peak by the Refeyn MP software. Histograms were plotted in R.

### Surface plasmon resonance (SPR)

SPR spectroscopy was performed on a Biacore 3000 instrument (Cytiva) running at 25°C and a data collection rate of 1 Hz. The running buffer was 10 mM HEPES (pH 7.5), 150 mM NaCl, 2 mM CaCl_2_, and 0.05% Tween-20. sLRP1 was amine-coupled to CM5 chips according to the instructions of the manufacturer (Cytiva). For determination of binding kinetics, twofold titration series of the HaloTag fusion ligands (125 to 4,000 nM) and of RAP (15.6 to 500 nM) were injected over the surface for 180 s, followed by a 300-s dissociation phase and a 120-s regeneration injection of 50 mM sodium acetate, 10 mM EDTA, 1.5 M NaCl, pH 5.0. In BIAevaluation 4.1.1 (Cytiva), signals from the active flow cells were double referenced against the in-line reference cell and a 0 nM blank. Association and dissociation rate constants and the dissociation constant (K_D_) were determined using GraphPad Prism version 11.0 and the built-in “association then dissociation” one-site equation, with k_on_, k_off_ and B_max_ shared across each concentration series and the fit restricted to the first 200 s of each cycle. Reported K_D_ values are the fit estimate on a surface coupled at low density to minimize rebinding. As previously reported for this receptor, we were unable to saturate RAP binding to LRP1 ^144,184^. Consistent with this, these sensorgrams are difficult to fit with standard models.

### Neuron scRNA-seq analysis

We re-analyzed single-cell RNA-sequencing data generated by InDrops ^59,185^. Mouse cortical cultures at DIV7 were silenced and then either left untreated or depolarized with KCl (56.7 mM final) for 1 or 6 h. The count matrix was obtained from GEO (Series GSE121660) and analyzed with Seurat version 5.1.0 in R version 4.3.3. As per previous analyses ^186^, cells with fewer than 700 or more than 15,000 UMI counts were excluded, yielding 4,831 high-quality cells across 3 timepoints and 2 biological replicates. Seurat was used for count normalization, dimensionality reduction, clustering, and marker gene identification. Clusters were annotated with cell type identities based on expression of marker genes.

### VGF and LRP1 co-expression analysis

Single-cell co-expression of VGF and LRP1 was assessed using the CZ CELLxGENE Census ^187^, querying 3.8 million cells from normal human brain across four regions (hippocampal formation, hypothalamus, cerebral cortex, cerebellum). For each cell type and region, we calculated the percentage of cells expressing each gene (non-zero counts) and the percentage co-expressing both. Bulk tissue expression was obtained from GTEx v10 ^188^ as median TPM across 17 tissues, including 13 brain subregions, adipose, liver, and pancreas.

### VGF and LRP1 motif evolutionary conservation

Orthologs of human VGF (O15240) and LRP1 (Q07954) were obtained from OMA ^143^. Gene age was taken as the deepest taxonomic level of each gene’s OMA Hierarchical Orthologous Group, and co-presence across genomes was assessed by phylogenetic profiling ^189^ over the OMA genome set, which samples every gene against the same complete genomes. Intrinsic disorder was predicted with metapredict ^190^ version 3, using the 0.5 disorder threshold.

For per-residue conservation, orthologs were taken from pre-computed orthology databases: VGF from the OrthoDB v11 orthogroup ^191^, retaining only single-copy species (species with ≥2 divergent members, which were mis-clustered non-orthologous genes rather than isoforms, were removed), and LRP1 from OMA strict orthologous groups, which resolve the LRP1/LRP1B/LRP2 paralogs. Orthologs were aligned reference-anchored to the human sequence with MAFFT (--add --keeplength ^192^) so that every alignment column corresponds to a defined human position. Orthologs covering <60% of the human sequence or <20% identical to human were removed. Clades were assigned from NCBI Taxonomy with ETE3 ^193^ and pooled into Mammalia versus non-mammalian vertebrates, with approximate clade divergence times from TimeTree 5 ^194^.

Per position, the fraction of orthologs identical to the human residue was computed (gaps excluded, and positions covered in <50% of orthologs omitted). Whether functional-motif residues were more conserved than the rest of the gene was tested per group with a one-sided Mann–Whitney U (Wilcoxon rank-sum) test comparing motif-residue versus all other per-residue identity values (SciPy ^195^). LRP1 SBiN residues were defined as in ^97^, and the LRP1 β-propeller/dimer architecture as in ^120,121^.

### Human genetic constraint of LRP1

Variant counts for LRP1 were taken from gnomAD v4.1 exomes (730,947 individuals) and restricted to variants with an allele frequency below 0.001 ^196,197^. Expected counts were derived from a trinucleotide-context proportion-observed mutational model ^198^ fitted on synonymous variants pooled across ten genes that do not include LRP1. Observed over expected (o/e) ratios for missense and synonymous variants were computed in a 101-residue centered sliding window along the receptor and, separately, over the UniProt Q07954 spans of the eight YWTD β-propellers and the four complement-type repeat clusters. Each span was compared with the rest of the gene using a two-sided exact binomial test, under the null that the span and the rest of the gene share the same o/e ratio, without correction for multiple comparisons.

### Conservation and receptor structure analysis

Conservation scores for each residue within a protein were computed using ConSurf-DB ^199^. Rather than the precomputed per-UniProt scores, we submitted the full-length UniProt betacellulin sequence to the ConSurf server to obtain per-residue conservation grades. Precomputed AlphaMissense pathogenicity scores ^200^ were downloaded. The BTC-receptor co-structure was retrieved from PDB:8U4J ^201^. PyMOL was used with custom scripts to color structures by mutation impact. The FGFR2 minibinder co-structure was retrieved from PDB:7N1J ^7^, in which the minibinder is bound to FGFR4 domain 3. Interface burial for each binder residue was quantified as the number of its heavy atoms within 5 Å of a receptor heavy atom. Binder numbering follows the design and is three residues lower than the deposited construct, which carries an N-terminal GGG. AlphaFold3 co-structures of BTC and its receptors were generated to visualize and predict variant impacts ^202^.

### Quantification and statistical analysis

Flow cytometry data were acquired with Cytek SpectroFlo and analyzed in Python with the cytoflow package (v1.2) in Jupyter notebooks. The statistical test used, the definition of n, and the number of replicates are stated in the corresponding figure legend. Unless otherwise noted, biological replicates are independent cultures, and technical replicates are repeated measurements of the same sample.

### Resource availability

#### Lead contact

Further information and requests for resources and reagents should be directed to and will be fulfilled by the lead contact, Josh Tycko.

#### Materials availability

Plasmids generated in this study are being deposited to Addgene. Recombinant proteins and cell lines generated in this study are available from the lead contact on request.

## Data and code availability

We will submit the sequencing datasets to an accessible online repository. Code for analyzing Barcoded Ligand Sequencing data will be available in the package BinderFinder v2.0.0.

## Acknowledgements

We thank Shon Koren, Stella Sanalidou, Josh Waitzman, David Friedman, Lisa Traunmüller, Mark Andermann, Anirvan Ghosh, Balaji Subramanian, Seth Alper, Siyi Tracy Huang, Ava Carter, Tess Whitwam, Alexander Greben, Anna Hartmann, PingPing Zhang, Andrew Shuster, Xin Gu, Chris Davis, Bruno Gegenhuber, David Harmin, Hanqing Liu, Gavin Schlissel, Charlie Y. Shi, and members of the Greenberg and Pollak laboratories for helpful conversations and assistance. We thank J. H. Mikkelsen (Aarhus University, Biacore–Molecular Interactions Core Facility) for performing the SPR measurements. We thank Ross Tomaino and the Taplin Mass Spectrometry Facility, Viraga Haridas and the BCH PCMM Flow Cytometry core, Ahmad Almawi and the Center for Macromolecular Interactions, and Michelle Ocaña and the Neurobiology Imaging Facility at Harvard Medical School (RRID:SCR_018270) for advice, training, and use of their services and instruments. The Greenberg Laboratory is supported by the Allen Discovery Center Program, a Paul G. Allen Frontiers Group advised program of the Paul G. Allen Family Foundation and the Tang-Yang Autism Center at Harvard Medical School. K.T.S. was supported by the Novo Nordisk Foundation (NNF0073793). L.Q. was supported by the Shenoy Undergraduate Research Fellowship in Neuroscience (SURFiN) from the Simons Foundation. E.E.D. is a Damon Runyon-National Mah Jongg League, Inc. Breakthrough Scientist supported by the Damon Runyon Cancer Research Foundation and is supported by a Simons Foundation SFARI Fellows-to-Faculty Award. L.X. is supported by funding from NINDS (T32 NS007473). M.E.G. was supported by funding from NINDS (R01 NS115965 and R35 NS143029). J.T. is supported by the F99/K00 Fellowship of the National Institutes of Health (NIH-4K00DK126120-03) and BroadIgnite Award. This work was supported by funding from Impetus Grants (Norn Group), the HMS Neurobiology Opportunity Fund (NeuroSPARK), an NIDDK Innovative Science Accelerator (ISAC) award (U24DK128851), and the HMS Quadrangle Fund for Advancing and Seeding Translational Research (Q-FASTR).

## Author contributions

J.T. conceived of the project and contributed to most experiments. T.S. performed neuron treatments, imaging, RNA-seq, mutation-scanning and minibinder BLS, CRISPRi/a, and the cell proliferation assays. Z.B. performed neuron and cell line BLS and scBLS. J.T. performed the co-immunoprecipitation and mass spectrometry. A.L. contributed to the LRP1 mutagenesis studies. V.K. generated the CRISPRa cells. C.L.C., E.C., and M.G.F. generated the human iPSC-derived neurons used for BLS. A.M.L. generated the LRP1 knockout iPSC clones. O.G.P. and T.L.Y.-P. differentiated them and performed experiments in LRP1 knockout human iPSC-derived neurons. J.T., Z.B., T.S., and E.G. cloned libraries. X.S.W. cloned the all-in-one CRISPRi vector. J.T., Z.B., L.H., and T.S. purified RNPs. L.Q. and S.K. assisted with neuron BLS. J.C.C. performed VGF flow cytometry and CRISPRi. J.H. performed and analyzed mass photometry with supervision from K.T.S. E.E.D. assisted with Cort2 library design. X.S.W. and Z.B. performed Western blots. J.T. analyzed data throughout. L.X. analyzed the neuron scRNA-seq data. J.T., E.C.G., and M.E.G. wrote the paper. J.T., E.C.G., M.R.P., and M.E.G. contributed to funding. M.E.G. and M.R.P. supervised the project.

## Declaration of generative AI and AI-assisted technologies in the manuscript preparation process

The authors used Claude (Anthropic) during the preparation of this work for literature search, for development of some analysis and design code as described in Methods, and for copyediting of the manuscript text. All AI-assisted output was reviewed and verified against source data by the authors, who take full responsibility for the content of this publication.

## References

1. Uhlén, M., Karlsson, M.J., Hober, A., Svensson, A.-S., Scheffel, J., Kotol, D., Zhong, W., Tebani, A., Strandberg, L., Edfors, F., et al. (2019). The human secretome. Sci. Signal. 12. 10.1126/scisignal.aaz0274.

2. Cui, A., Huang, T., Li, S., Ma, A., Pérez, J.L., Sander, C., Keskin, D.B., Wu, C.J., Fraenkel, E., and Hacohen, N. (2024). Dictionary of immune responses to cytokines at single-cell resolution. Nature 625, 377–384.

3. Deutsch, E.W., Eng, J.K., Zhang, H., King, N.L., Nesvizhskii, A.I., Lin, B., Lee, H., Yi, E.C., Ossola, R., and Aebersold, R. (2005). Human plasma PeptideAtlas. Proteomics 5, 3497–3500.

4. Friedman, J.M. (2024). The discovery and development of GLP-1 based drugs that have revolutionized the treatment of obesity. Proc. Natl. Acad. Sci. U. S. A. 121, e2415550121.

5. Siepe, D.H., Henneberg, L.T., Wilson, S.C., Hess, G.T., Bassik, M.C., Zinn, K., and Garcia, K.C. (2022). Identification of orphan ligand-receptor relationships using a cell-based CRISPRa enrichment screening platform. Elife 11. 10.7554/eLife.81398.

6. Foster, S.R., Hauser, A.S., Vedel, L., Strachan, R.T., Huang, X.P., Gavin, A.C., Shah, S.D., Nayak, A.P., Haugaard-Kedström, L.M., Penn, R.B., et al. (2019). Discovery of Human Signaling Systems: Pairing Peptides to G Protein-Coupled Receptors. Cell 179, 895–908.e21.

7. Cao, L., Coventry, B., Goreshnik, I., Huang, B., Sheffler, W., Park, J.S., Jude, K.M., Marković, I., Kadam, R.U., Verschueren, K.H.G., et al. (2022). Design of protein-binding proteins from the target structure alone. Nature 605, 551–560.

8. Pacesa, M., Nickel, L., Schellhaas, C., Schmidt, J., Pyatova, E., Kissling, L., Barendse, P., Choudhury, J., Kapoor, S., Alcaraz-Serna, A., et al. (2025). One-shot design of functional protein binders with BindCraft. Nature.

9. Jiráček, J., Žáková, L., and Marek, A. (2020). Radiolabeled hormones in insulin research, a minireview. J. Labelled Comp. Radiopharm. 63, 576–581.

10. Miyamoto, K., Aoki, W., Ohtani, Y., Miura, N., Aburaya, S., Matsuzaki, Y., Kajiwara, K., Kitagawa, Y., and Ueda, M. (2019). Peptide barcoding for establishment of new types of genotype-phenotype linkages. PLoS One 14, e0215993.

11. Egloff, P., Zimmermann, I., Arnold, F.M., Hutter, C.A.J., Morger, D., Opitz, L., Poveda, L., Keserue, H.-A., Panse, C., Roschitzki, B., et al. (2019). Engineered peptide barcodes for in-depth analyses of binding protein libraries. Nat. Methods 16, 421–428.

12. Walter, J.D., Beffinger, M., Egloff, P., Zimmermann, I., Hürlimann, L.M., Ackle, F., Seifert, M., Kobold, S., Vom Berg, J., and Seeger, M.A. (2025). Flycodes enable simultaneous preclinical analysis for dozens of antibodies in single cassette-dosed mice. Proc. Natl. Acad. Sci. U. S. A. 122, e2426481122.

13. Smith, G.P. (1985). Filamentous fusion phage: novel expression vectors that display cloned antigens on the virion surface. Science 228, 1315–1317.

14. Boder, E.T., and Wittrup, K.D. (1997). Yeast surface display for screening combinatorial polypeptide libraries. Nat. Biotechnol. 15, 553–557.

15. Roberts, R.W., and Szostak, J.W. (1997). RNA-peptide fusions for the in vitro selection of peptides and proteins. Proc. Natl. Acad. Sci. U. S. A. 94, 12297–12302.

16. Hanes, J., and Plückthun, A. (1997). In vitro selection and evolution of functional proteins by using ribosome display. Proc. Natl. Acad. Sci. U. S. A. 94, 4937–4942.

17. Pollock, S.B., Hu, A., Mou, Y., Martinko, A.J., Julien, O., Hornsby, M., Ploder, L., Adams, J.J., Geng, H., Müschen, M., et al. (2018). Highly multiplexed and quantitative cell-surface protein profiling using genetically barcoded antibodies. Proc. Natl. Acad. Sci. U. S. A. 115, 2836–2841.

18. Wilson, D.S., Keefe, A.D., and Szostak, J.W. (2001). The use of mRNA display to select high-affinity protein-binding peptides. Proc. Natl. Acad. Sci. U. S. A. 98, 3750–3755.

19. Kamalinia, G., Grindel, B.J., Takahashi, T.T., Millward, S.W., and Roberts, R.W. (2021). Directing evolution of novel ligands by mRNA display. Chem. Soc. Rev. 50, 9055–9103.

20. Houseley, J., and Tollervey, D. (2009). The many pathways of RNA degradation. Cell 136, 763–776.

21. Sun, D., Han, C., and Sheng, J. (2022). The role of human ribonuclease A family in health and diseases: A systematic review. iScience 25, 105284.

22. Yamaguchi, J., Naimuddin, M., Biyani, M., Sasaki, T., Machida, M., Kubo, T., Funatsu, T., Husimi, Y., and Nemoto, N. (2009). cDNA display: a novel screening method for functional disulfide-rich peptides by solid-phase synthesis and stabilization of mRNA-protein fusions. Nucleic Acids Res. 37, e108.

23. Ruoslahti, E. (2004). Vascular zip codes in angiogenesis and metastasis. Biochem. Soc. Trans. 32, 397–402.

24. Bratkovic, T. (2010). Progress in phage display: evolution of the technique and its application. Cell. Mol. Life Sci. 67, 749–767.

25. Sheehan, J., and Marasco, W.A. (2015). Phage and yeast display. Microbiol. Spectr. 3, AID-0028-2014.

26. Jones, J.T., Akita, R.W., and Sliwkowski, M.X. (1999). Binding specificities and affinities of egf domains for ErbB receptors. FEBS Lett 447, 227–231.

27. Wright, A.V., Sternberg, S.H., Taylor, D.W., Staahl, B.T., Bardales, J.A., Kornfeld, J.E., and Doudna, J.A. (2015). Rational design of a split-Cas9 enzyme complex. Proc. Natl. Acad. Sci. U. S. A. 112, 2984–2989.

28. Barber, K.W., Shrock, E., and Elledge, S.J. (2021). CRISPR-based peptide library display and programmable microarray self-assembly for rapid quantitative protein binding assays. Mol. Cell 81, 3650–3658.e5.

29. Barber, K.W., Shrock, E., and Elledge, S.J. (2022). CasPlay provides a gRNA-barcoded CRISPR-based display platform for antibody repertoire profiling. Cell Rep. Methods 2, 100318.

30. Tycko, J., Barrera, L.A., Huston, N.C., Friedland, A.E., Wu, X., Gootenberg, J.S., Abudayyeh, O.O., Myer, V.E., Wilson, C.J., and Hsu, P.D. (2018). Pairwise library screen systematically interrogates Staphylococcus aureus Cas9 specificity in human cells. Nat. Commun. 9, 2962.

31. Ran, F.A., Hsu, P.D., Lin, C.-Y., Gootenberg, J.S., Konermann, S., Trevino, A.E., Scott, D.A., Inoue, A., Matoba, S., Zhang, Y., et al. (2013). Double nicking by RNA-guided CRISPR Cas9 for enhanced genome editing specificity. Cell 154, 1380–1389.

32. Zalatan, J.G., Lee, M.E., Almeida, R., Gilbert, L.A., Whitehead, E.H., La Russa, M., Tsai, J.C., Weissman, J.S., Dueber, J.E., Qi, L.S., et al. (2015). Engineering complex synthetic transcriptional programs with CRISPR RNA scaffolds. Cell 160, 339–350.

33. Kocak, D.D., Josephs, E.A., Bhandarkar, V., Adkar, S.S., Kwon, J.B., and Gersbach, C.A. (2019). Increasing the specificity of CRISPR systems with engineered RNA secondary structures. Nat. Biotechnol. 37, 657–666.

34. Beckmann, N.D., Lin, W.-J., Wang, M., Cohain, A.T., Charney, A.W., Wang, P., Ma, W., Wang, Y.-C., Jiang, C., Audrain, M., et al. (2020). Multiscale causal networks identify VGF as a key regulator of Alzheimer’s disease. Nat. Commun. 11, 3942.

35. Lu, Y., Li, D., Yu, Y., Wang, Q., Li, A., Quan, Y., Xing, Y., and Alzheimer’s Disease Neuroimaging Initiative (2025). Cerebrospinal fluid VGF is associated with the onset and progression of Alzheimer’s disease. J. Alzheimers. Dis. 104, 1235–1242.

36. Anderson, C.L., Gross, A.L., Pettigrew, C., Vazquez, J.P., Moghekar, A., Oh, S., Na, C.H., Albert, M., Worley, P., Soldan, A., et al. (2025). Cognitive resilience in preclinical Alzheimer’s disease: Higher NPTX2 and VGF levels are associated with reduced cognitive decline. Neurobiol. Aging 156, 133–142.

37. Yu, L., Petyuk, V.A., Lopes, K. de P., Tasaki, S., Menon, V., Wang, Y., Schneider, J.A., De Jager, P.L., and Bennett, D.A. (2023). Associations of VGF with neuropathologies and cognitive health in older adults. Ann. Neurol. 94, 232–244.

38. Tasaki, S., Gaiteri, C., Mostafavi, S., De Jager, P.L., and Bennett, D.A. (2018). The molecular and neuropathological consequences of genetic risk for Alzheimer’s dementia. Front. Neurosci. 12, 699.

39. Shinohara, M., Tachibana, M., Kanekiyo, T., and Bu, G. (2017). Role of LRP1 in the pathogenesis of Alzheimer’s disease: evidence from clinical and preclinical studies. J. Lipid Res. 58, 1267–1281.

40. Storck, S.E., Meister, S., Nahrath, J., Meißner, J.N., Schubert, N., Di Spiezio, A., Baches, S., Vandenbroucke, R.E., Bouter, Y., Prikulis, I., et al. (2016). Endothelial LRP1 transports amyloid-β(1-42) across the blood-brain barrier. J. Clin. Invest. 126, 123–136.

41. Kanekiyo, T., Liu, C.-C., Shinohara, M., Li, J., and Bu, G. (2012). LRP1 in brain vascular smooth muscle cells mediates local clearance of Alzheimer’s amyloid-β. J. Neurosci. 32, 16458–16465.

42. Liu, C.-C., Hu, J., Zhao, N., Wang, J., Wang, N., Cirrito, J.R., Kanekiyo, T., Holtzman, D.M., and Bu, G. (2017). Astrocytic LRP1 mediates brain Aβ clearance and impacts amyloid deposition. J. Neurosci. 37, 4023–4031.

43. Tachibana, M., Holm, M.-L., Liu, C.-C., Shinohara, M., Aikawa, T., Oue, H., Yamazaki, Y., Martens, Y.A., Murray, M.E., Sullivan, P.M., et al. (2019). APOE4-mediated amyloid-β pathology depends on its neuronal receptor LRP1. J. Clin. Invest. 129, 1272–1277.

44. Chen, K., Martens, Y.A., Meneses, A., Ryu, D.H., Lu, W., Raulin, A.C., Li, F., Zhao, J., Chen, Y., Jin, Y., et al. (2022). LRP1 is a neuronal receptor for α-synuclein uptake and spread. Mol. Neurodegener. 17, 57.

45. Danis, C., Dupré, E., Bouillet, T., Denéchaud, M., Lefebvre, C., Nguyen, M., Mortelecque, J., Cantrelle, F.-X., Rain, J.-C., Hanoulle, X., et al. (2025). Inhibition of tau neuronal internalization using anti-tau single domain antibodies. Nat. Commun. 16, 3162.

46. Rauch, J.N., Luna, G., Guzman, E., Audouard, M., Challis, C., Sibih, Y.E., Leshuk, C., Hernandez, I., Wegmann, S., Hyman, B.T., et al. (2020). LRP1 is a master regulator of tau uptake and spread. Nature 580, 381–385.

47. Fuentealba, R.A., Liu, Q., Zhang, J., Kanekiyo, T., Hu, X., Lee, J.-M., LaDu, M.J., and Bu, G. (2010). Low-density lipoprotein receptor-related protein 1 (LRP1) mediates neuronal Abeta42 uptake and lysosomal trafficking. PLoS One 5, e11884.

48. Ataman, B., Boulting, G.L., Harmin, D.A., Yang, M.G., Baker-Salisbury, M., Yap, E.-L., Malik, A.N., Mei, K., Rubin, A.A., Spiegel, I., et al. (2016). Evolution of Osteocrin as an activity-regulated factor in the primate brain. Nature 539, 242–247.

49. Yap, E.-L., Pettit, N.L., Davis, C.P., Nagy, M.A., Harmin, D.A., Golden, E., Dagliyan, O., Lin, C., Rudolph, S., Sharma, N., et al. (2021). Bidirectional perisomatic inhibitory plasticity of a Fos neuronal network. Nature 590, 115–121.

50. Hong, E.J., McCord, A.E., and Greenberg, M.E. (2008). A biological function for the neuronal activity-dependent component of Bdnf transcription in the development of cortical inhibition. Neuron 60, 610–624.

51. Ceballos, E.G., Farahani, A., Liu, Z.-Q., Milisav, F., Hansen, J.Y., Dagher, A., and Misic, B. (2026). Organization of neuropeptide systems in the human brain. Nat. Neurosci. 29, 1212–1224.

52. Watanabe, T., Shintani, A., Nakata, M., Shing, Y., Folkman, J., Igarashi, K., and Sasada, R. (1994). Recombinant human betacellulin. Molecular structure, biological activities, and receptor interaction. J. Biol. Chem. 269, 9966–9973.

53. Riese, D.J., 2nd, Bermingham, Y., van Raaij, T.M., Buckley, S., Plowman, G.D., and Stern, D.F. (1996). Betacellulin activates the epidermal growth factor receptor and erbB-4, and induces cellular response patterns distinct from those stimulated by epidermal growth factor or neuregulin-beta. Oncogene 12, 345–353.

54. Fitzpatrick, V.D., Pisacane, P.I., Vandlen, R.L., and Sliwkowski, M.X. (1998). Formation of a high affinity heregulin binding site using the soluble extracellular domains of ErbB2 with ErbB3 or ErbB4. FEBS Lett. 431, 102–106.

55. Los, G.V., Encell, L.P., McDougall, M.G., Hartzell, D.D., Karassina, N., Zimprich, C., Wood, M.G., Learish, R., Ohana, R.F., Urh, M., et al. (2008). HaloTag: a novel protein labeling technology for cell imaging and protein analysis. ACS Chem. Biol. 3, 373–382.

56. Kornblum, H.I., Zurcher, S.D., Werb, Z., Derynck, R., and Seroogy, K.B. (1999). Multiple trophic actions of heparin-binding epidermal growth factor (HB-EGF) in the central nervous system. Eur. J. Neurosci. 11, 3236–3246.

57. Gómez-Gaviro, M.V., Scott, C.E., Sesay, A.K., Matheu, A., Booth, S., Galichet, C., and Lovell-Badge, R. (2012). Betacellulin promotes cell proliferation in the neural stem cell niche and stimulates neurogenesis. Proc. Natl. Acad. Sci. U. S. A. 109, 1317–1322.

58. White, R.E., Rao, M., Gensel, J.C., McTigue, D.M., Kaspar, B.K., and Jakeman, L.B. (2011). Transforming growth factor α transforms astrocytes to a growth-supportive phenotype after spinal cord injury. J. Neurosci. 31, 15173–15187.

59. Sharma, N., Pollina, E.A., Nagy, M.A., Yap, E.-L., DiBiase, F.A., Hrvatin, S., Hu, L., Lin, C., and Greenberg, M.E. (2019). ARNT2 tunes activity-dependent gene expression through NCoR2-mediated repression and NPAS4-mediated activation. Neuron 102, 390–406.e9.

60. Cao, L., Goreshnik, I., Coventry, B., Case, J.B., Miller, L., Kozodoy, L., Chen, R.E., Carter, L., Walls, A.C., Park, Y.-J., et al. (2020). De novo design of picomolar SARS-CoV-2 miniprotein inhibitors. Science 370, 426–431.

61. Replogle, J.M., Norman, T.M., Xu, A., Hussmann, J.A., Chen, J., Cogan, J.Z., Meer, E.J., Terry, J.M., Riordan, D.P., Srinivas, N., et al. (2020). Combinatorial single-cell CRISPR screens by direct guide RNA capture and targeted sequencing. Nat. Biotechnol., 1–8.

62. Sahtoe, D.D., Coscia, A., Mustafaoglu, N., Miller, L.M., Olal, D., Vulovic, I., Yu, T.-Y., Goreshnik, I., Lin, Y.-R., Clark, L., et al. (2021). Transferrin receptor targeting by de novo sheet extension. Proc. Natl. Acad. Sci. U. S. A. 118, e2021569118.

63. Sjöström, D.J., Mohlin, C., Ambrosetti, E., Garforth, S.J., Teixeira, A.I., and Bjelic, S. (2022). Motif-driven protein binder design towards transferrin receptor helical domain. FEBS J. 289, 2935–2947.

64. Huang, B., Coventry, B., Borowska, M.T., Arhontoulis, D.C., Exposit, M., Abedi, M., Jude, K.M., Halabiya, S.F., Allen, A., Cordray, C., et al. (2024). De novo design of miniprotein antagonists of cytokine storm inducers. Nat. Commun. 15, 7064.

65. Alder, J., Thakker-Varia, S., Bangasser, D.A., Kuroiwa, M., Plummer, M.R., Shors, T.J., and Black, I.B. (2003). Brain-derived neurotrophic factor-induced gene expression reveals novel actions of VGF in hippocampal synaptic plasticity. J. Neurosci. 23, 10800–10808.

66. Hunsberger, J.G., Newton, S.S., Bennett, A.H., Duman, C.H., Russell, D.S., Salton, S.R., and Duman, R.S. (2007). Antidepressant actions of the exercise-regulated gene VGF. Nat. Med. 13, 1476–1482.

67. Salton, S.R., Ferri, G.L., Hahm, S., Snyder, S.E., Wilson, A.J., Possenti, R., and Levi, A. (2000). VGF: a novel role for this neuronal and neuroendocrine polypeptide in the regulation of energy balance. Front. Neuroendocrinol. 21, 199–219.

68. Gabitto, M.I., Travaglini, K.J., Rachleff, V.M., Kaplan, E.S., Long, B., Ariza, J., Ding, Y., Mahoney, J.T., Dee, N., Goldy, J., et al. (2024). Integrated multimodal cell atlas of Alzheimer’s disease. Nat. Neurosci. 27, 2366–2383.

69. Mathys, H., Peng, Z., Boix, C.A., Victor, M.B., Leary, N., Babu, S., Abdelhady, G., Jiang, X., Ng, A.P., Ghafari, K., et al. (2023). Single-cell atlas reveals correlates of high cognitive function, dementia, and resilience to Alzheimer’s disease pathology. Cell 186, 4365–4385.e27.

70. Quinn, J.P., Kandigian, S.E., Trombetta, B.A., Arnold, S.E., and Carlyle, B.C. (2021). VGF as a biomarker and therapeutic target in neurodegenerative and psychiatric diseases. Brain Commun. 3, fcab261.

71. Fulcher, J.M., Ives, A.N., Tasaki, S., Kelly, S.S., Williams, S.M., Fillmore, T.L., Zhou, M., Moore, R.J., Qian, W.-J., Paša-Tolić, L., et al. (2025). Discovery of proteoforms associated with Alzheimer’s disease through quantitative top-down proteomics. Mol. Cell. Proteomics 24, 100983.

72. Carrette, O., Demalte, I., Scherl, A., Yalkinoglu, O., Corthals, G., Burkhard, P., Hochstrasser, D.F., and Sanchez, J.-C. (2003). A panel of cerebrospinal fluid potential biomarkers for the diagnosis of Alzheimer’s disease. Proteomics 3, 1486–1494.

73. Llano, D.A., Devanarayan, P., Devanarayan, V., and Alzheimer’s Disease Neuroimaging Initiative (ADNI) (2019). VGF in cerebrospinal fluid combined with conventional biomarkers enhances prediction of conversion from MCI to AD. Alzheimer Dis. Assoc. Disord. 33, 307–314.

74. Barba, L., Bellomo, G., Oeckl, P., Chiasserini, D., Gaetani, L., Torrigiani, E.G., Paoletti, F.P., Steinacker, P., Abu-Rumeileh, S., Parnetti, L., et al. (2024). CSF neurosecretory proteins VGF and neuroserpin in patients with Alzheimer’s and Lewy body diseases. J. Neurol. Sci. 462, 123059.

75. Wingo, A.P., Dammer, E.B., Breen, M.S., Logsdon, B.A., Duong, D.M., Troncosco, J.C., Thambisetty, M., Beach, T.G., Serrano, G.E., Reiman, E.M., et al. (2019). Large-scale proteomic analysis of human brain identifies proteins associated with cognitive trajectory in advanced age. Nat. Commun. 10, 1619.

76. Lin, W.-J., Jiang, C., Sadahiro, M., Bozdagi, O., Vulchanova, L., Alberini, C.M., and Salton, S.R. (2015). VGF and its C-terminal peptide TLQP-62 regulate memory formation in hippocampus via a BDNF-TrkB-dependent mechanism. J. Neurosci. 35, 10343–10356.

77. Brancia, C., Noli, B., Boido, M., Boi, A., Puddu, R., Borghero, G., Marrosu, F., Bongioanni, P., Orrù, S., Manconi, B., et al. (2016). VGF protein and its C-terminal derived peptides in Amyotrophic Lateral Sclerosis: Human and animal model studies. PLoS One 11, e0164689.

78. van Steenoven, I., Noli, B., Cocco, C., Ferri, G.-L., Oeckl, P., Otto, M., Koel-Simmelink, M.J.A., Bridel, C., van der Flier, W.M., Lemstra, A.W., et al. (2019). VGF peptides in cerebrospinal fluid of patients with dementia with Lewy bodies. Int. J. Mol. Sci. 20, E4674.

79. Hendrickson, R.C., Lee, A.Y.H., Song, Q., Liaw, A., Wiener, M., Paweletz, C.P., Seeburger, J.L., Li, J., Meng, F., Deyanova, E.G., et al. (2015). High resolution discovery proteomics reveals candidate disease progression markers of Alzheimer’s disease in human cerebrospinal fluid. PLoS One 10, e0135365.

80. Hsieh, Y.-C., Negri, J., He, A., Pearse, R.V., 2nd, Liu, L., Duong, D.M., Chibnik, L.B., Bennett, D.A., Seyfried, N.T., and Young-Pearse, T.L. (2022). Elevated ganglioside GM2 activator (GM2A) in human brain tissue reduces neurite integrity and spontaneous neuronal activity. Mol. Neurodegener. 17, 61.

81. Branciamore, S., Gogoshin, G., Rodin, A.S., and Myers, A.J. (2024). Changes in expression of VGF, SPECC1L, HLA-DRA and RANBP3L act with APOE E4 to alter risk for late onset Alzheimer’s disease. Sci. Rep. 14, 14954.

82. Seifar, F., Fox, E.J., Shantaraman, A., Liu, Y., Dammer, E.B., Modeste, E., Duong, D.M., Yin, L., Trautwig, A.N., Guo, Q., et al. (2024). Large-scale deep proteomic analysis in Alzheimer’s disease brain regions across race and ethnicity. Alzheimers. Dement. 20, 8878–8897.

83. Trani, E., Ciotti, T., Rinaldi, A.M., Canu, N., Ferri, G.L., Levi, A., and Possenti, R. (1995). Tissue-specific processing of the neuroendocrine protein VGF. J. Neurochem. 65, 2441–2449.

84. Lin, W.-J., Zhao, Y., Li, Z., Zheng, S., Zou, J.-L., Warren, N.A., Bali, P., Wu, J., Xing, M., Jiang, C., et al. (2021). An increase in VGF expression through a rapid, transcription-independent, autofeedback mechanism improves cognitive function. Transl. Psychiatry 11, 383.

85. Ferri, G.-L., Noli, B., Brancia, C., D’Amato, F., and Cocco, C. (2011). VGF: an inducible gene product, precursor of a diverse array of neuro-endocrine peptides and tissue-specific disease biomarkers. J. Chem. Neuroanat. 42, 249–261.

86. Trani, E., Giorgi, A., Canu, N., Amadoro, G., Rinaldi, A.M., Halban, P.A., Ferri, G.L., Possenti, R., Schininà, M.E., and Levi, A. (2002). Isolation and characterization of VGF peptides in rat brain. Role of PC1/3 and PC2 in the maturation of VGF precursor. J. Neurochem. 81, 565–574.

87. Manai, A.L., Noli, B., Anjum, A., Manca, E., Casu, M.A., Pardon, M.-C., and Cocco, C. (2026). Effect of α-synuclein Overexpression on NAPP-129 and TLQP-62 in rat brain and plasma. Med. Sci. (Basel) 14, 195.

88. Siletti, K., Hodge, R., Mossi Albiach, A., Lee, K.W., Ding, S.-L., Hu, L., Lönnerberg, P., Bakken, T., Casper, T., Clark, M., et al. (2023). Transcriptomic diversity of cell types across the adult human brain. Science 382, eadd7046.

89. Herz, J., and Strickland, D.K. (2001). LRP: a multifunctional scavenger and signaling receptor. J. Clin. Invest. 108, 779–784.

90. Kanekiyo, T., Cirrito, J.R., Liu, C.-C., Shinohara, M., Li, J., Schuler, D.R., Shinohara, M., Holtzman, D.M., and Bu, G. (2013). Neuronal clearance of amyloid-β by endocytic receptor LRP1. J. Neurosci. 33, 19276–19283.

91. Liu, Q., Trotter, J., Zhang, J., Peters, M.M., Cheng, H., Bao, J., Han, X., Weeber, E.J., and Bu, G. (2010). Neuronal LRP1 knockout in adult mice leads to impaired brain lipid metabolism and progressive, age-dependent synapse loss and neurodegeneration. J. Neurosci. 30, 17068–17078.

92. Yamamoto, K., Scilabra, S.D., Bonelli, S., Jensen, A., Scavenius, C., Enghild, J.J., and Strickland, D.K. (2024). Novel insights into the multifaceted and tissue-specific roles of the endocytic receptor LRP1. J. Biol. Chem. 300, 107521.

93. Bu, G., Geuze, H.J., Strous, G.J., and Schwartz, A.L. (1995). 39 kDa receptor-associated protein is an ER resident protein and molecular chaperone for LDL receptor-related protein. EMBO J. 14, 2269–2280.

94. Herz, J., Goldstein, J.L., Strickland, D.K., Ho, Y.K., and Brown, M.S. (1991). 39-kDa protein modulates binding of ligands to low density lipoprotein receptor-related protein/alpha 2-macroglobulin receptor. J. Biol. Chem. 266, 21232–21238.

95. Cooper, J.M., Lathuiliere, A., Migliorini, M., Arai, A.L., Wani, M.M., Dujardin, S., Muratoglu, S.C., Hyman, B.T., and Strickland, D.K. (2021). Regulation of tau internalization, degradation, and seeding by LRP1 reveals multiple pathways for tau catabolism. J. Biol. Chem. 296, 100715.

96. Fisher, C., Beglova, N., and Blacklow, S.C. (2006). Structure of an LDLR-RAP complex reveals a general mode for ligand recognition by lipoprotein receptors. Mol. Cell 22, 277–283.

97. Andersen, O.M., Dagil, R., and Kragelund, B.B. (2013). New horizons for lipoprotein receptors: communication by β-propellers. J. Lipid Res. 54, 2763–2774.

98. Bushell, K.M., Söllner, C., Schuster-Boeckler, B., Bateman, A., and Wright, G.J. (2008). Large-scale screening for novel low-affinity extracellular protein interactions. Genome Res. 18, 622–630.

99. Shilts, J., Severin, Y., Galaway, F., Müller-Sienerth, N., Chong, Z.-S., Pritchard, S., Teichmann, S., Vento-Tormo, R., Snijder, B., and Wright, G.J. (2022). A physical wiring diagram for the human immune system. Nature 608, 397–404.

100. Lin, H., Lee, E., Hestir, K., Leo, C., Huang, M., Bosch, E., Halenbeck, R., Wu, G., Zhou, A., Behrens, D., et al. (2008). Discovery of a cytokine and its receptor by functional screening of the extracellular proteome. Science 320, 807–811.

101. LeBlanc, M.E., Wang, W., Chen, X., Caberoy, N.B., Guo, F., Shen, C., Ji, Y., Tian, H., Wang, H., Chen, R., et al. (2017). Secretogranin III as a disease-associated ligand for antiangiogenic therapy of diabetic retinopathy. J. Exp. Med. 214, 1029–1047.

102. LeBlanc, M.E., Wang, W., Caberoy, N.B., Chen, X., Guo, F., Alvarado, G., Shen, C., Wang, F., Wang, H., Chen, R., et al. (2015). Hepatoma-derived growth factor-related protein-3 is a novel angiogenic factor. PLoS One 10, e0127904.

103. Starr, T.N., Greaney, A.J., Hilton, S.K., Ellis, D., Crawford, K.H.D., Dingens, A.S., Navarro, M.J., Bowen, J.E., Tortorici, M.A., Walls, A.C., et al. (2020). Deep mutational scanning of SARS-CoV-2 receptor binding domain reveals constraints on folding and ACE2 binding. Cell 182, 1295–1310.e20.

104. Fowler, D.M., and Fields, S. (2014). Deep mutational scanning: a new style of protein science. Nat. Methods 11, 801–807.

105. Lin, A., Spees, K., Valbuena, R., Wirbel, J., Natarajan, A., Enright, N., Bhatt, A.S., and Bassik, M.C. (2025). A peptide display system identifies a potent mutant β-melanocyte-stimulating hormone agonist of melanocortin-4 receptor. Cell Genom. 5, 100988.

106. Muratspahić, E., Feldman, D., Kim, D.E., Qu, X., Bratovianu, A.-M., Rivera-Sánchez, P., Voss, J.H., Hertz, E.P.T., Jeppesen, M., Dimitri, F., et al. (2026). De novo design of miniproteins targeting GPCRs. Nature. 10.1038/s41586-026-10656-8.

107. Ozcan, F., Klein, P., Lemmon, M.A., Lax, I., and Schlessinger, J. (2006). On the nature of low- and high-affinity EGF receptors on living cells. Proc. Natl. Acad. Sci. U. S. A. 103, 5735–5740.

108. Alvarado, D., Klein, D.E., and Lemmon, M.A. (2010). Structural basis for negative cooperativity in growth factor binding to an EGF receptor. Cell 142, 568–579.

109. Sahu, B.S., Nguyen, M.E., Rodriguez, P., Pallais, J.P., Ghosh, V., Razzoli, M., Sham, Y.Y., Salton, S.R., and Bartolomucci, A. (2021). The molecular identity of the TLQP-21 peptide receptor. Cell. Mol. Life Sci. 78, 7133–7144.

110. El Gaamouch, F., Audrain, M., Lin, W.-J., Beckmann, N., Jiang, C., Hariharan, S., Heeger, P.S., Schadt, E.E., Gandy, S., Ehrlich, M.E., et al. (2020). VGF-derived peptide TLQP-21 modulates microglial function through C3aR1 signaling pathways and reduces neuropathology in 5xFAD mice. Mol. Neurodegener. 15, 4.

111. Li, X.X., Lee, J.D., Lee, H.S., Clark, R.J., and Woodruff, T.M. (2023). TLQP-21 is a low potency partial C3aR activator on human primary macrophages. Front. Immunol. 14, 1086673.

112. Hannedouche, S., Beck, V., Leighton-Davies, J., Beibel, M., Roma, G., Oakeley, E.J., Lannoy, V., Bernard, J., Hamon, J., Barbieri, S., et al. (2013). Identification of the C3a receptor (C3AR1) as the target of the VGF-derived pep-tide TLQP-21 in rodent cells. J. Biol. Chem. 288, 27434–27443.

113. Akhter, M. (2020). A comparative review on TLQP-21 receptors: rodent versus human. J. Adv. Biotechnol. Exp. Ther. 3, 09.

114. Goto, S., Tsutsumi, A., Lee, Y., Hosojima, M., Kabasawa, H., Komochi, K., Nagatoishi, S., Takemoto, K., Tsumoto, K., Nishizawa, T., et al. (2024). Cryo-EM structures elucidate the multiligand receptor nature of megalin. Proc. Natl. Acad. Sci. U. S. A. 121, e2318859121.

115. Ramanadane, K., Di Ianni, A., Graziadei, A., Tosatto, L., Miele, F., and Coscia, F. (2026). Integrative structural analysis of the human LRP2-LRPAP1 complex reveals multiple regulatory sites. Commun. Biol. 9. 10.1038/s42003-026-09996-y.

116. Holdsworth, G., Slocombe, P., Doyle, C., Sweeney, B., Veverka, V., Le Riche, K., Franklin, R.J., Compson, J., Brookings, D., Turner, J., et al. (2012). Characterization of the interaction of sclerostin with the low density lipoprotein receptor-related protein (LRP) family of Wnt co-receptors. J. Biol. Chem. 287, 26464–26477.

117. Ahn, V.E., Chu, M.L.-H., Choi, H.-J., Tran, D., Abo, A., and Weis, W.I. (2011). Structural basis of Wnt signaling inhibition by Dickkopf binding to LRP5/6. Dev. Cell 21, 862–873.

118. Bourhis, E., Wang, W., Tam, C., Hwang, J., Zhang, Y., Spittler, D., Huang, O.W., Gong, Y., Estevez, A., Zilberleyb, I., et al. (2011). Wnt antagonists bind through a short peptide to the first β-propeller domain of LRP5/6. Structure 19, 1433–1442.

119. Cheng, Z., Biechele, T., Wei, Z., Morrone, S., Moon, R.T., Wang, L., and Xu, W. (2011). Crystal structures of the extracellular domain of LRP6 and its complex with DKK1. Nat. Struct. Mol. Biol. 18, 1204–1210.

120. Beenken, A., Cerutti, G., Brasch, J., Guo, Y., Sheng, Z., Erdjument-Bromage, H., Aziz, Z., Robbins-Juarez, S.Y., Chavez, E.Y., Ahlsen, G., et al. (2023). Structures of LRP2 reveal a molecular machine for endocytosis. Cell 186, 821–836.e13.

121. Tuveri, G.M., Basile, M., Acosta Gutiérrez, S., Kausas, M., Pujals, S., Tian, X., Franzese, G., Ruiz Pérez, L., and Battaglia, G. (2026). A computational analysis of the glycoprotein lipoprotein receptor-related protein 1 structure and the role of glycans as quaternary glue. Bioinformatics 42. 10.1093/bioinformatics/btag357.

122. Bozdagi, O., Rich, E., Tronel, S., Sadahiro, M., Patterson, K., Shapiro, M.L., Alberini, C.M., Huntley, G.W., and Salton, S.R.J. (2008). The neurotrophin-inducible gene Vgf regulates hippocampal function and behavior through a brain-derived neurotrophic factor-dependent mechanism. J. Neurosci. 28, 9857–9869.

123. May, P., Rohlmann, A., Bock, H.H., Zurhove, K., Marth, J.D., Schomburg, E.D., Noebels, J.L., Beffert, U., Sweatt, J.D., Weeber, E.J., et al. (2004). Neuronal LRP1 functionally associates with postsynaptic proteins and is required for normal motor function in mice. Mol. Cell. Biol. 24, 8872–8883.

124. Nakajima, C., Kulik, A., Frotscher, M., Herz, J., Schäfer, M., Bock, H.H., and May, P. (2013). Low density lipoprotein receptor-related protein 1 (LRP1) modulates N-methyl-D-aspartate (NMDA) receptor-dependent intracellular signaling and NMDA-induced regulation of postsynaptic protein complexes. J. Biol. Chem. 288, 21909–21923.

125. Hoffmann, M.D., Gallant, J.P., LeBeau, A.M., and Schmidt, D. (2024). Unlocking precision gene therapy: harnessing AAV tropism with nanobody swapping at capsid hotspots. NAR Mol Med 1, ugae008.

126. An, M., Raguram, A., Du, S.W., Banskota, S., Davis, J.R., Newby, G.A., Chen, P.Z., Palczewski, K., and Liu, D.R. (2024). Engineered virus-like particles for transient delivery of prime editor ribonucleoprotein complexes in vivo. Nat. Biotechnol. 42, 1526–1537.

127. Portell, A., Ford, K.M., Suhardjo, A., Rainaldi, J., Bublik, M.N., Sanghvi, M., Kumar, A., Wing, M.K., Palmer, N.D., Le, D.A., et al. (2022). Reprogramming adeno-associated virus tropism via displayed peptides tiling receptor-ligands. bioRxiv. 10.1101/2022.09.26.509383.

128. Till, N.A., Ramanathan, M., and Bertozzi, C.R. (2025). Induced proximity at the cell surface. Nat. Biotechnol. 43, 702–711.

129. Teng, F., Liu, J., Cui, T., Tan, X., Liu, K., Hou, Z., Zhou, L., Xie, Y., Li, R., Li, D., et al. (2026). Efficient amyloid-β degradation in Alzheimer’s disease using SPYTACs. Cell 189, 1923–1941.e26.

130. Pizzo, M.E., Plowey, E.D., Khoury, N., Kwan, W., Abettan, J., DeVos, S.L., Discenza, C.B., Earr, T., Joy, D., Lye-Barthel, M., et al. (2025). Transferrin receptor-targeted anti-amyloid antibody enhances brain delivery and mitigates ARIA. Science 389, eads3204.

131. Muenzer, J., Burton, B.K., Harmatz, P., Rajan, D.S., Jones, S.A., van den Hout, J.M.P., Mitchell, J.J., Bhalla, A., Engmann, N.J., Zubizarreta, I., et al. (2026). An intravenous brain-penetrant enzyme therapy for mucopolysaccharidosis II. N. Engl. J. Med. 394, 39–50.

132. Keire, D.A., Bowers, C.W., Solomon, T.E., and Reeve, J.R., Jr (2002). Structure and receptor binding of PYY analogs. Peptides 23, 305–321.

133. Watkins, H.A., Rathbone, D.L., Barwell, J., Hay, D.L., and Poyner, D.R. (2013). Structure-activity relationships for α-calcitonin gene-related peptide. Br. J. Pharmacol. 170, 1308–1322.

134. Feiner, R.C., Pennè, I., Müller, B., and Müller, K.M. (2019). EGF-mCherry fusion protein expressed in E. coli shows product heterogeneity but a high biological activity. Biochemistry 58, 1043–1047.

135. Lobstein, J., Emrich, C.A., Jeans, C., Faulkner, M., Riggs, P., and Berkmen, M. (2012). SHuffle, a novel Escherichia coli protein expression strain capable of correctly folding disulfide bonded proteins in its cytoplasm. Microb. Cell Fact. 11, 56.

136. Shilts, J., and Wright, G.J. (2024). Mapping the human cell surface interactome: A key to decode cell-to-cell communication. Annu. Rev. Biomed. Data Sci. 7, 155–177.

137. Sanderson, M.P., Erickson, S.N., Gough, P.J., Garton, K.J., Wille, P.T., Raines, E.W., Dunbar, A.J., and Dempsey, P.J. (2005). ADAM10 mediates ectodomain shedding of the betacellulin precursor activated by p-aminophenylmercuric acetate and extracellular calcium influx. J. Biol. Chem. 280, 1826–1837.

138. Soudy, R., Etayash, H., Bahadorani, K., Lavasanifar, A., and Kaur, K. (2017). Breast cancer targeting peptide binds keratin 1: A new molecular marker for targeted drug delivery to breast cancer. Mol. Pharm. 14, 593–604.

139. Zhang, J., Spring, H., and Schwab, M. (2001). Neuroblastoma tumor cell-binding peptides identified through random peptide phage display. Cancer Lett. 171, 153–164.

140. Bartolomucci, A., Possenti, R., Mahata, S.K., Fischer-Colbrie, R., Loh, Y.P., and Salton, S.R.J. (2011). The extended granin family: structure, function, and biomedical implications. Endocr. Rev. 32, 755–797.

141. Lalazar, A., Weisgraber, K.H., Rall, S.C., Jr, Giladi, H., Innerarity, T.L., Levanon, A.Z., Boyles, J.K., Amit, B., Gorecki, M., and Mahley, R.W. (1988). Site-specific mutagenesis of human apolipoprotein E. Receptor binding activity of variants with single amino acid substitutions. J. Biol. Chem. 263, 3542–3545.

142. Deane, R., Wu, Z., Sagare, A., Davis, J., Du Yan, S., Hamm, K., Xu, F., Parisi, M., LaRue, B., Hu, H.W., et al. (2004). LRP/amyloid beta-peptide interaction mediates differential brain efflux of Abeta isoforms. Neuron 43, 333–344.

143. Altenhoff, A.M., Train, C.-M., Gilbert, K.J., Mediratta, I., Mendes de Farias, T., Moi, D., Nevers, Y., Radoykova, H.-S., Rossier, V., Warwick Vesztrocy, A., et al. (2021). OMA orthology in 2021: website overhaul, conserved isoforms, ancestral gene order and more. Nucleic Acids Res. 49, D373–D379.

144. Hintze, J., Topaktas, A.B., Madsen, T.D., Jebari-Benslaiman, S., Claridge, B.H., D’Andrea, S., de Haan, N., Hansen, L.H., Baars, R., Quittot, N., et al. (2026). The ligand preference of LRP1 is regulated by O-glycans. Sci. Adv. 12, eadx9875.

145. Zhang, Y., Pak, C., Han, Y., Ahlenius, H., Zhang, Z., Chanda, S., Marro, S., Patzke, C., Acuna, C., Covy, J., et al. (2013). Rapid single-step induction of functional neurons from human pluripotent stem cells. Neuron 78, 785–798.

146. Lagomarsino, V.N., Pearse, R.V., 2nd, Liu, L., Hsieh, Y.-C., Fernandez, M.A., Vinton, E.A., Paull, D., Felsky, D., Tasaki, S., Gaiteri, C., et al. (2021). Stem cell-derived neurons reflect features of protein networks, neuropathology, and cognitive outcome of their aged human donors. Neuron 109, 3402–3420.e9.

147. Benoit, C.R., Sattler, L.B., Aylward, A.J., Pembridge, O., Kim, B., Muratore, C.R., Liao, M., He, A., Ashour, N., Fancher, S.B., et al. (2025). POU3F2 regulates canonical Wnt signalling via SOX13 and ADNP to expand the neural progenitor population. Brain 148, 4325–4344.

148. Conrad, T., Plumbom, I., Alcobendas, M., Vidal, R., and Sauer, S. (2020). Maximizing transcription of nucleic acids with efficient T7 promoters. Commun. Biol. 3, 439.

149. Rouet, R., Thuma, B.A., Roy, M.D., Lintner, N.G., Rubitski, D.M., Finley, J.E., Wisniewska, H.M., Mendonsa, R., Hirsh, A., de Oñate, L., et al. (2018). Receptor-mediated delivery of CRISPR-Cas9 endonuclease for cell-type-specific gene editing. J. Am. Chem. Soc. 140, 6596–6603.

150. Zuris, J.A., Thompson, D.B., Shu, Y., Guilinger, J.P., Bessen, J.L., Hu, J.H., Maeder, M.L., Joung, J.K., Chen, Z.-Y., and Liu, D.R. (2015). Cationic lipid-mediated delivery of proteins enables efficient protein-based genome editing in vitro and in vivo. Nat. Biotechnol. 33, 73–80.

151. Uhlén, M., Fagerberg, L., Hallström, B.M., Lindskog, C., Oksvold, P., Mardinoglu, A., Sivertsson, Å., Kampf, C., Sjöstedt, E., Asplund, A., et al. (2015). Proteomics. Tissue-based map of the human proteome. Science 347, 1260419.

152. Tycko, J., DelRosso, N., Hess, G.T., Aradhana, Banerjee A., Mukund, A., Van, M.V., Ego, B.K., Yao, D., Spees, K., et al. (2020). High-Throughput Discovery and Characterization of Human Transcriptional Effectors. Cell 183, 2020–2035.e16.

153. Andrieu, J., Re, F., Russo, L., and Nicotra, F. (2019). Phage-displayed pep-tides targeting specific tissues and organs. J. Drug Target. 27, 555–565.

154. Koivunen, E., Arap, W., Rajotte, D., Lahdenranta, J., and Pasqualini, R. (1999). Identification of receptor ligands with phage display peptide libraries. J. Nucl. Med. 40, 883–888.

155. Pasqualini, R., and Ruoslahti, E. (1996). Organ targeting in vivo using phage display peptide libraries. Nature 380, 364–366.

156. Tabebordbar, M., Lagerborg, K.A., Stanton, A., King, E.M., Ye, S., Tellez, L., Krunnfusz, A., Tavakoli, S., Widrick, J.J., Messemer, K.A., et al. (2021). Directed evolution of a family of AAV capsid variants enabling potent muscle-directed gene delivery across species. Cell 184, 4919–4938.e22.

157. Deverman, B.E., Pravdo, P.L., Simpson, B.P., Kumar, S.R., Chan, K.Y., Banerjee, A., Wu, W.-L., Yang, B., Huber, N., Pasca, S.P., et al. (2016). Cre-de-pendent selection yields AAV variants for widespread gene transfer to the adult brain. Nat. Biotechnol. 34, 204–209.

158. Usmani, S.S., Bedi, G., Samuel, J.S., Singh, S., Kalra, S., Kumar, P., Ahuja, A.A., Sharma, M., Gautam, A., and Raghava, G.P.S. (2017). THPdb: Database of FDA-approved peptide and protein therapeutics. PLoS One 12, e0181748.

159. Yu, B., Shi, Q., Belk, J.A., Yost, K.E., Parker, K.R., Li, R., Liu, B.B., Huang, H., Lingwood, D., Greenleaf, W.J., et al. (2022). Engineered cell entry links receptor biology with single-cell genomics. Cell 185, 4904–4920.e22.

160. Wilton, E.E., Opyr, M.P., Kailasam, S., Kothe, R.F., and Wieden, H.-J. (2018). SdAb-DB: The Single Domain Antibody Database. ACS Synth. Biol. 7, 2480–2484.

161. Bennett, N.R., Coventry, B., Goreshnik, I., Huang, B., Allen, A., Vafeados, D., Peng, Y.P., Dauparas, J., Baek, M., Stewart, L., et al. (2023). Improving de novo protein binder design with deep learning. Nat. Commun. 14, 2625.

162. Watson, J.L., Juergens, D., Bennett, N.R., Trippe, B.L., Yim, J., Eisenach, H.E., Ahern, W., Borst, A.J., Ragotte, R.J., Milles, L.F., et al. (2023). De novo design of protein structure and function with RFdiffusion. Nature 620, 1089–1100.

163. Gray, V.E., Hause, R.J., and Fowler, D.M. (2017). Analysis of large-scale Mutagenesis data to assess the impact of single amino acid substitutions. Genetics 207, 53–61.

164. Duffy, E.E., Finander, B., Choi, G., Carter, A.C., Pritisanac, I., Alam, A., Luria, V., Karger, A., Phu, W., Sherman, M.A., et al. (2022). Developmental dynamics of RNA translation in the human brain. Nat. Neurosci. 25, 1353–1365.

165. Teufel, F., Almagro Armenteros, J.J., Johansen, A.R., Gíslason, M.H., Pihl, S.I., Tsirigos, K.D., Winther, O., Brunak, S., von Heijne, G., and Nielsen, H. (2022). SignalP 6.0 predicts all five types of signal peptides using protein language models. Nat. Biotechnol. 40, 1023–1025.

166. Zulkower, V., and Rosser, S. (2020). DNA Chisel, a versatile sequence optimizer. Bioinformatics 36, 4508–4509.

167. Jumper, J., Evans, R., Pritzel, A., Green, T., Figurnov, M., Ronneberger, O., Tunyasuvunakool, K., Bates, R., Žídek, A., Potapenko, A., et al. (2021). Highly accurate protein structure prediction with AlphaFold. Nature 596, 583–589.

168. Dauparas, J., Anishchenko, I., Bennett, N., Bai, H., Ragotte, R.J., Milles, L.F., Wicky, B.I.M., Courbet, A., de Haas, R.J., Bethel, N., et al. (2022). Robust deep learning-based protein sequence design using ProteinMPNN. Science 378, 49–56.

169. Agrawal, S., Padmaswari, M.H., Stokes, A.L., Maxenberger, D., Reese, M., Khalil, A., and Nelson, C.E. (2024). Optimizing recombinant Cas9 expression: Insights from E. coli BL21(DE3) strains for enhanced protein purification and genome editing. Biomedicines 12, 1226.

170. Tomoiaga, D., Bubnell, J., Herndon, L., and Feinstein, P. (2022). High rates of plasmid cotransformation in E. coli overturn the clonality myth and reveal colony development. Sci. Rep. 12, 11515.

171. Filges, S., Mouhanna, P., and Ståhlberg, A. (2021). Digital quantification of chemical oligonucleotide synthesis errors. Clin. Chem. 67, 1384–1394.

172. Enroth, C.H., Fehler, A.O., Poulsen, L.D., and Vinther, J. (2019). Excess primer degradation by Exo I improves the preparation of 3’ cDNA ligation-based sequencing libraries. Biotechniques 67, 110–116.

173. Langmead, B. (2010). Aligning short sequencing reads with Bowtie. Curr. Protoc. Bioinformatics Chapter 11, Unit 11.7.

174. Smith, T., Heger, A., and Sudbery, I. (2017). UMI-tools: modeling sequencing errors in Unique Molecular Identifiers to improve quantification accuracy. Genome Res. 27, 491–499.

175. Liu, J., Gaj, T., Wallen, M.C., and Barbas, C.F., 3rd (2015). Improved cell-penetrating zinc-finger nuclease proteins for precision genome engineering. Mol. Ther. Nucleic Acids 4, e232.

176. Grimm, J.B., Tkachuk, A.N., Xie, L., Choi, H., Mohar, B., Falco, N., Schaefer, K., Patel, R., Zheng, Q., Liu, Z., et al. (2020). A general method to optimize and functionalize red-shifted rhodamine dyes. Nat. Methods 17, 815–821.

177. Muzellec, B., Teleńczuk, M., Cabeli, V., and Andreux, M. (2023). PyDESeq2: a python package for bulk RNA-seq differential expression analysis. Bioinformatics 39, btad547.

178. Love, M.I., Huber, W., and Anders, S. (2014). Moderated estimation of fold change and dispersion for RNA-seq data with DESeq2. Genome Biol. 15, 550.

179. Zhu, A., Ibrahim, J.G., and Love, M.I. (2019). Heavy-tailed prior distributions for sequence count data: removing the noise and preserving large differences. Bioinformatics 35, 2084–2092.

180. Shevchenko, A., Wilm, M., Vorm, O., and Mann, M. (1996). Mass spectrometric sequencing of proteins silver-stained polyacrylamide gels. Anal. Chem. 68, 850–858.

181. Peng, J., and Gygi, S.P. (2001). Proteomics: the move to mixtures. J. Mass Spectrom. 36, 1083–1091.

182. Eng, J.K., McCormack, A.L., and Yates, J.R. (1994). An approach to correlate tandem mass spectral data of peptides with amino acid sequences in a protein database. J. Am. Soc. Mass Spectrom. 5, 976–989.

183. Tycko, J., Van, M.V. Aradhana, DelRosso, N., Ye, H., Yao, D., Valbuena, R., Vaughan-Jackson, A., Xu, X., Ludwig, C., et al. (2025). Development of compact transcriptional effectors using high-throughput measurements in diverse contexts. Nat. Biotechnol. 43, 1525–1538.

184. De Nardis, C., Lössl, P., van den Biggelaar, M., Madoori, P.K., Leloup, N., Mertens, K., Heck, A.J.R., and Gros, P. (2017). Recombinant expression of the full-length ectodomain of LDL receptor-related protein 1 (LRP1) unravels pH-de-pendent conformational changes and the stoichiometry of binding with receptor-associated protein (RAP). J. Biol. Chem. 292, 912–924.

185. Klein, A.M., and Macosko, E. (2017). InDrops and Drop-seq technologies for single-cell sequencing. Lab Chip 17, 2540–2541.

186. Hrvatin, S., Hochbaum, D.R., Nagy, M.A., Cicconet, M., Robertson, K., Cheadle, L., Zilionis, R., Ratner, A., Borges-Monroy, R., Klein, A.M., et al. (2018). Single-cell analysis of experience-dependent transcriptomic states in the mouse visual cortex. Nat. Neurosci. 21, 120–129.

187. CZI Cell Science Program, Abdulla, S., Aevermann, B., Assis, P., Badajoz, S., Bell, S.M., Bezzi, E., Cakir, B., Chaffer, J., Chambers, S., et al. (2025). CZ CELLxGENE Discover: a single-cell data platform for scalable exploration, analysis and modeling of aggregated data. Nucleic Acids Res. 53, D886–D900.

188. GTEx Consortium (2020). The GTEx Consortium atlas of genetic regulatory effects across human tissues. Science 369, 1318–1330.

189. Pellegrini, M., Marcotte, E.M., Thompson, M.J., Eisenberg, D., and Yeates, T.O. (1999). Assigning protein functions by comparative genome analysis: protein phylogenetic profiles. Proc. Natl. Acad. Sci. U. S. A. 96, 4285–4288.

190. Emenecker, R.J., Griffith, D., and Holehouse, A.S. (2021). Metapredict: a fast, accurate, and easy-to-use predictor of consensus disorder and structure. Biophys. J. 120, 4312–4319.

191. Kuznetsov, D., Tegenfeldt, F., Manni, M., Seppey, M., Berkeley, M., Kriventseva, E.V., and Zdobnov, E.M. (2023). OrthoDB v11: annotation of orthologs in the widest sampling of organismal diversity. Nucleic Acids Res. 51, D445–D451.

192. Katoh, K., and Standley, D.M. (2013). MAFFT multiple sequence alignment software version 7: improvements in performance and usability. Mol. Biol. Evol. 30, 772–780.

193. Huerta-Cepas, J., Serra, F., and Bork, P. (2016). ETE 3: Reconstruction, analysis, and visualization of phylogenomic data. Mol. Biol. Evol. 33, 1635–1638.

194. Kumar, S., Suleski, M., Craig, J.M., Kasprowicz, A.E., Sanderford, M., Li, M., Stecher, G., and Hedges, S.B. (2022). TimeTree 5: An expanded resource for species divergence times. Mol. Biol. Evol. 39, msac174.

195. Virtanen, P., Gommers, R., Oliphant, T.E., Haberland, M., Reddy, T., Cournapeau, D., Burovski, E., Peterson, P., Weckesser, W., Bright, J., et al. (2020). SciPy 1.0: fundamental algorithms for scientific computing in Python. Nat. Methods 17, 261–272.

196. Karczewski, K.J., Francioli, L.C., Tiao, G., Cummings, B.B., Alföldi, J., Wang, Q., Collins, R.L., Laricchia, K.M., Ganna, A., Birnbaum, D.P., et al. (2020). The mutational constraint spectrum quantified from variation in 141,456 humans. Nature 581, 434–443.

197. Chen, S., Francioli, L.C., Goodrich, J.K., Collins, R.L., Kanai, M., Wang, Q., Alföldi, J., Watts, N.A., Vittal, C., Gauthier, L.D., et al. (2024). A genomic mutational constraint map using variation in 76,156 human genomes. Nature 625, 92–100.

198. Samocha, K.E., Robinson, E.B., Sanders, S.J., Stevens, C., Sabo, A., McGrath, L.M., Kosmicki, J.A., Rehnström, K., Mallick, S., Kirby, A., et al. (2014). A framework for the interpretation of de novo mutation in human disease. Nat. Genet. 46, 944–950.

199. Ben Chorin, A., Masrati, G., Kessel, A., Narunsky, A., Sprinzak, J., Lahav, S., Ashkenazy, H., and Ben-Tal, N. (2020). ConSurf-DB: An accessible repository for the evolutionary conservation patterns of the majority of PDB proteins. Protein Sci. 29, 258–267.

200. Cheng, J., Novati, G., Pan, J., Bycroft, C., Žemgulytė, A., Applebaum, T., Pritzel, A., Wong, L.H., Zielinski, M., Sargeant, T., et al. (2023). Accurate proteome-wide missense variant effect prediction with AlphaMissense. Science 381, eadg7492.

201. Trenker, R., Diwanji, D., Bingham, T., Verba, K.A., and Jura, N. (2024). Structural dynamics of the active HER4 and HER2/HER4 complexes is finely tuned by different growth factors and glycosylation. Elife 12. 10.7554/eLife.92873.

202. Abramson, J., Adler, J., Dunger, J., Evans, R., Green, T., Pritzel, A., Ronneberger, O., Willmore, L., Ballard, A.J., Bambrick, J., et al. (2024). Accurate structure prediction of biomolecular interactions with AlphaFold 3. Nature 630, 493–500.

