## Supplementary Information for "Ligand barcoding identifies LRP1 as a receptor for VGF"

**Preprint**

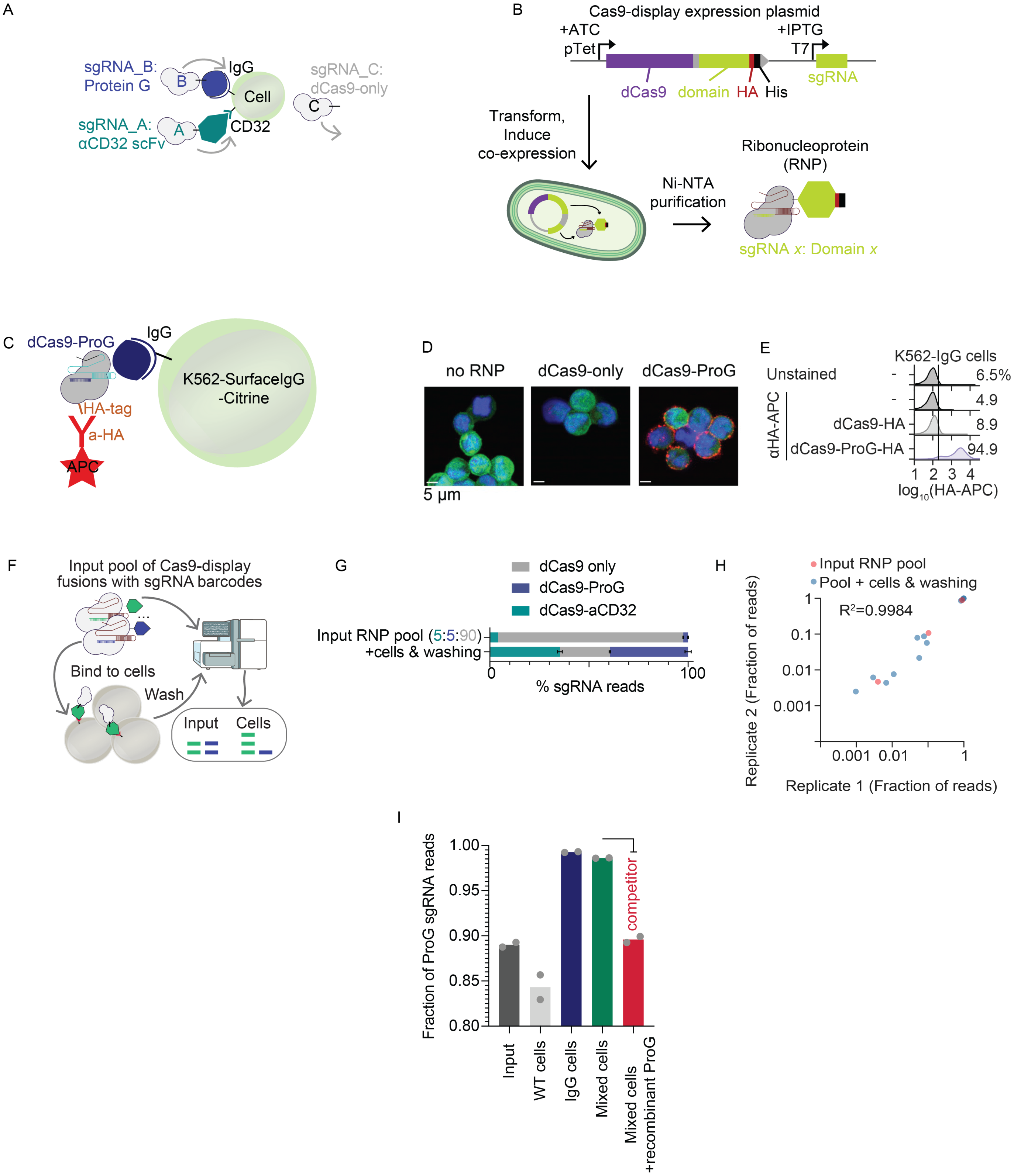

A
sgRNA_B: Protein G
B
IgG
Cell
sgRNA_C: dCas9-only
C
sgRNA_A: αCD32 scFv
A
CD32
B
Cas9-display expression plasmid
+ATC
pTet
+IPTG
T7
dCas9
domain
HA
His
sgRNA
Transform, Induce co-expression
Ni-NTA purification
Ribonucleoprotein (RNP)
sgRNA *x*: Domain *x*
C
dCas9-ProG
IgG
K562-SurfaceIgG -Citrine
HA-tag
a-HA
APC
D
no RNP
dCas9-only
dCas9-ProG
5 µm
E
K562-IgG cells
Unstained - 6.5%
αHA-APC
- 4.9
dCas9-HA 8.9
dCas9-ProG-HA 94.9
1 2 3 4
$log_{10}$(HA-APC)
F
Input pool of Cas9-display fusions with sgRNA barcodes
...
Bind to cells
Wash
Input
Cells
G
dCas9 only
dCas9-ProG
dCas9-aCD32
Input RNP pool (5:5:90)
+cells & washing
0 100
% sgRNA reads
H
Input RNP pool
Pool + cells & washing
$R^2$=0.9984
Replicate 2 (Fraction of reads)
1
0.1
0.01
0.001
0.001 0.01 1
Replicate 1 (Fraction of reads)
I
Fraction of ProG sgRNA reads
1.00
0.95
0.90
0.85
0.80
competitor
Input
WT cells
IgG cells
Mixed cells
Mixed cells +recombinant ProG

**Supplementary Figure 1. BLS enables multiplexed measurement of cell-binding proteins, Related to Figure 1 (A)** Schematic of independently barcoded dCas9 fusion RNPs displaying protein ligands and their cognate cell-surface receptors. K562-IgG-Citrine cells were engineered to express a synthetic surface IgG marker from a transgene inserted at the *AAVS1* safe-harbor locus. **(B)** Plasmid used for inducible co-expression of a dCas9 fusion protein and its associated sgRNA barcode in *E. coli*. The fusion protein contains tandem C-terminal HA and 6×His tags for antibody detection and purification, respectively. **(C)** Schematic of a ProG-displaying dCas9 RNP bound to surface IgG. The HA tag permits detection of cell-associated RNPs with an APC-conjugated anti-HA antibody. **(D)** Fluorescence microscopy of K562-IgG-Citrine cells incubated with RNPs for 1 h at 4°C, fixed, and stained with anti-HA-APC and DAPI. **(E)** Flow-cytometric measurement of K562-IgG-Citrine cells incubated with RNPs for 1 h at 4°C and stained with anti-HA-APC. **(F)** Schematic of the BLS workflow. A pooled mixture of RNPs, in which each dCas9 fusion displays a protein ligand and carries its associated sgRNA barcode, is incubated with cells. Unbound RNPs are removed by washing, RNA is extracted from the cell-associated fraction, and sgRNA sequencing is used to calculate barcode enrichment relative to the input RNP mixture. **(G)** sgRNA representation in the input (comprising 5% ProG, 5% anti-CD32 scFv, and 90% empty-control RNPs), and after cell binding and washing. **(H)** Replicate sgRNA-sequencing measurements of barcode enrichment after cell pulldown. **(I)** ProG enrichment after 10 min of binding at 4°C to wild-type K562 cells, IgG-displaying K562 cells, or mixtures of the two, followed by two washes. The rightmost condition included competition with 20 µg of nonbarcoded recombinant ProG. Bars show means, and dots indicate biological replicates (*n*=2).

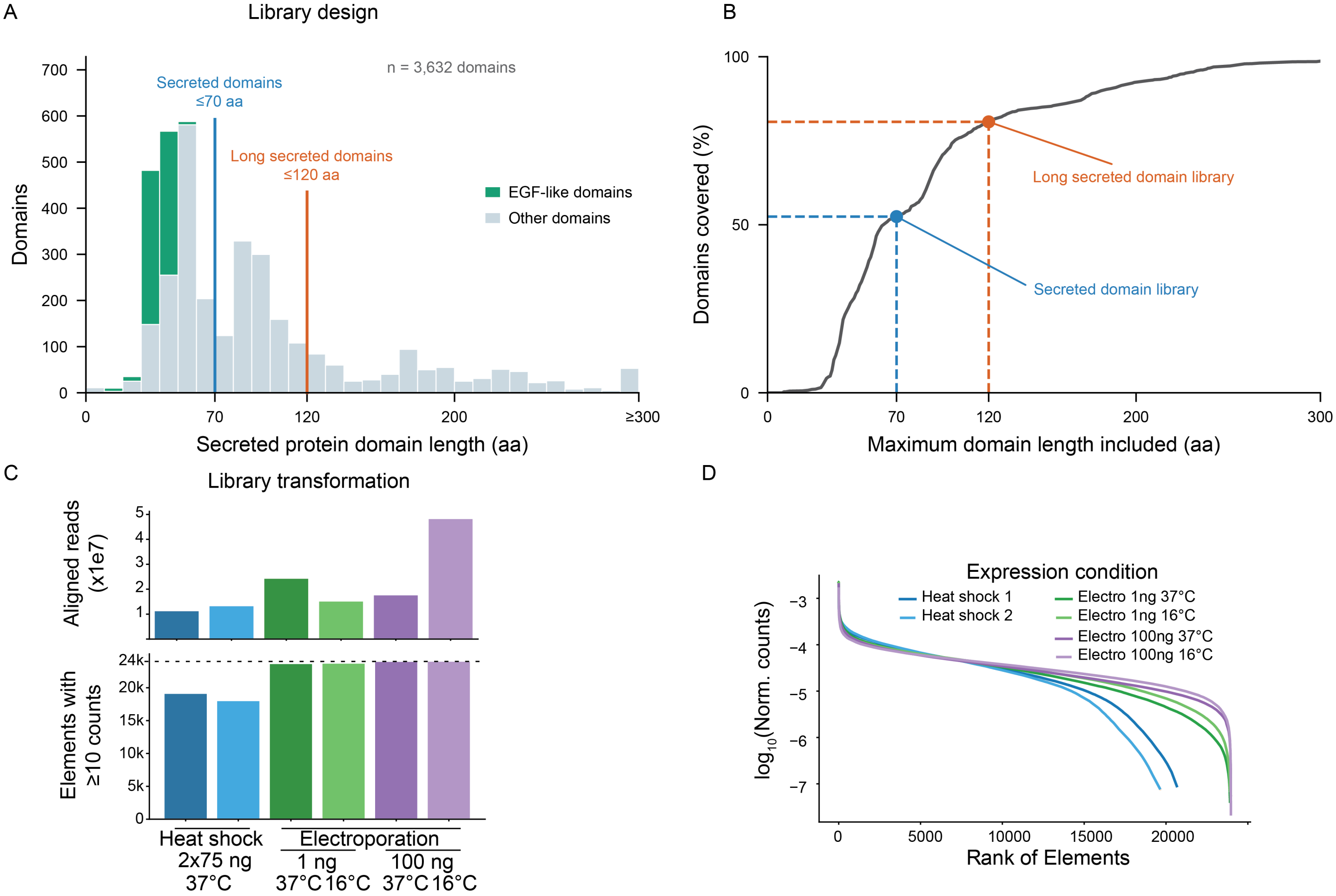


**Supplementary Figure 2. Secreted domain RNP library design and transformation to achieve high coverage, Related to Figure 1 (A)** Length distribution of the 3,632 Pfam-annotated domains in the Human Protein Atlas secretome, with the 70 and 120 amino acid limits of the two BLS libraries marked. EGF-like domains are shown in green as a reference family of known cell-binding domains. **(B)** Cumulative percentage of those domains covered as a function of the maximum domain length included, marked at the limit of each library. **(C)** Transformation methods for delivering the plasmid pool to bacteria for RNP expression. Heat shock used T7express LysY/Iq cells (two 50-µL tubes, 75 ng plasmid library, combined for overnight growth, induced at 37°C for 3 h; *n*=2 replicates, bars). Electroporation used *E. cloni* EXPRESS BL21(DE3) cells transformed with 1 or 100 ng and induced at 37°C for 3 h or 16°C for 23 h. Top, total aligned reads; bottom, elements above the count threshold (*n*=1 per bar; dashed line, total oligos). **(D)** Depth-normalized, ranked sgRNA sequencing reads from RNP libraries produced under each transformation and expression condition.

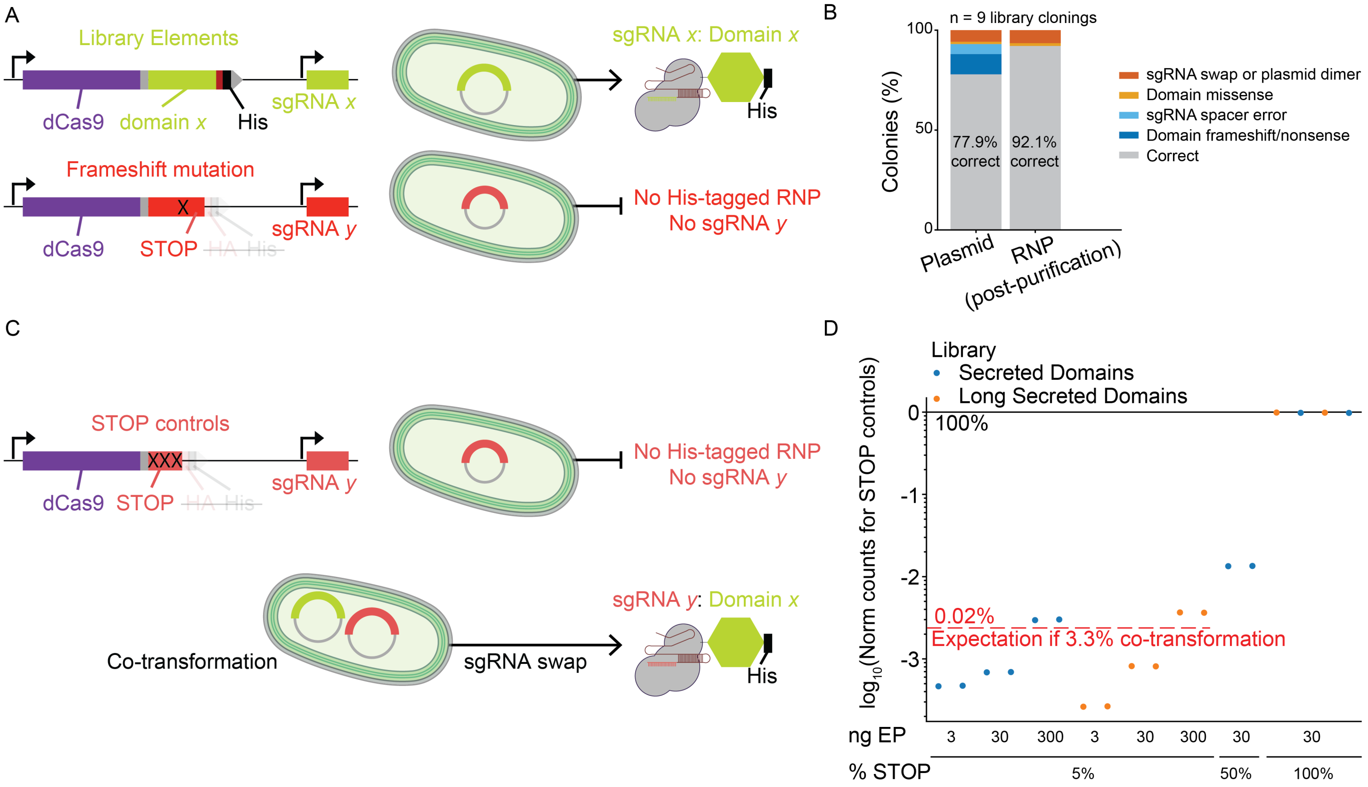


**Supplementary Figure 3. Mechanisms to mitigate synthesis errors and monitor co-transformation to minimize barcode swapping, Related to Figure 1 (A)** Schematic of the RNP expression plasmid. The 6xHis tag sits downstream of the domain, so RNPs with frameshift or nonsense mutations in the domain are removed during purification. **(B)** Plasmid sequencing of colonies picked after library cloning. Bars show the average across 9 library clonings (*n*=6–18 colonies per library). The RNP column at right shows the expected proportion of sgRNA barcodes associated with correct proteins: frameshift and nonsense mutations are depleted during purification through loss of the His tag, and sgRNA spacer mutations do not align to the library reference. **(C)** Schematic of STOP controls, in which the protein domain is replaced by a 3xSTOP codon cassette. Their sgRNA barcodes appear in RNP sequencing only through barcode swapping and are used to select a DNA dose giving sufficient colony coverage with minimal swapping. **(D)** Plasmid libraries were spiked with a varied molar percentage of STOP control plasmids and RNP pools produced at different electroporation DNA doses. The fraction of sgRNA read counts aligning to STOP controls is shown (*n*=2 transformation replicates, points). The dashed red line shows the chosen limit of acceptable co-transformation from a Poisson model.

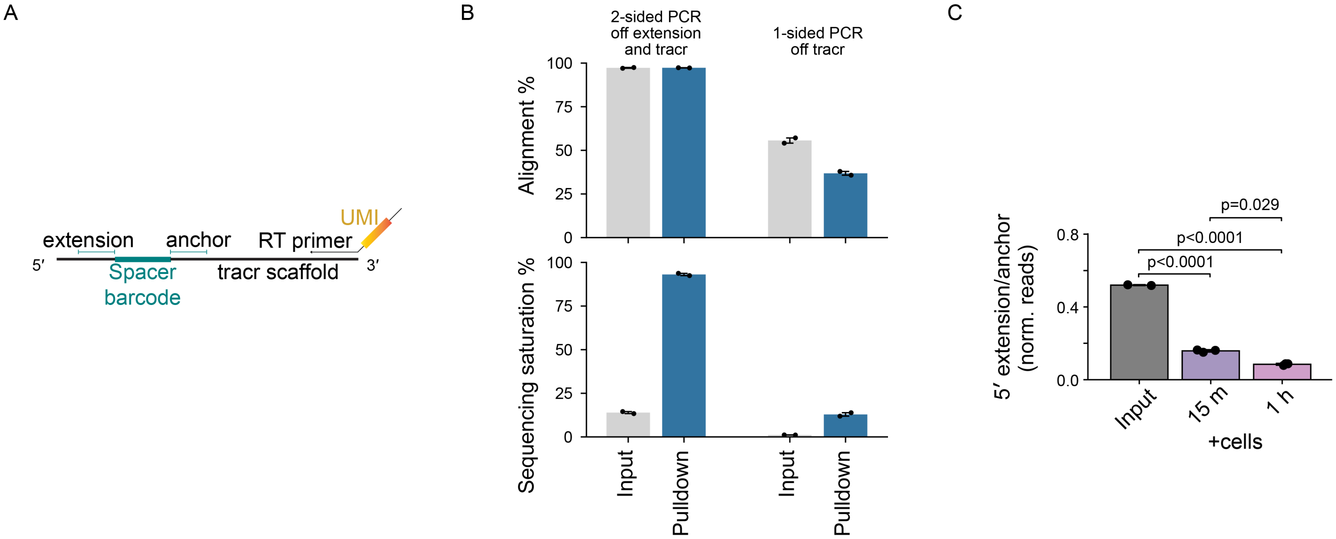


**Supplementary Figure 4. The sgRNA barcode is protected while the exposed 5′ extension required for two-sided barcode amplification is not, Related to Figure 1 (A)** Schematic of the sgRNA, with the spacer serving as the barcode and a constant 20-nucleotide 5′ extension that can be used to prime barcode amplification upstream of the spacer. Reverse transcription is primed from the tracrRNA with a primer that adds UMIs to collapse PCR duplicates and measure saturation. **(B)** Comparison of the two-sided sgRNA-sequencing strategy with the one-sided strategy selected here. The same RNA samples were split and prepared either with two-sided PCR priming off both the 5′ extension and the tracrRNA, or with one-sided PCR priming off the tracrRNA only. Grey bars, input RNP pools; blue bars, pulldowns from silenced cortical neuron cultures; bars show the mean of $n=2$ sequencing libraries, dots show the individual libraries, and whiskers show their range. Top, alignment rate (reads aligning uniquely to the sgRNA spacer index as a percentage of all raw reads); bottom, sequencing saturation (aligned reads removed as duplicates of an already-observed UMI-spacer molecule). **(C)** sgRNA stability from one-sided sgRNA-seq. Each read was checked for an 11-nucleotide anchor downstream of the spacer and an 11-nucleotide 5′ extension upstream. The 5′ extension/anchor read ratio is shown for Cort1 RNP pools before addition to cells (input) and after incubation with cortical cultures at 37°C for 15 min or 1 h. Bars show the mean and points show biological replicates ($n=2$ input, 3 at 15 min, 2 at 1 h). One-way ANOVA with Tukey’s multiple comparisons test; adjusted p-values are shown.

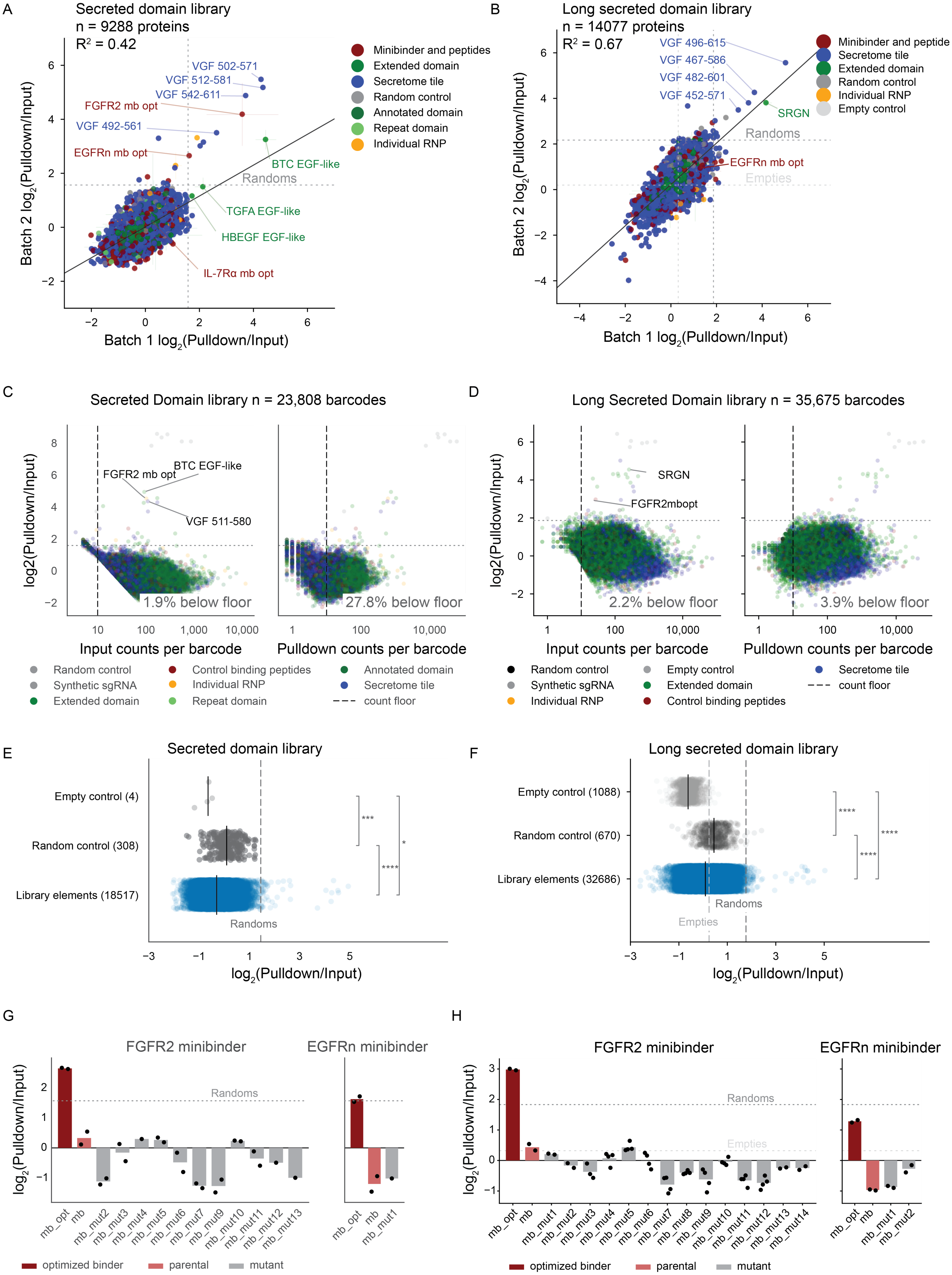

A
Secreted domain library
n = 9288 proteins
$R^2$ = 0.42
Batch 2 $log_2$(Pulldown/Input)
Batch 1 $log_2$(Pulldown/Input)
−2 0 2 4 6
−2 0 2 4 6
VGF 502-571
VGF 512-581
VGF 542-611
FGFR2 mb opt
VGF 492-561
EGFRn mb opt
BTC EGF-like
Randoms
TGFA EGF-like
HBEGF EGF-like
IL-7Rα mb opt
Minibinder and peptides
Extended domain
Secretome tile
Random control
Annotated domain
Repeat domain
Individual RNP

B
Long secreted domain library
n = 14077 proteins
$R^2$ = 0.67
Batch 2 $log_2$(Pulldown/Input)
Batch 1 $log_2$(Pulldown/Input)
−4 −2 0 2 4 6
−4 −2 0 2 4 6
VGF 496-615
VGF 467-586
VGF 482-601
VGF 452-571
SRGN
Randoms
EGFRn mb opt
Empties
Minibinder and peptide
Secretome tile
Extended domain
Random control
Individual RNP
Empty control

C
Secreted Domain library n = 23,808 barcodes
log2(Pulldown/Input)
−2 0 2 4 6 8
FGFR2 mb opt
BTC EGF-like
VGF 511-580
1.9% below floor
10 100 1,000 10,000
Input counts per barcode
27.8% below floor
1 100 10,000
Pulldown counts per barcode
Random control
Synthetic sgRNA
Extended domain
Control binding peptides
Individual RNP
Repeat domain
Annotated domain
Secretome tile
count floor

D
Long Secreted Domain library n = 35,675 barcodes
log2(Pulldown/Input)
−2 0 2 4 6
SRGN
FGFR2mbopt
2.2% below floor
1 100 10,000
Input counts per barcode
3.9% below floor
1 100 10,000
Pulldown counts per barcode
Random control
Synthetic sgRNA
Individual RNP
Empty control
Extended domain
Control binding peptides
Secretome tile
count floor

E
Secreted domain library
Empty control (4)
Random control (308)
Library elements (18517)
***
****
*
Randoms
−3 −1 1 3 5
$log_2$(Pulldown/Input)

F
Long secreted domain library
Empty control (1088)
Random control (670)
Library elements (32686)
****
****
****
Randoms
Empties
−3 −1 1 3 5
$log_2$(Pulldown/Input)

G
FGFR2 minibinder
$log_2$(Pulldown/Input)
−1 0 1 2
Randoms
mb_opt
mb
mb_mut2
mb_mut3
mb_mut4
mb_mut5
mb_mut6
mb_mut7
mb_mut9
mb_mut10
mb_mut11
mb_mut12
mb_mut13
EGFRn minibinder
mb_opt
mb
mb_mut1
optimized binder
parental
mutant

H
FGFR2 minibinder
$log_2$(Pulldown/Input)
−1 0 1 2 3
Randoms
Empties
mb_opt
mb
mb_mut1
mb_mut2
mb_mut3
mb_mut4
mb_mut5
mb_mut6
mb_mut7
mb_mut8
mb_mut9
mb_mut10
mb_mut11
mb_mut12
mb_mut13
mb_mut14
EGFRn minibinder
mb_opt
mb
mb_mut1
mb_mut2
optimized binder
parental
mutant


S6

**Supplementary Figure 5. Reproducible BLS measurements on cortical cultures, Related to Figure 1 (A)** 70-aa secreted-domain library screen compared across independent RNP batches and independent cortical dissections. **(B)** As in (A), for the 120-aa long secreted-domain library. **(C)** Pulldown enrichment versus initial abundance in the input pool for the 70-aa library. The dashed vertical line shows the input count threshold; points show the average across screen replicates ($n=2$). **(D)** As in (C), for the 120-aa long secreted-domain library. **(E)** Distributions of BLS enrichment for library elements against two null sets, random control barcodes and empty neutral-linker barcodes, in the 70-aa library screen. The dashed line shows the hit threshold. Brackets, two-sample Kolmogorov–Smirnov tests on per-barcode means between the indicated groups (*$p<0.05$, **$p<0.01$, ***$p<0.001$, ****$p<0.0001$). Barcode numbers per group are shown in the panel. **(F)** As in (E), for the 120-aa long secreted-domain library. **(G)** FGFR2 minibinder variant scores from the 70-aa library on cortical cultures. Bars show mean enrichment and points show replicates ($n=2$). Designs are from [7]: parental, the original de novo design; optimized, a higher-affinity design engineered by yeast-display mutational scanning; mutants, parental variants shown to be lower affinity by yeast display. **(H)** As in (G), for the 120-aa long secreted-domain library.

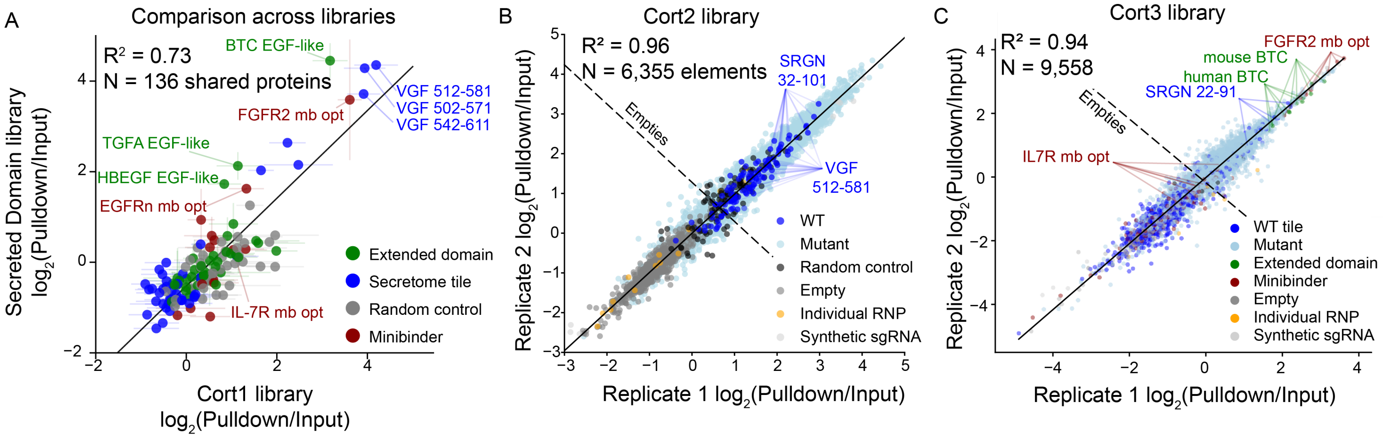



**Supplementary Figure 6. Replicability of the Cort1, Cort2, and Cort3 library screens to re-test and scan mutations in cortical binders, Related to Figure 2 (A)** BLS enrichments on cortical cultures for the 136 protein sequences shared between the Cort1 ($n=3$ biological replicates, 1–17 barcodes per protein) and secreted domain ($n=2$ biological replicates, 1–5 barcodes per protein) libraries. **(B)** Replicability of Cort2 library BLS on primary cortical cultures, one point per sgRNA barcode ($n=2$ of 3 biological replicates shown; 1-h RNP binding at 37°C). **(C)** As in (B), for the Cort3 library ($n=2$ biological replicates).

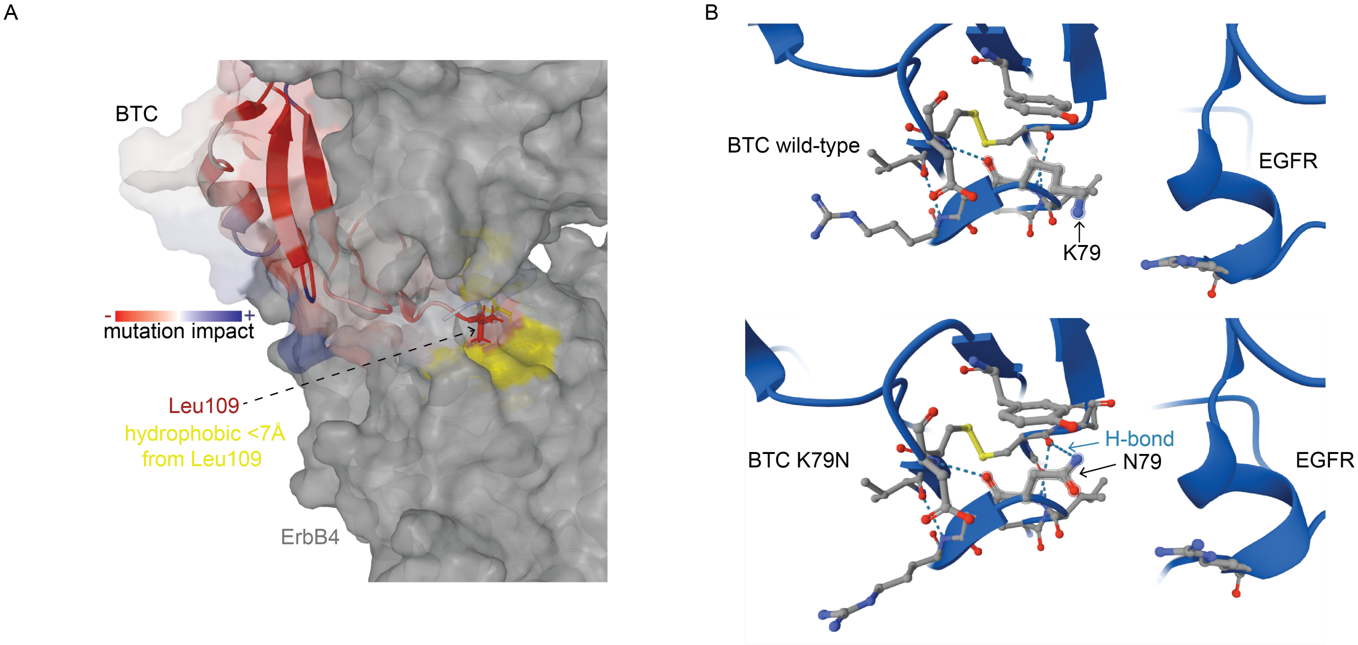



**Supplementary Figure 7. Mutational scan shows the binding contribution of the BTC EGF-like C-terminal domain, Related to Figure 2 (A)** BTC-ErbB4 co-structure (PDB 8U4J) with BTC colored by normalized mutation impacts. All hydrophobic ErbB4 residues <7 Å from BTC Leu109 are colored yellow. **(B)** AlphaFold3 models of BTC or BTC[K79N] in complex with EGFR.

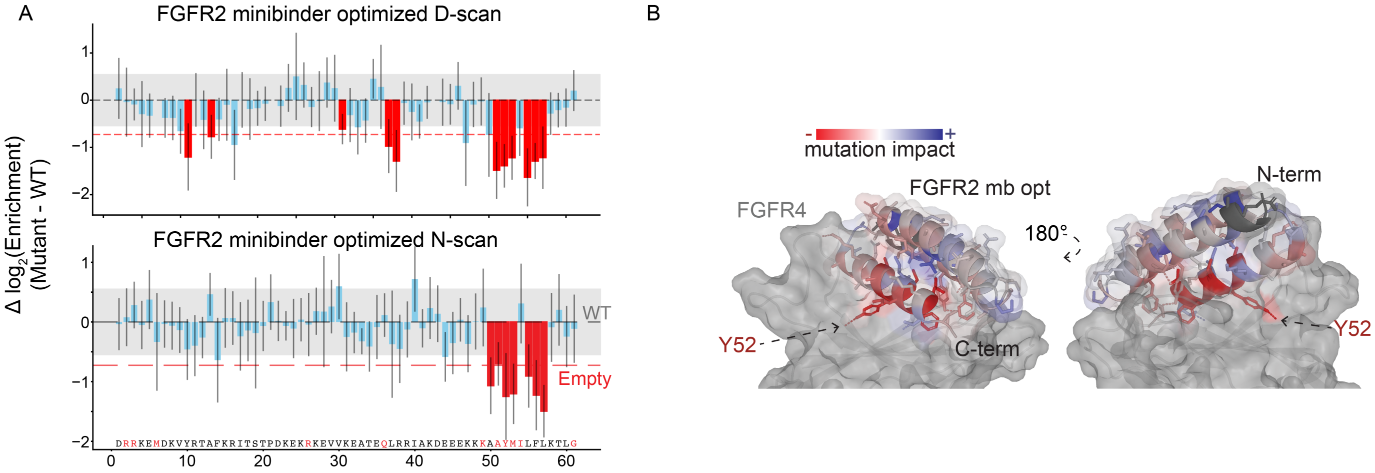


**Supplementary Figure 8. BLS dissection of the optimized FGFR2 minibinder, Related to Figure 2 (A)** FGFR2 minibinder-optimized aspartate (D-scan, top) and asparagine (N-scan, bottom) mutation effects. Bars show the mean effect of mutation at that position and error bars show SD, colored red where significantly different from wild type (WT) by two-sided Welch's *t*-test, $p<0.01$ ($n$=8–10 barcodes per variant, 16 for WT, 3 biological replicates per barcode). The red dashed line shows the mean effect of empty controls and the grey dashed line the mean WT effect, with its standard deviation as a grey band. The minibinder sequence is shown below; red letters mark positions mutated to optimize binding in [7]. **(B)** FGFR2 minibinder co-structure on FGFR4 (PDB 7N1J), in two views related by a 180° rotation, with the minibinder colored by normalized N-scan mutation impact (red, mutation reduces binding; blue, increases binding). Y52 and the minibinder termini are labeled; electrostatic interactions are shown as dashed lines.

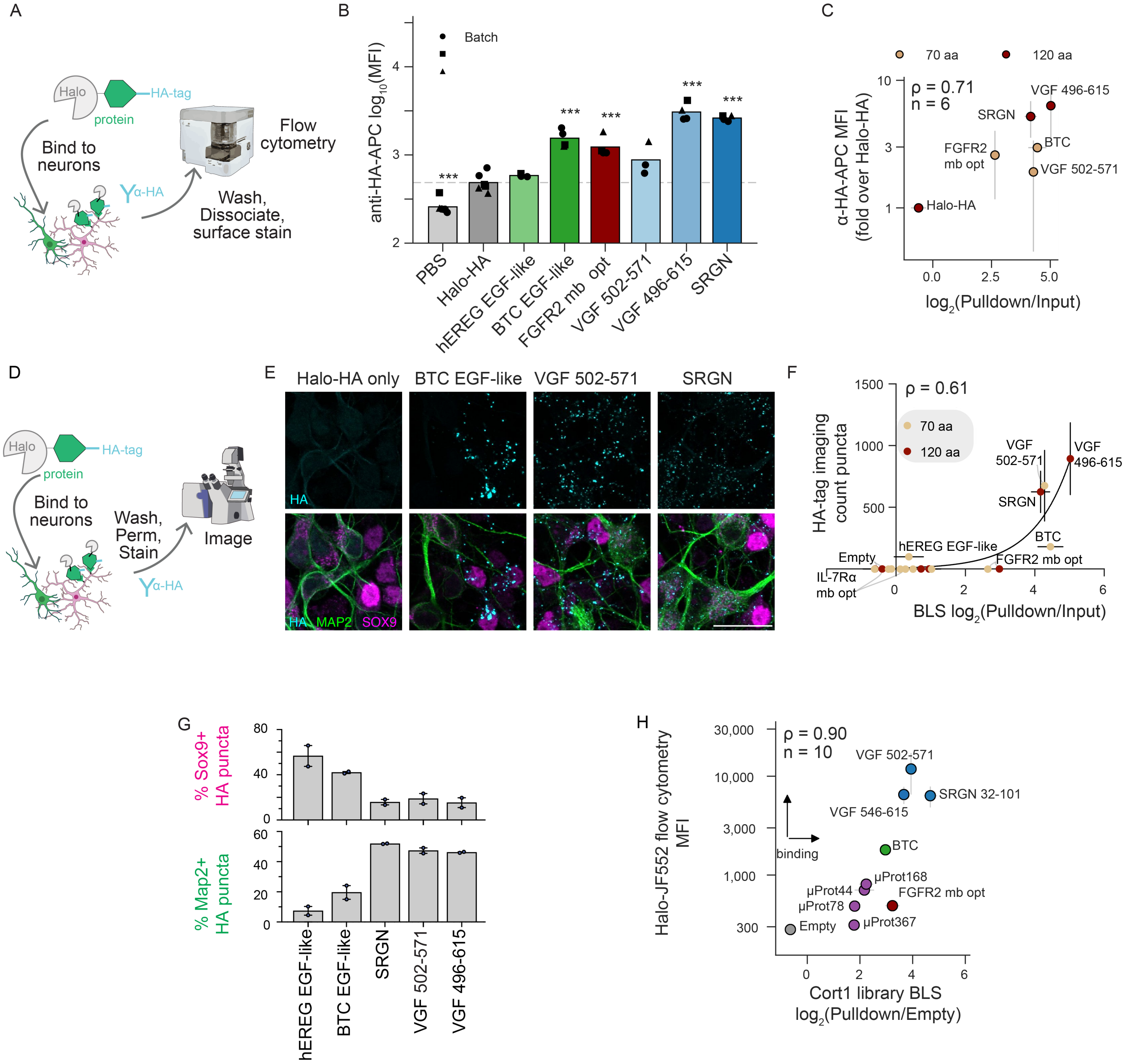


**Supplementary Figure 9. Individual validation of secreted domain hits binding cortical cultures, Related to Figure 3 (A, D)** Schematics for measuring binding of recombinant HaloTag-domain-HA proteins to cortical cultures with an anti-HA antibody, by flow cytometry on dissociated cells (A) or by microscopy (D). **(B)** Anti-HA-APC flow cytometry of individual proteins bound to freshly dissociated cortical cultures at 37°C for 15 min (10 µg/mL, 179–259 nM). Bars show the mean median-APC across replicate wells, points show individual wells and marker shape indicates batch. Asterisks show Student’s two-sample *t*-test on log10(MFI) against Halo-HA (*$p<0.05$, **$p<0.01$, ***$p<0.001$; $n=3–6$ wells across 2–3 batches). **(C)** BLS enrichment versus anti-HA-APC surface binding for individual ligands on cortical cells, colored by the library each protein was screened in. Vertical error bars show SD across $n=3–6$ flow replicates and horizontal error bars SD across library barcodes; ρ is Spearman’s rank correlation. The Halo-HA empty control is plotted on the BLS axis at the mean of the long secreted-domain library’s empty-control elements. **(E)** Cortical cultures at 7 days in vitro (DIV7) treated with 2 µg/mL tagged proteins (36–52 nM) at 37°C for 1 h, washed, then fixed for staining and confocal imaging. Scale bar, 20 µm. **(F)** BLS enrichment versus puncta counts for individual proteins, colored by the library each protein was screened in. Horizontal error bars show SD ($n=1–4$ barcodes with 2 screen replicates), vertical error bars show range ($n=2$ biological replicates), and the curve shows an exponential fit. ρ is Spearman’s rank correlation ($n=18$ elements from 15 proteins). The Halo-HA control is anchored on the BLS axis at the mean of the long secreted-domain library empty controls. **(G)** Percentage of Halo-HA-tagged protein puncta overlapping SOX9 staining in glial precursor nuclei or MAP2 neuron dendrite staining, in the same experiment as (E). Points show the average of 5 frames per biological replicate; bars show the mean and error bars the range ($n=2$ biological replicates from separate batches of cells). **(H)** BLS with the Cort1 library versus individual Halo-tagged protein validation by flow cytometry ($n=3$ biological replicates for BLS; $n=2–6$ treatment replicates per protein for flow cytometry, pooled from three independent cortical culture preparations at 80 nM, 1 h).

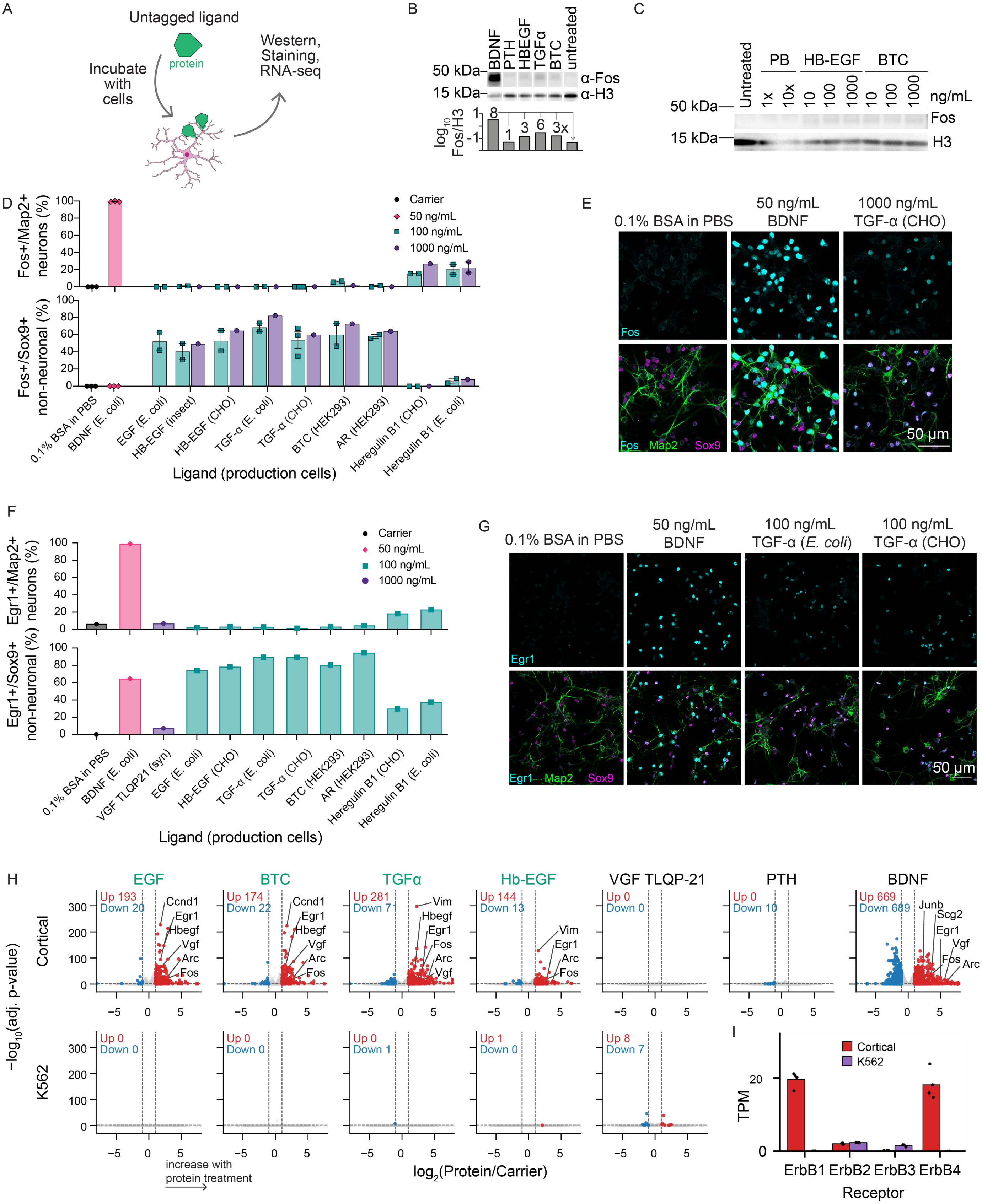

A
Untagged ligand
protein
Incubate with cells
Western, Staining, RNA-seq
B
BDNF
PTH
HBEGF
TGFα
BTC
untreated
50 kDa
15 kDa
α-Fos
α-H3
$log_{10}$ Fos/H3
1
-1
8
1
3
6
3x
C
Untreated
PB
HB-EGF
BTC
1x
10x
10
100
1000
10
100
1000
ng/mL
50 kDa
15 kDa
Fos
H3
D
Fos+/Map2+ neurons (%)
100
80
60
40
20
0
Carrier
50 ng/mL
100 ng/mL
1000 ng/mL
Fos+/Sox9+ non-neuronal (%)
100
80
60
40
20
0
0.1% BSA in PBS
BDNF (E. coli)
EGF (E. coli)
HB-EGF (insect)
HB-EGF (CHO)
TGF-α (E. coli)
TGF-α (CHO)
BTC (HEK293)
AR (HEK293)
Heregulin B1 (CHO)
Heregulin B1 (E. coli)
Ligand (production cells)
E
0.1% BSA in PBS
50 ng/mL BDNF
1000 ng/mL TGF-α (CHO)
Fos
Fos Map2 Sox9
50 µm
F
Egr1+/Map2+ neurons (%)
100
80
60
40
20
0
Carrier
50 ng/mL
100 ng/mL
1000 ng/mL
Egr1+/Sox9+ non-neuronal (%)
100
80
60
40
20
0
0.1% BSA in PBS
BDNF (E. coli)
VGF TLQP21 (syn)
EGF (E. coli)
HB-EGF (CHO)
TGF-α (E. coli)
TGF-α (CHO)
BTC (HEK293)
AR (HEK293)
Heregulin B1 (CHO)
Heregulin B1 (E. coli)
Ligand (production cells)
G
0.1% BSA in PBS
50 ng/mL BDNF
100 ng/mL TGF-α (*E. coli*)
100 ng/mL TGF-α (CHO)
Egr1
Egr1 Map2 Sox9
50 µm
H
$-log_{10}$(adj. p-value)
Cortical
300
200
100
0
EGF
Up 193
Down 20
Ccnd1
Egr1
Hbegf
Vgf
Arc
Fos
−5 0 5
BTC
Up 174
Down 22
Ccnd1
Egr1
Hbegf
Vgf
Arc
Fos
−5 0 5
TGFα
Up 281
Down 71
Vim
Hbegf
Egr1
Fos
Arc
Vgf
−5 0 5
Hb-EGF
Up 144
Down 13
Vim
Egr1
Arc
Fos
−5 0 5
VGF TLQP-21
Up 0
Down 0
−5 0 5
PTH
Up 0
Down 10
−5 0 5
BDNF
Up 669
Down 689
Junb
Scg2
Egr1
Vgf
Fos
Arc
−5 0 5
K562
300
200
100
0
Up 0
Down 0
−5 0 5
Up 0
Down 0
−5 0 5
Up 0
Down 1
−5 0 5
Up 1
Down 0
−5 0 5
Up 8
Down 7
−5 0 5
increase with protein treatment
$log_2$(Protein/Carrier)
I
TPM
20
0
Cortical
K562
ErbB1
ErbB2
ErbB3
ErbB4
Receptor

**Supplementary Figure 10. Untagged EGF-like hits are bioactive, Related to Figure 3 (A)** Schematic of the bioactivity assays. **(B)** Cortical cells were silenced overnight then treated at DIV7 with recombinant proteins. After 2 h, protein was harvested and Fos induction measured by Western blot (top) with band quantification (bottom). **(C)** As in (B), with varied doses. **(D)** Primary cortical cultures were silenced overnight, then treated with proteins for 2 h. Cells were then stained for cell-type markers and c-Fos expression, imaged, and quantified. Bars show mean, points show individual biological replicates, error bars show standard error of the mean, and color shows dose ($n$=1–3 biological replicates per ligand and dose; each replicate is the mean of at least 5 imaged frames). BDNF is included as a neuron-biased positive control stimulus. **(E, G)** Representative images from the c-Fos (E) and EGR1 (G) experiments. Scale bar, 50 μm. **(F)** Primary cortical cultures were silenced overnight, then treated with proteins for 2 h. Cells were then stained for cell-type markers and EGR1 expression. EGR1-positive cells were manually counted ($n$=1 biological replicate). AR is a similar EGF-like factor from the same clade as BTC, but it was not included in either library because it was absent from the Human Protein Atlas predicted-secreted seed list used to build them, as is EGF itself. **(H)** Differential gene expression after 6 h of treatment with untagged recombinant proteins, in silenced primary cortical cultures (top) and K562 cells (bottom, as a specificity control). Each panel compares one treatment to carrier (PBS, 1% BSA), with $n$=2 biological replicates per condition. Volcanoes plot the unshrunk $\log_2$ fold-change against the Benjamini–Hochberg adjusted $p$-value from PyDESeq2. Dashed lines mark the two thresholds that define a differentially expressed gene, adjusted $p<0.05$ and |$\log_2$ fold-change| > 1, and genes clearing both are colored red (up) or blue (down) and counted in each panel. PTH is a negative control that was not a hit by BLS. **(I)** EGF-receptor family expression in the carrier-treated control samples of the same cultures. Bars show mean TPM across $n$=4 cortical and $n$=4 K562 control samples, points show replicates.

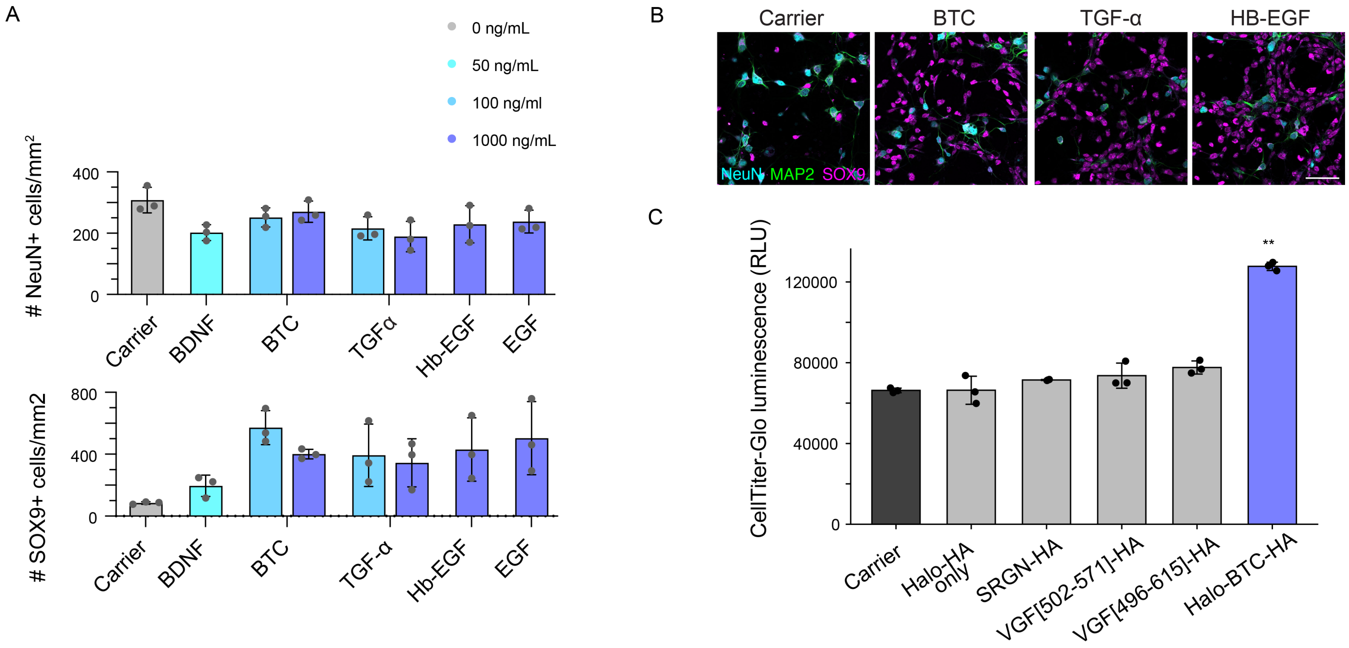



**Supplementary Figure 11. EGF-like factors increase glial cell number without affecting neuronal numbers, Related to Figure 3 (A)** Cortical cultures were treated with proteins (or PBS 1% BSA carrier control) at DIV2 and imaged at DIV7 with staining for cell type markers to count NeuN+ cells (top) and SOX9+ cells (bottom), each normalized to the imaged area ($n$=3 replicate wells, shown as dots). Bars show mean, error bars show standard deviation, color shows dose. **(B)** Representative images with 1000 ng/mL dose (scale bar, 50 μm). **(C)** Proliferation of cortical cultures treated with 400 nM Halo-HA-tagged proteins for 4 days, measured by CellTiter-Glo ($n$=3 biological replicates shown as dots). Bars show mean luminescence; error bars show standard deviation. Asterisks show Welch’s two-sample $t$-test versus the Halo-HA control (**$p<0.01$).

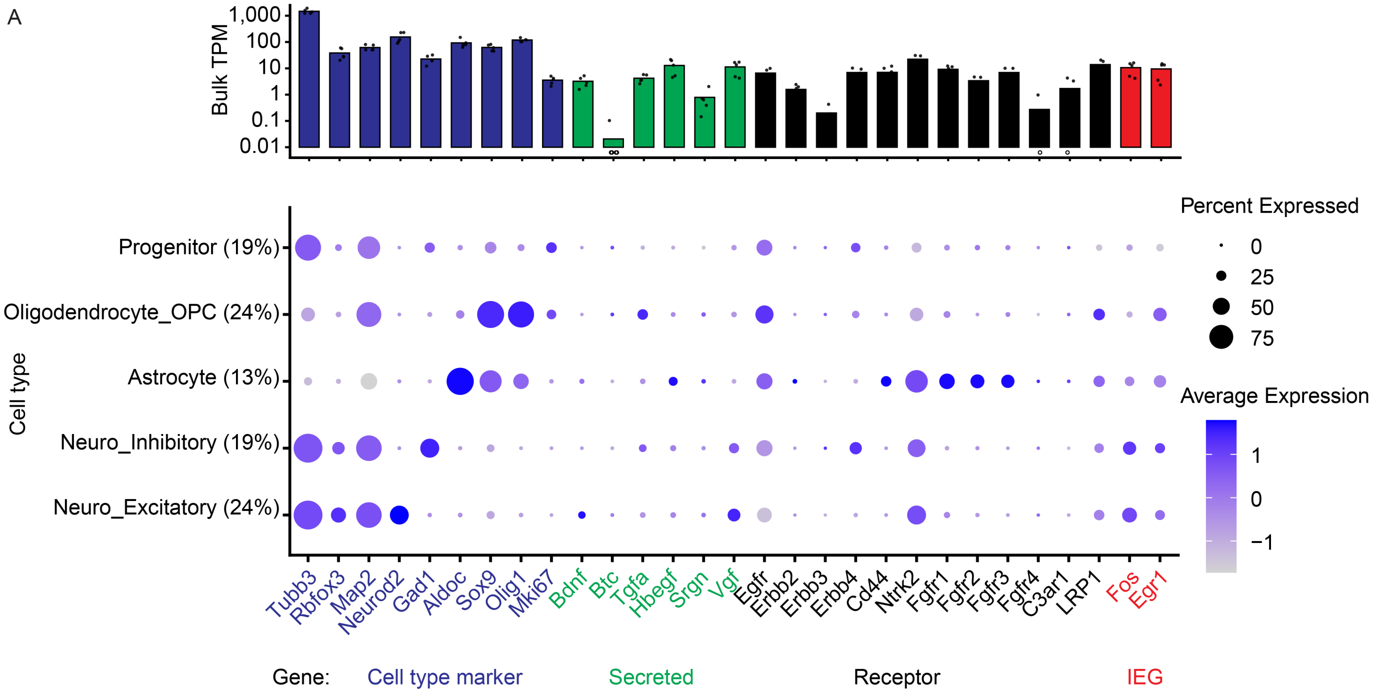


**Supplementary Figure 12. Expression of ligands and receptors in primary cortical cultures, Related to Figure 3 (A)** scRNA-seq gene expression across cell types (bottom), re-analyzed from a published InDrops dataset of DIV7 cortical cultures (4,831 cells [59]), with bulk RNA-seq of the same genes from this study (top). Average expression is scaled per gene to mean 0 and standard deviation 1, so it shows how a gene is distributed across cell types while the bars give its absolute abundance. Bars show mean transcripts per million (TPM) on a log10 scale across five DIV7 silenced control samples, each overlaid as a point and drawn open where a gene received no reads.

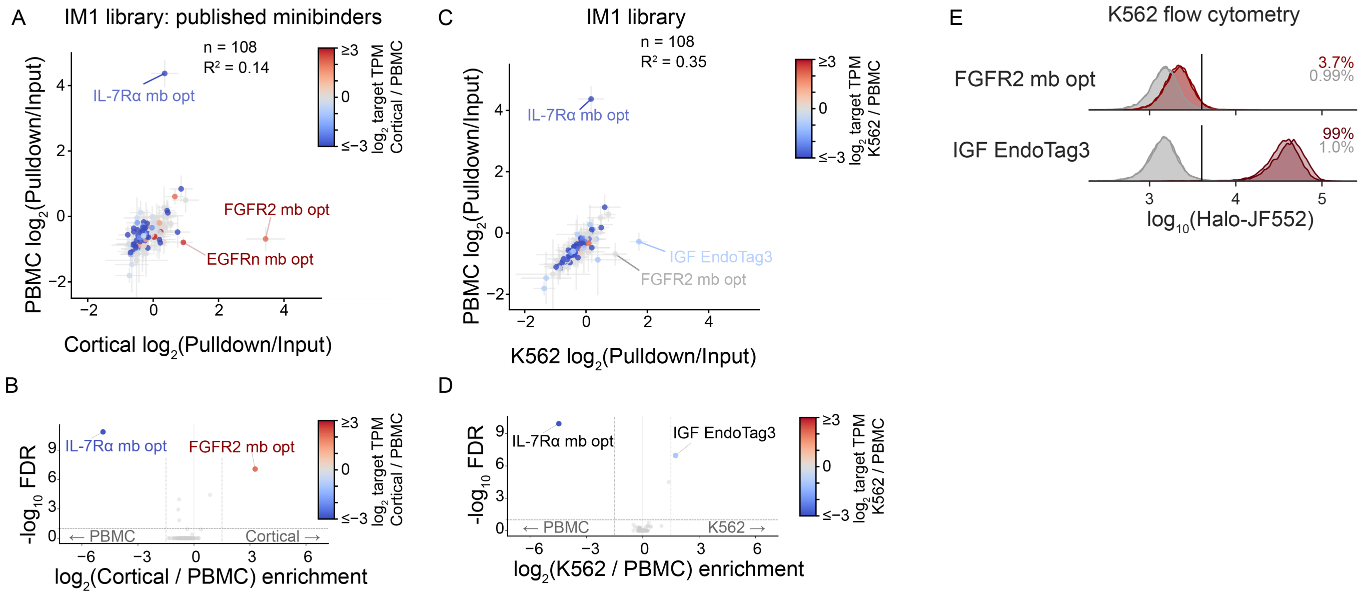


**Supplementary Figure 13. BLS characterization of published minibinders on PBMCs, cortical cultures, and K562 cells, Related to Figure 4 (A)** IM1 library of published minibinders tested by BLS on cortical cultures and PBMCs. Each point is one minibinder quantified with at least 2 barcodes on both axes; grey crosshairs show ±1 SD across barcodes. Color indicates the log2 ratio of the cognate target's expression (RNA-seq TPM) between the two cell types ($n$=2 cortical and 3 PBMC biological replicates, 7–9 barcodes per minibinder). **(B)** Minibinder enrichment in cortical cultures versus PBMCs. Color indicates target receptor expression. **(C)** Bulk BLS enrichment of the IM1 published-minibinder library ($n$=108) on PBMCs versus K562 cells. Each point is one minibinder, grey crosshairs show ±1 SD across barcodes, and color indicates log2 target TPM (K562/PBMC). **(D)** IM1 minibinder enrichment with K562 cells versus PBMCs, as in (B). **(E)** HaloTag-JF552 ligand uptake in K562 cells. Colored curves show the minibinder and grey curves the matched Halo-HA tag-only control from the same vendor, replicates are drawn as curves, and percentages show the fraction above the JF552-positive threshold ($n$=2 replicates per protein).

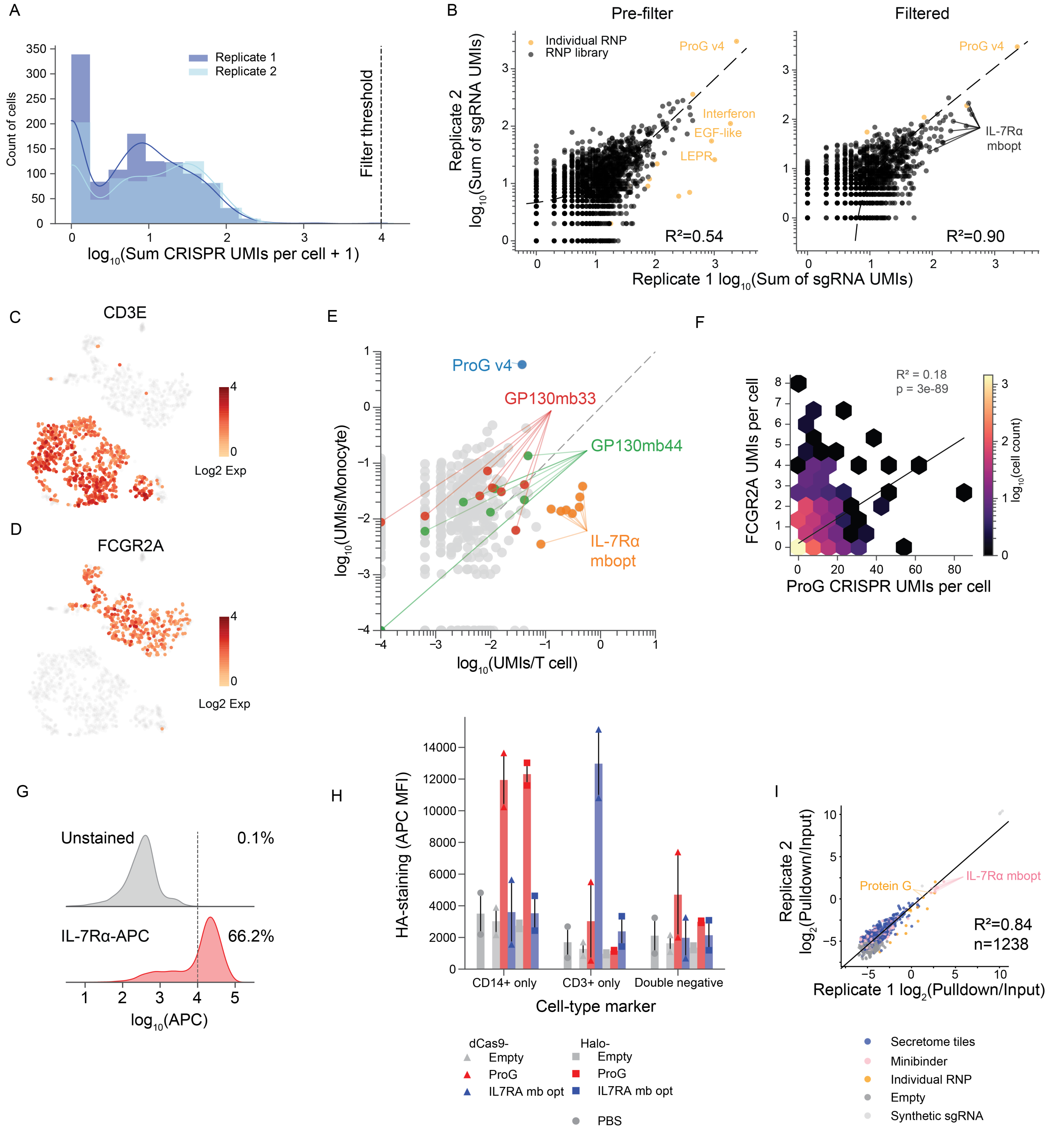


**Supplementary Figure 14. scBLS quality control and validation of T-cell- and monocyte-binders, Related to Figure 4 (A)** Distribution of total CRISPR UMIs per GEM in 10X scRNA-seq (*n*=2 biological replicates). The dashed vertical line shows the filtering threshold that removes rare GEMs with extremely high CRISPR UMI counts. **(B)** Replicability of CRISPR UMI counts in scRNA-seq, before and after removing 2 GEMs with outlier counts. Each point is an sgRNA and the dashed line shows the regression (*n*=2 biological screen replicates aggregated). Individual RNPs are purified separately and added to the pool at the RNP stage before treating cells. **(C)** Expression of the CD3 epsilon surface marker, the target of the CD3 antibody. **(D)** Expression of the FCGR2A surface marker. **(E)** CRISPR barcode UMIs per cell within annotated cell-type clusters. Points show the mean across barcodes, select elements are colored and the dashed line shows identity (*n*=2 screen replicates). Elements at 0 are set to 1e-4 for display on the log axis. **(F)** Correlation of ProG ligand counts with FCGR2A expression in the single-cell **data** (sum of UMIs across *n*=3 ProG barcodes and 2 biological replicates). **(G)** PBMCs stained overnight at 4°C with IL-7 receptor antibody, washed twice and measured by flow cytometry to confirm target receptor expression. Curves show the APC fluorescence distribution (*n*=1 replicate). **(H)** Freshly thawed PBMCs treated with 2 µg/mL individual fusion proteins (dCas9 fusions 11–12 nM and HaloTag fusions 34–52 nM) at 37°C for 15 min, washed once, stained at 4°C for 2 h with cell-type marker antibodies and anti-HA-APC to measure surface ligand, washed twice and measured by flow cytometry. HA-APC median fluorescence intensity (MFI) is shown after gating for T cells (CD3) or monocytes (CD14). Bars show mean, error bars show range and points show replicates (*n*=2 binding replicates). **(I)** Replicability of the matched bulk BLS screen across two biological replicates. Points are colored by element category, and the solid line shows the linear regression (*n*=1,238 elements in 2 biological replicates).

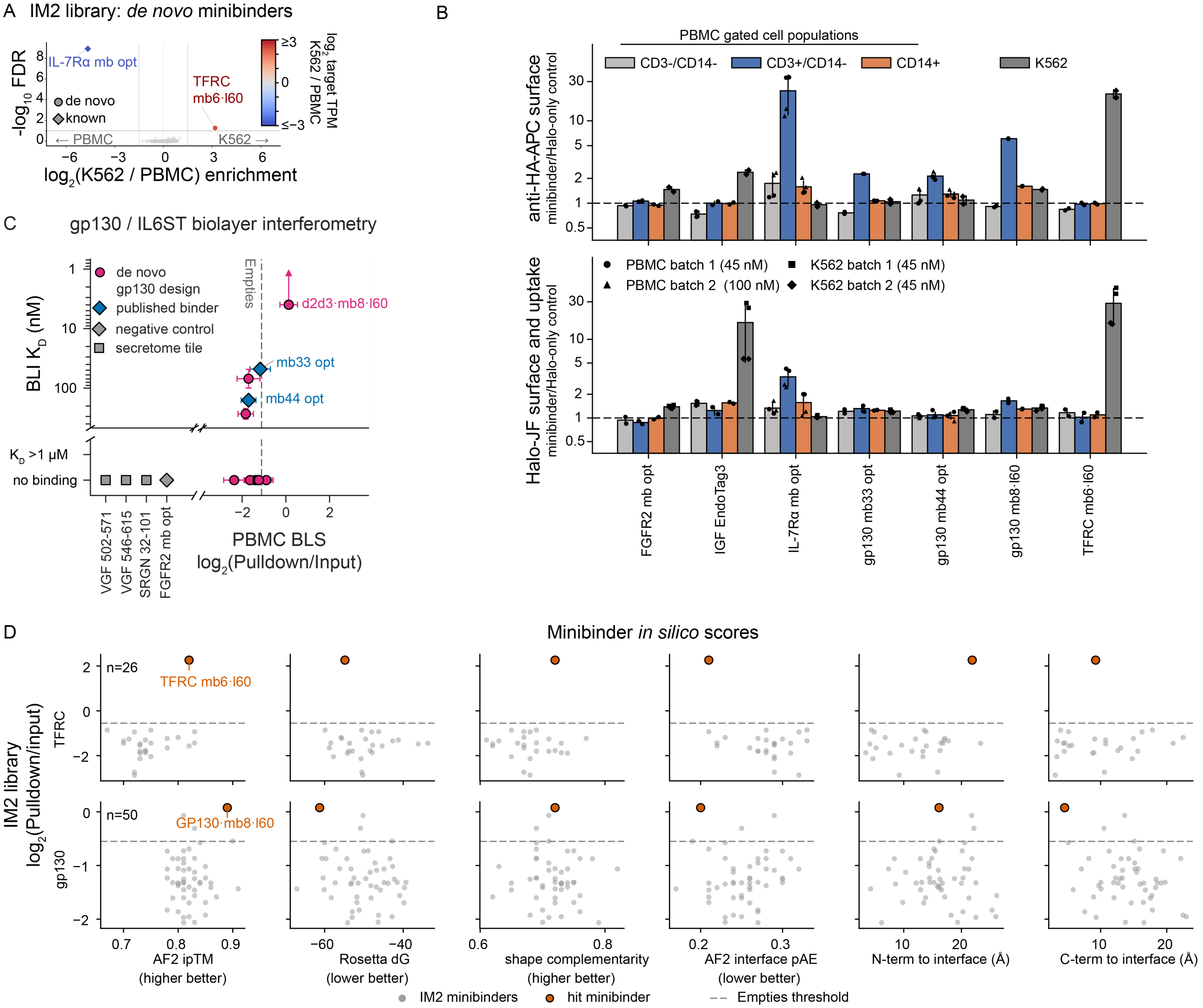


**Supplementary Figure 15. BLS characterization of de novo designed minibinders, Related to Figure 4 (A)** IM2 library of de novo designed minibinders tested by BLS on K562 cells versus PBMCs, shown as in **Supplementary Figure 13B**. Circles show de novo designs and diamonds show published binders, and color indicates the log2 ratio of the cognate target’s expression (RNA-seq TPM) between the two cell types. **(B)** Minibinder binding on PBMCs and K562 cells, measured by anti-HA-APC staining, which reports ligand bound on the cell surface (top), and by HaloTag-JF dye, which reports surface-bound plus internalized ligand (bottom; JF669 for PBMCs, JF552 for K562). Cells were treated with ligands at 37°C for 1 h. PBMC populations were gated with CD3-FITC and CD14-PE, and K562 cells were assayed on separate plates. Bars show the median fluorescence intensity divided by that of the matched Halo-HA tag-only control. Error bars show the standard deviation across wells, points show individual wells with shape denoting batch (*n*=2–4 replicates per condition). **(C)** PBMC BLS enrichment versus biolayer interferometry affinity for gp130/IL6ST, measured at 100 and 1000 nM analyte with two independent runs per construct. Symbols show de novo gp130 designs, published binders, negative controls and secretome tiles, and the dashed line shows the empty-control hit threshold. **(D)** Bulk BLS enrichment on K562 cells versus six in-silico design metrics for all IM2 design variants against TFRC (*n*=26) and gp130 (*n*=50). The hit minibinder for each target is outlined in orange and the dashed line shows the empty-control hit threshold.

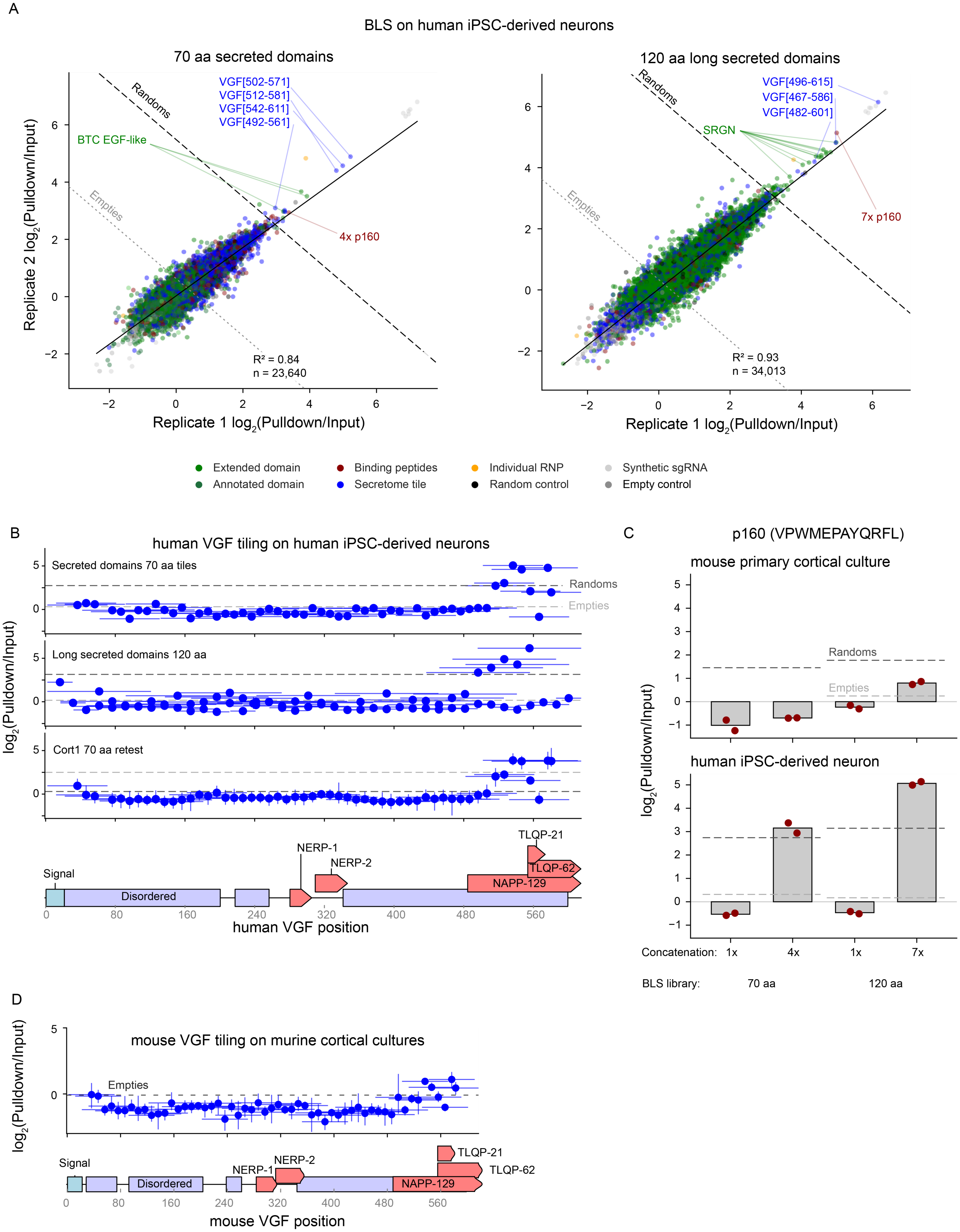

A
BLS on human iPSC-derived neurons
70 aa secreted domains
Replicate 2 $\log_2$(Pulldown/Input)
Replicate 1 $\log_2$(Pulldown/Input)
−2 0 2 4 6
−2 0 2 4 6
Randoms
Empties
VGF[502-571]
VGF[512-581]
VGF[542-611]
VGF[492-561]
BTC EGF-like
4x p160
$R^2$ = 0.84
n = 23,640
120 aa long secreted domains
Replicate 1 $\log_2$(Pulldown/Input)
−2 0 2 4 6
−2 0 2 4 6
Randoms
Empties
VGF[496-615]
VGF[467-586]
VGF[482-601]
SRGN
7x p160
$R^2$ = 0.93
n = 34,013
Extended domain
Annotated domain
Binding peptides
Secretome tile
Individual RNP
Random control
Synthetic sgRNA
Empty control
B
human VGF tiling on human iPSC-derived neurons
$\log_2$(Pulldown/Input)
Secreted domains 70 aa tiles
5 0
Randoms
Empties
Long secreted domains 120 aa
5 0
Cort1 70 aa retest
5 0
Signal
Disordered
NERP-1
NERP-2
TLQP-21
TLQP-62
NAPP-129
0 80 160 240 320 400 480 560
human VGF position
C
p160 (VPWMEPAYQRFL)
$\log_2$(Pulldown/Input)
mouse primary cortical culture
5 4 3 2 1 0 −1
Randoms
Empties
human iPSC-derived neuron
5 4 3 2 1 0 −1
Concatenation: 1x 4x 1x 7x
BLS library: 70 aa 120 aa
D
mouse VGF tiling on murine cortical cultures
$\log_2$(Pulldown/Input)
5 0
Empties
Signal
Disordered
NERP-1
NERP-2
TLQP-21
TLQP-62
NAPP-129
0 80 160 240 320 400 480 560
mouse VGF position

**Supplementary Figure 16. VGF binding domain is conserved in human and mouse, Related to Figure 5 (A)** Replicate concordance of BLS on human iPSC-derived neurons (co-cultured with iPSC-derived astrocytes at 10% cell density) for the 70-aa secreted-domain library (left) and the 120-aa long secreted-domain library (right). Points show barcodes, colored by library category. The dashed and dotted lines show the random- and empty-control hit thresholds, respectively, and solid lines show the linear fit across all barcodes. **(B)** Tiling of the human VGF precursor by BLS on human iPSC-derived neurons (*n*=2 biological replicates per library). Points mark the middle of each tile, horizontal bars span the tile, and vertical bars show SD across barcodes. Protein annotations are shown below. **(C)** Enrichment of the peptide p160 (VPWMEPAYQRFL) as a function of valency, in mouse primary cortical cultures (top) and human iPSC-derived neurons (bottom). p160 is a reported keratin-1 binder [138] that was originally identified from a phage display screen on human neuroblastoma cells [139]. It was included in both libraries as a monomer and as tandem concatemers joined by GGGGS linkers. Bars show the mean; points show biological replicates. **(D)** Tiling of the mouse VGF precursor by BLS in the Cort3 library on primary mouse cortical cultures (*n*=2 biological replicates), as in (B).

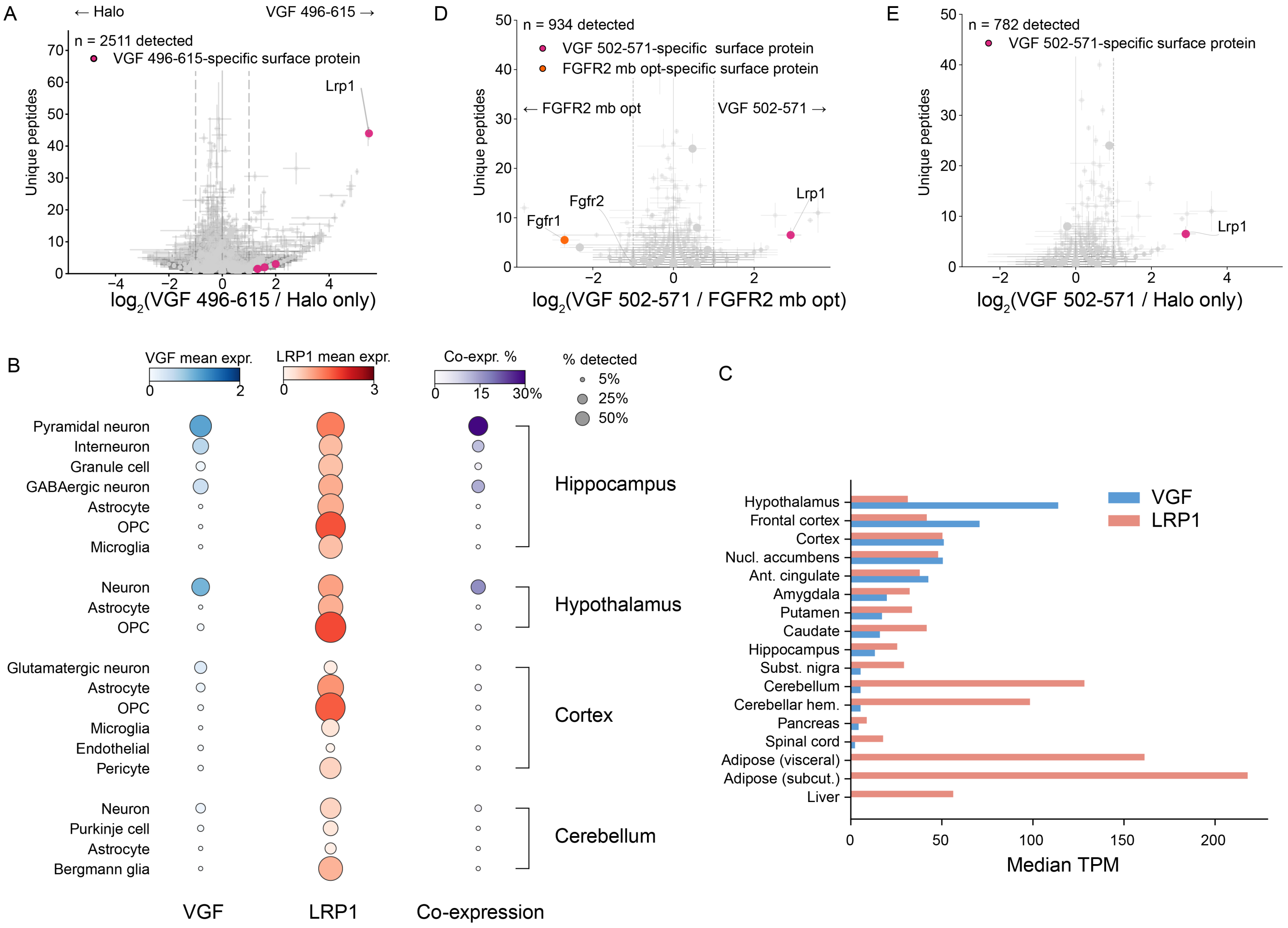



**Supplementary Figure 17. VGF and LRP1 interact and are co-expressed in the brain, Related to Figure 5 (A)** Co-IP/MS from mouse cortical neuron lysates for HaloTag-$VGF_{496–615}$ compared with the HaloTag-empty negative control (*n*=2 technical replicates), from the same experiment as **Figure 5C**. **(B)** VGF and LRP1 expression by cell type in human brain (CellxGene Census, 3.8M cells). Dot size shows the percentage of expressing cells, color shows mean expression, and the right-hand column shows the percentage of cells co-expressing both genes. **(C)** Median expression, in transcripts per million reads (TPM), across GTEx v10 tissues. **(D)** Co-IP/MS from 3T3 cell lysates for HaloTag-$VGF_{502–571}$ compared with the HaloTag-FGFR2 mb opt positive control (*n*=2 technical replicates). **(E)** As in (D), compared with the HaloTag-empty negative control.

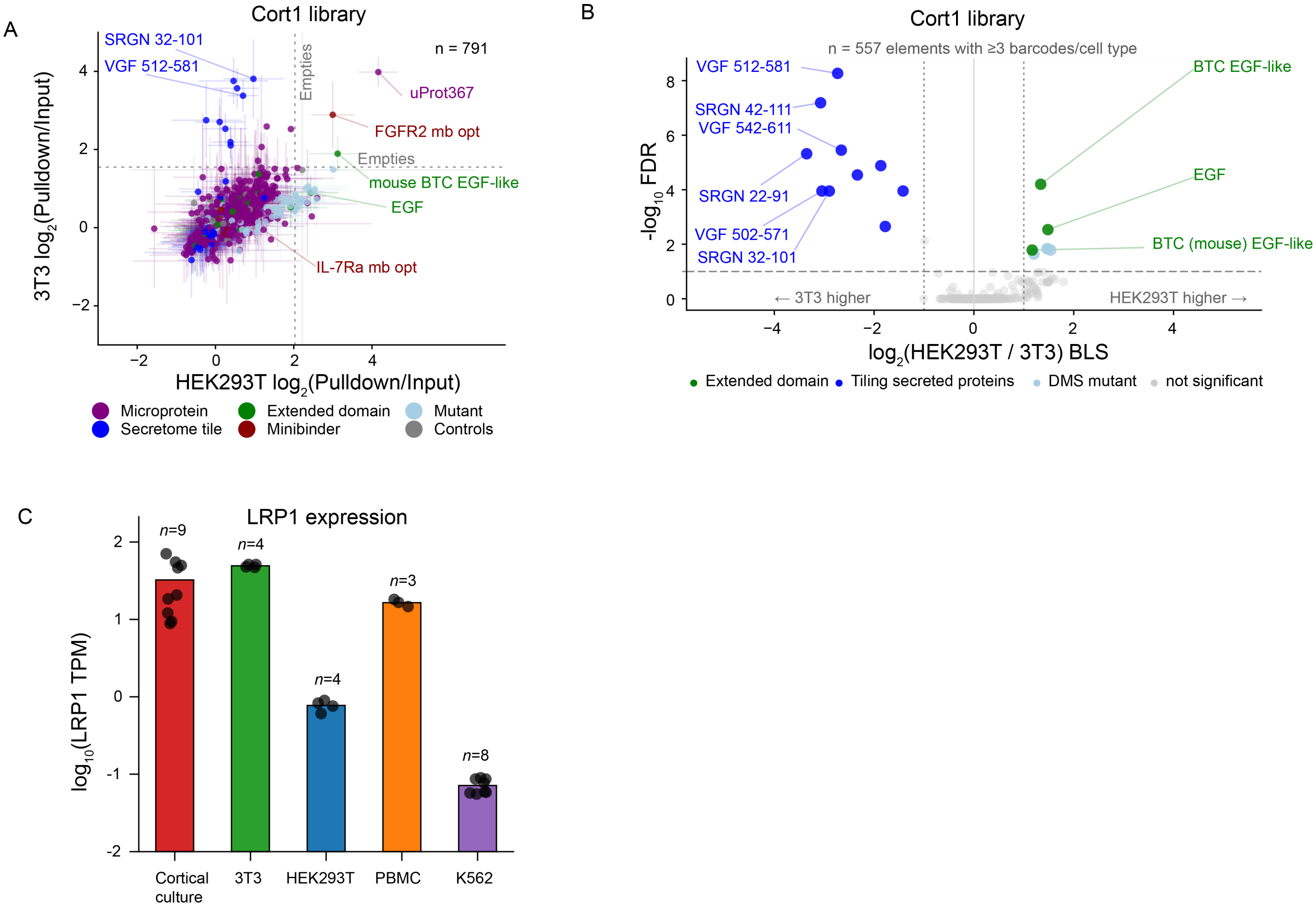


**Supplementary Figure 18. BLS to identify cell lines suitable for LRP1 validation, Related to Figure 5 (A)** Cort1 library assessed by BLS on 3T3 and HEK293T cell lines. Dotted lines show the empty-control hit thresholds; crosshairs show the standard deviation per element across barcodes. **(B)** Differential enrichment between the two cell types for the 557 elements quantified with at least 3 barcodes per arm (two-sided Welch’s *t*-test on per-barcode $log_2$ enrichment, Benjamini–Hochberg FDR). **(C)** Baseline LRP1 transcript abundance in untreated or control samples from the cell types used across the study. Bars show the mean log10-transformed transcripts per million (TPM), and overlaid points show individual biological replicates; *n* per cell type is written above each bar.

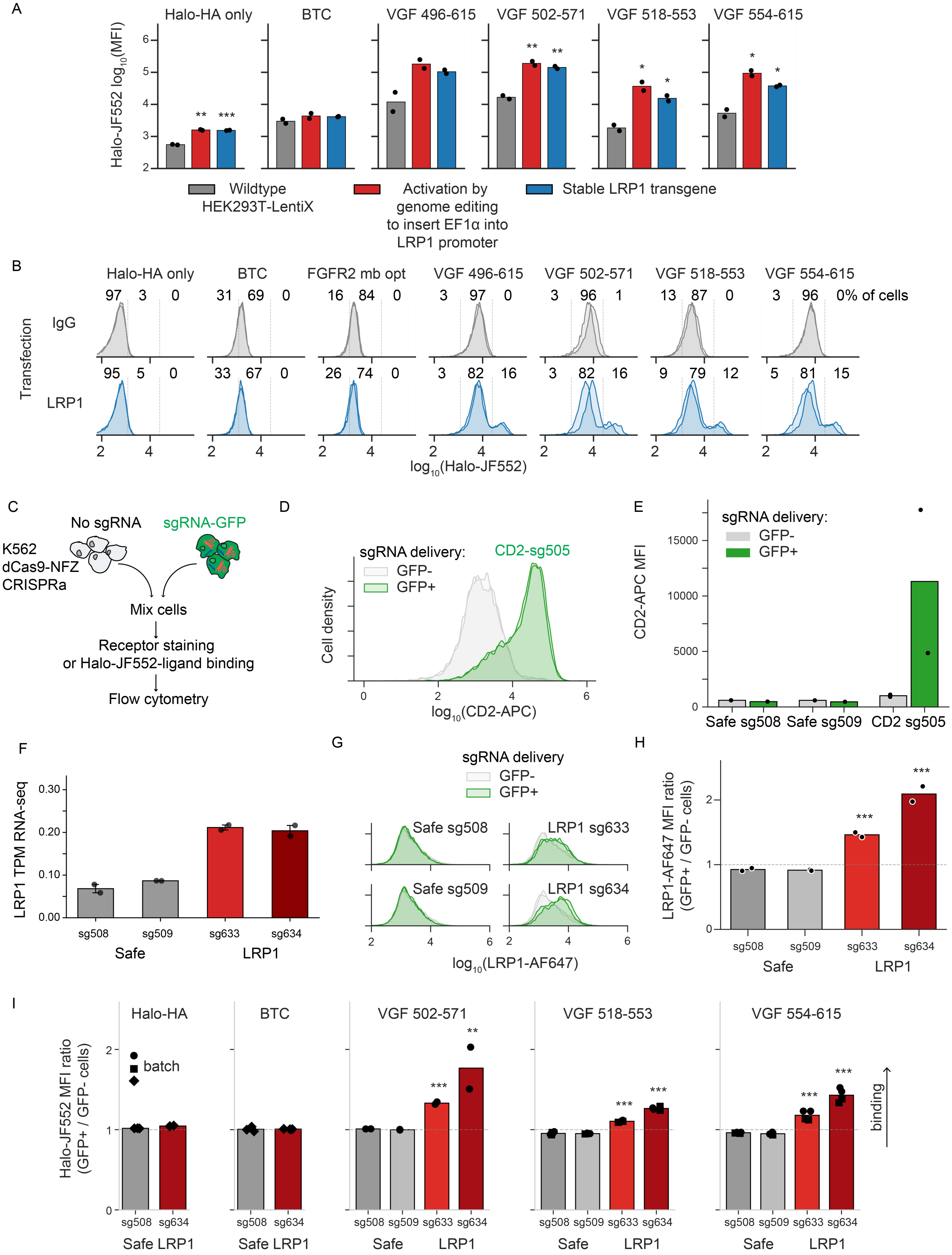

A
Halo-JF552 $log_{10}$(MFI)
6
5
4
3
2
Halo-HA only
** ***
BTC
VGF 496-615
VGF 502-571
** **
VGF 518-553
* *
VGF 554-615
* *
Wildtype HEK293T-LentiX
Activation by genome editing to insert EF1α into LRP1 promoter
Stable LRP1 transgene
B
Transfection
IgG
LRP1
Halo-HA only
97 3 0
95 5 0
BTC
31 69 0
33 67 0
FGFR2 mb opt
16 84 0
26 74 0
VGF 496-615
3 97 0
3 82 16
VGF 502-571
3 96 1
3 82 16
VGF 518-553
13 87 0
9 79 12
VGF 554-615
3 96 0% of cells
5 81 15
2 4
2 4
2 4
2 4
2 4
2 4
2 4
$log_{10}$(Halo-JF552)
C
No sgRNA
sgRNA-GFP
K562 dCas9-NFZ CRISPRa
Mix cells
Receptor staining or Halo-JF552-ligand binding
Flow cytometry
D
sgRNA delivery:
GFP-
GFP+
CD2-sg505
Cell density
0 2 4 6
$log_{10}$(CD2-APC)
E
sgRNA delivery:
GFP-
GFP+
CD2-APC MFI
15000
10000
5000
0
Safe sg508
Safe sg509
CD2 sg505
F
LRP1 TPM RNA-seq
0.30
0.20
0.10
0.00
sg508 sg509 sg633 sg634
Safe LRP1
G
sgRNA delivery
GFP-
GFP+
Safe sg508
LRP1 sg633
Safe sg509
LRP1 sg634
2 4 6
2 4 6
$log_{10}$(LRP1-AF647)
H
LRP1-AF647 MFI ratio (GFP+ / GFP- cells)
2
1
0
***
***
sg508 sg509 sg633 sg634
Safe LRP1
I
Halo-JF552 MFI ratio (GFP+ / GFP- cells)
2
1
0
batch
Halo-HA
sg508 sg634
Safe LRP1
BTC
sg508 sg634
Safe LRP1
VGF 502-571
*** **
sg508 sg509 sg633 sg634
Safe LRP1
VGF 518-553
*** ***
sg508 sg509 sg633 sg634
Safe LRP1
VGF 554-615
*** ***
sg508 sg509 sg633 sg634
Safe LRP1
binding

**Supplementary Figure 19. Upregulation of LRP1 in K562 or HEK293 cells specifically increases VGF binding, Related to Figure 5 (A)** Halo-JF552 ligand uptake in three HEK293 lines: wild-type HEK293T-LentiX, promoter activation (endogenous LRP1 activated by genome editing to insert an EF1α promoter) HEK293-6E cells, and a stable LRP1 transgene in HEK293-6E cells. Cells were incubated with 40 nM HaloTag protein conjugated to JF552 dye at 37°C for 1 h, washed, and analyzed by flow cytometry. Bars show median fluorescence intensity (MFI) and points show replicates ($n=2$ treatment replicates). Asterisks show Student’s two-sample *t*-test on log10(MFI) of each LRP1 line versus wild type (*$p<0.05$, **$p<0.01$, ***$p<0.001$). **(B)** Halo-JF552 ligand uptake in HEK293T cells transiently transfected with an LRP1 expression plasmid (LRP1) or a surface-displayed IgG control plasmid (IgG), treated as in (A). Curves show replicates ($n=2$ transfection replicates). Dashed lines divide each panel into low-, mid- and high-binding bins and the numbers give the percentage of cells in each bin with replicates pooled. Note that the LRP1 plasmid carries no fluorescent marker and only a fraction of cells are transfected. **(C)** Schematic of the CRISPRa experiment. K562-pJT258 cells (stably expressing BFP and dCas9-NFZ) were infected with lentivirus encoding an sgRNA targeting CD2, LRP1 or a safe region together with a GFP marker and selected with puromycin. GFP+ (sgRNA) and GFP− (parental) cells were mixed so that each tube contains an internal negative control. After surface marker staining or incubation with Halo-tagged proteins and JF552 labeling followed by washing, the mixtures were analyzed by flow cytometry. **(D)** CD2 surface expression as a positive control for CRISPRa efficiency, 6 days after infection with CD2-targeting sgRNA. Fluorescence distributions after anti-CD2-APC staining are overlaid for GFP+ (green, sgRNA-transduced) and GFP− (grey, parental) cells ($n=2$ infection replicates). **(E)** CD2-APC MFI across safe and CD2-targeting sgRNAs (points show $n=1$ infection replicate per safe and 2 for CD2; bar shows mean). **(F)** mRNA-seq of unmixed sgRNA-transduced cell lines at day 12 post-infection (points show $n=2$ infection replicates; bar shows mean). **(G)** LRP1 staining across safe and LRP1-targeting sgRNAs measured by flow cytometry 21 days post-infection, shown as in (D) ($n=2$ infection replicates). **(H)** LRP1-AF647 MFI across safe and LRP1-targeting sgRNAs (points show $n=2$ infection replicates; bar shows mean). Asterisks show Student’s two-sample *t*-test, per-guide versus pooled safe controls (***$p<0.001$). **(I)** Uptake of HaloTag-VGF ligands conjugated to JF552 dye at 37°C for 1 h (points show $n=2$ infection replicates, shape shows replicates from the experiment repeated on another day; bar shows mean). Asterisks show a one-sample *t*-test versus 1.0 on the GFP+/GFP− ratio, with values shown above each bar.

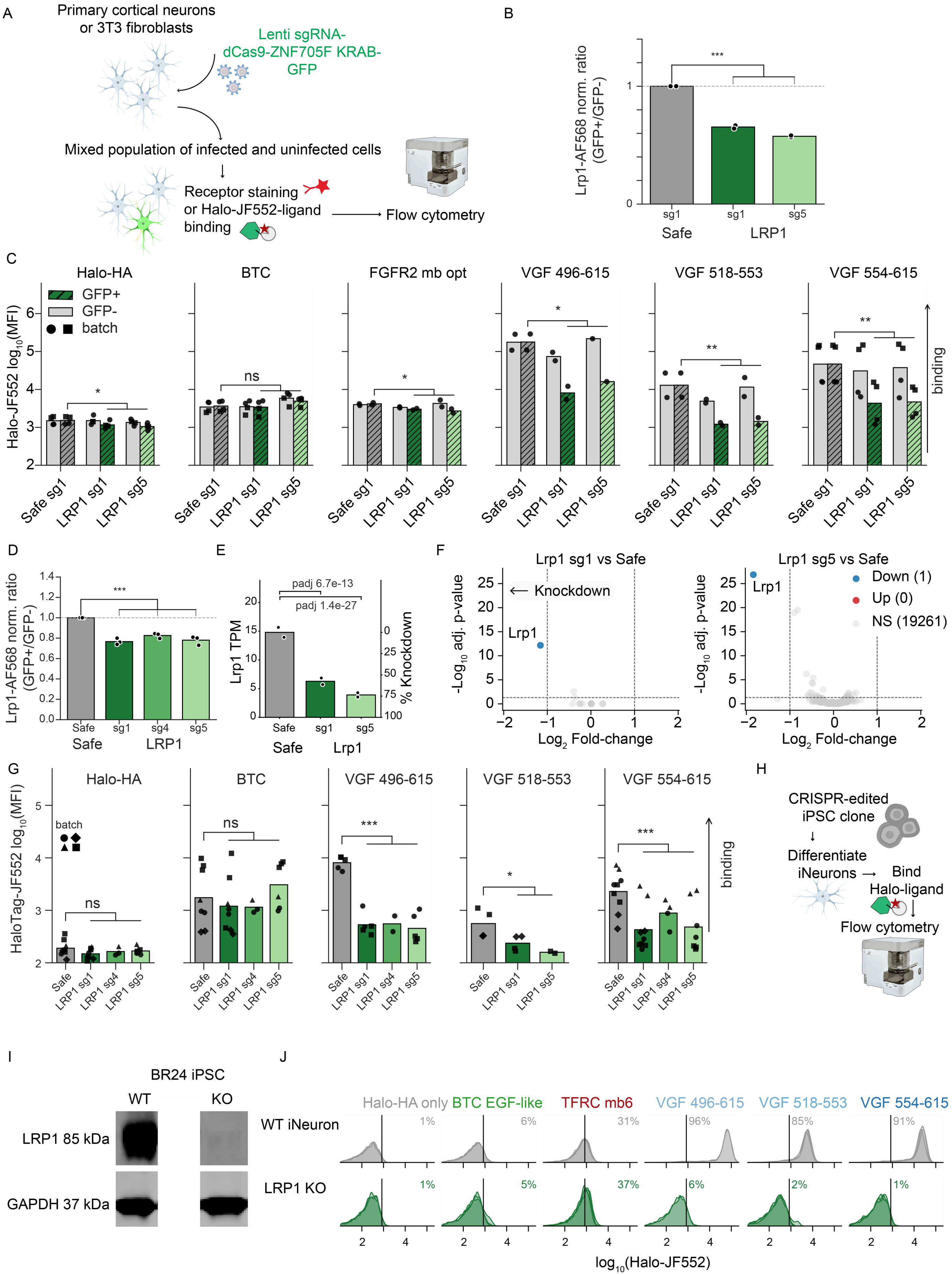

A
Primary cortical neurons or 3T3 fibroblasts
Lenti sgRNA-dCas9-ZNF705F KRAB-GFP
Mixed population of infected and uninfected cells
Receptor staining or Halo-JF552-ligand binding
Flow cytometry
B
Lrp1-AF568 norm. ratio (GFP+/GFP-)
1
0
***
sg1
sg1
sg5
Safe
LRP1
C
Halo-JF552 $\log_{10}$(MFI)
6
5
4
3
2
GFP+
GFP-
batch
Halo-HA
*
BTC
ns
FGFR2 mb opt
*
VGF 496-615
*
VGF 518-553
**
VGF 554-615
**
binding
Safe sg1
LRP1 sg1
LRP1 sg5
Safe sg1
LRP1 sg1
LRP1 sg5
Safe sg1
LRP1 sg1
LRP1 sg5
Safe sg1
LRP1 sg1
LRP1 sg5
Safe sg1
LRP1 sg1
LRP1 sg5
Safe sg1
LRP1 sg1
LRP1 sg5
D
Lrp1-AF568 norm. ratio (GFP+/GFP-)
1.4
1.2
1.0
0.8
0.6
0.4
0.2
0.0
***
Safe
sg1
sg4
sg5
Safe
LRP1
E
Lrp1 TPM
20
15
10
5
0
padj 6.7e-13
padj 1.4e-27
% Knockdown
0
25
50
75
100
Safe
sg1
sg5
Safe
Lrp1
F
Lrp1 sg1 vs Safe
-$Log_{10}$ adj. p-value
25
20
15
10
5
0
← Knockdown
Lrp1
−2
−1
0
1
2
$Log_2$ Fold-change
Lrp1 sg5 vs Safe
-$Log_{10}$ adj. p-value
25
20
15
10
5
0
Lrp1
Down (1)
Up (0)
NS (19261)
−2
−1
0
1
2
$Log_2$ Fold-change
G
HaloTag-JF552 $\log_{10}$(MFI)
5
4
3
2
batch
Halo-HA
ns
Safe
LRP1 sg1
LRP1 sg4
LRP1 sg5
BTC
ns
Safe
LRP1 sg1
LRP1 sg4
LRP1 sg5
VGF 496-615
***
Safe
LRP1 sg1
LRP1 sg4
LRP1 sg5
VGF 518-553
*
Safe
LRP1 sg1
LRP1 sg5
VGF 554-615
***
Safe
LRP1 sg1
LRP1 sg4
LRP1 sg5
binding
H
CRISPR-edited iPSC clone
Differentiate iNeurons
Bind Halo-ligand
Flow cytometry
I
BR24 iPSC
WT
KO
LRP1 85 kDa
GAPDH 37 kDa
J
Halo-HA only
BTC EGF-like
TFRC mb6
VGF 496-615
VGF 518-553
VGF 554-615
WT iNeuron
1%
6%
31%
96%
85%
91%
LRP1 KO
1%
5%
37%
6%
2%
1%
2
4
2
4
2
4
2
4
2
4
2
4
$\log_{10}$(Halo-JF552)

**Supplementary Figure 20. LRP1 loss of function specifically reduces VGF binding in 3T3 cells, cortical cultures and human iPSC-derived neurons, Related to Figure 5 (A)** Schematic of the lentiviral CRISPRi approach. Primary cortical cultures or 3T3 fibroblasts were transduced with an all-in-one lentivirus delivering the enhanced dCas9-ZNF705F KRAB CRISPRi effector, a GFP marker and an sgRNA targeting *Lrp1* or a safe-targeting control. Viral doses were chosen to yield a mixed population of uninfected and infected (GFP+) cells. Transduced cultures were either fixed and stained with anti-Lrp1 antibody or treated with HaloTag-JF552-conjugated ligands at 80 nM for 1 h, then analyzed by flow cytometry. Within each sample, GFP+ (CRISPRi) and GFP− (uninfected internal control) populations were compared to control for technical variation. **(B)** Lrp1 protein expression in 3T3 cells 17 days after transduction with lentiviral CRISPRi. Bars show the GFP+/GFP− anti-Lrp1-AF568 median fluorescence intensity (MFI) ratio, normalized within each replicate to the safe-targeting control; points show replicates and bars show mean. Asterisks show a one-sample *t*-test versus 1.0 on pooled Lrp1 sgRNAs (***$p<0.001$; $n=4$ pooled sgRNA infection replicates). **(C)** HaloTag-JF552 ligand uptake in 3T3 cells 16–18 days post-transduction with lentiviral CRISPRi. Bars show JF552 MFI in GFP+ (hatched green) and GFP− (grey) subpopulations, points show infection replicates, bars show mean and shape shows batches performed on separate days. Asterisks show a two-sample Student’s *t*-test on MFI in GFP+ cells for pooled *Lrp1* sgRNAs versus safe control (*$p<0.05$, **$p<0.01$, ***$p<0.001$; ns=not significant). **(D)** Lrp1 protein expression in cortical cultures 11 days post-transduction, shown as in (B) ($n=9$ pooled sgRNA infection replicates). **(E)** Lrp1 mRNA expression in cortical cultures measured by bulk RNA-seq 6 days post-transduction (cells transduced on DIV2, mRNA harvested on DIV8 from the mixed total population). Bars show Lrp1 TPM and the right axis shows % knockdown versus the safe-targeting control mean. Adjusted *P* values are from DESeq2 (Wald test, BH-corrected); $n=2$ infection replicates per condition. **(F)** Differential gene expression in cortical cultures 6 days after transduction. Points show transcripts and dashed lines indicate thresholds for differentially expressed genes (|log2 FC| > 1, padj < 0.05). Significant DEGs are colored blue (down) or red (up) ($n=2$ infection replicates). **(G)** HaloTag-JF552 ligand uptake in cortical cultures 6 days post-transduction with lentiviral CRISPRi (cortical cultures infected at DIV2), shown as in (C). **(H)** Schematic of the human iPSC-derived neuron experiment. A CRISPR-edited LRP1 knockout iPSC clone and a paired isogenic control clone were differentiated to neurons, treated with HaloTag-JF552-labeled ligands, and analyzed by flow cytometry. **(I)** LRP1 β-chain (85 kDa) in the BR24 LRP1 knockout iPSC clone and its isogenic wild-type clone, detected by Western blot with GAPDH as a loading control. **(J)** Halo-JF552 ligand binding and uptake in wild-type and LRP1 knockout human iPSC-derived neurons at DIV18, treated with 40 nM ligand at 37°C for 1 h. Curves show individual wells ($n=3$ per genotype per ligand), grey for wild type and green for the LRP1 knockout. The vertical line marks the uptake threshold, set for that run at the 99th percentile of its pooled Halo-HA control cells, and percentages show the fraction of cells above it. Data are from one of the two batches shown in **Figure 5E**.

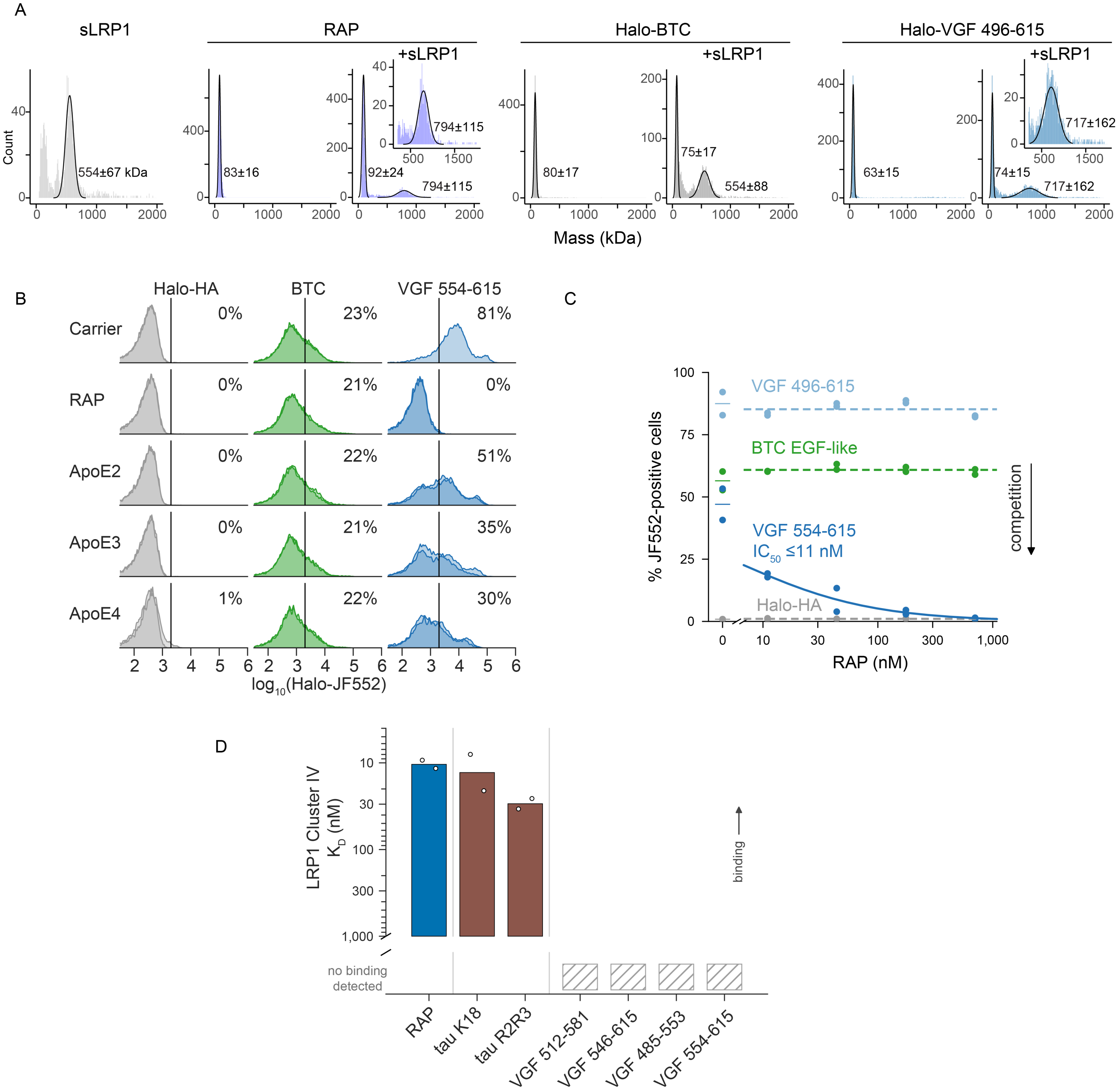


**Supplementary Figure 21. VGF binds full-length LRP1 and is competed by LRP1 ligands, but does not bind LRP1 CR Cluster IV, Related to Figure 5 (A)** Mass photometry of soluble LRP1 (sLRP1), and of the established LRP1 ligand RAP or recombinant HaloTag ligands, each measured alone and after incubation with sLRP1. Histograms show single-molecule mass distributions from a representative acquisition and insets rescale the high-mass region. Fitted masses are the mean and standard deviation of the Gaussian fitted to each peak (*n*=6 acquisitions for sLRP1 alone, 8 for sLRP1 with RAP, 6 for sLRP1 with $VGF_{496–615}$ and 4 for sLRP1 with the BTC EGF-like domain). **(B)** DIV12 mouse primary cortical cultures were pre-incubated with 500 nM competitor (RAP or ApoE2/3/4) or PBS-0.1% BSA carrier, then 80 nM Halo-JF552-ligand at 37°C for 1 h, dissociated, and assayed by flow cytometry. Curves show replicates and percentages show the fraction above the JF552-positive threshold (vertical line) (*n*=2 biological replicates). **(C)** DIV8 mouse primary cortical cultures were pre-incubated with varied doses of RAP or PBS-0.1% BSA carrier, then 70 nM Halo-JF552-ligand at 37°C for 1 h, dissociated, and assayed by flow cytometry. Points show the percentage of cells above the JF552-positive threshold (99th percentile of the Halo-HA wells). Curves show four-parameter logistic fits, dashed where the series has no dose dependence (*n*=2 wells per dose). $IC_{50}$ is given as an upper bound because the fitted value falls below the lowest RAP dose tested. **(D)** Biolayer interferometry of ligand binding to recombinant LRP1 cluster IV, measured at two analyte concentrations in an EDTA-free buffer containing 2 mM CaCl2. Bars show the fitted $K_D$ and circles show the individual runs.

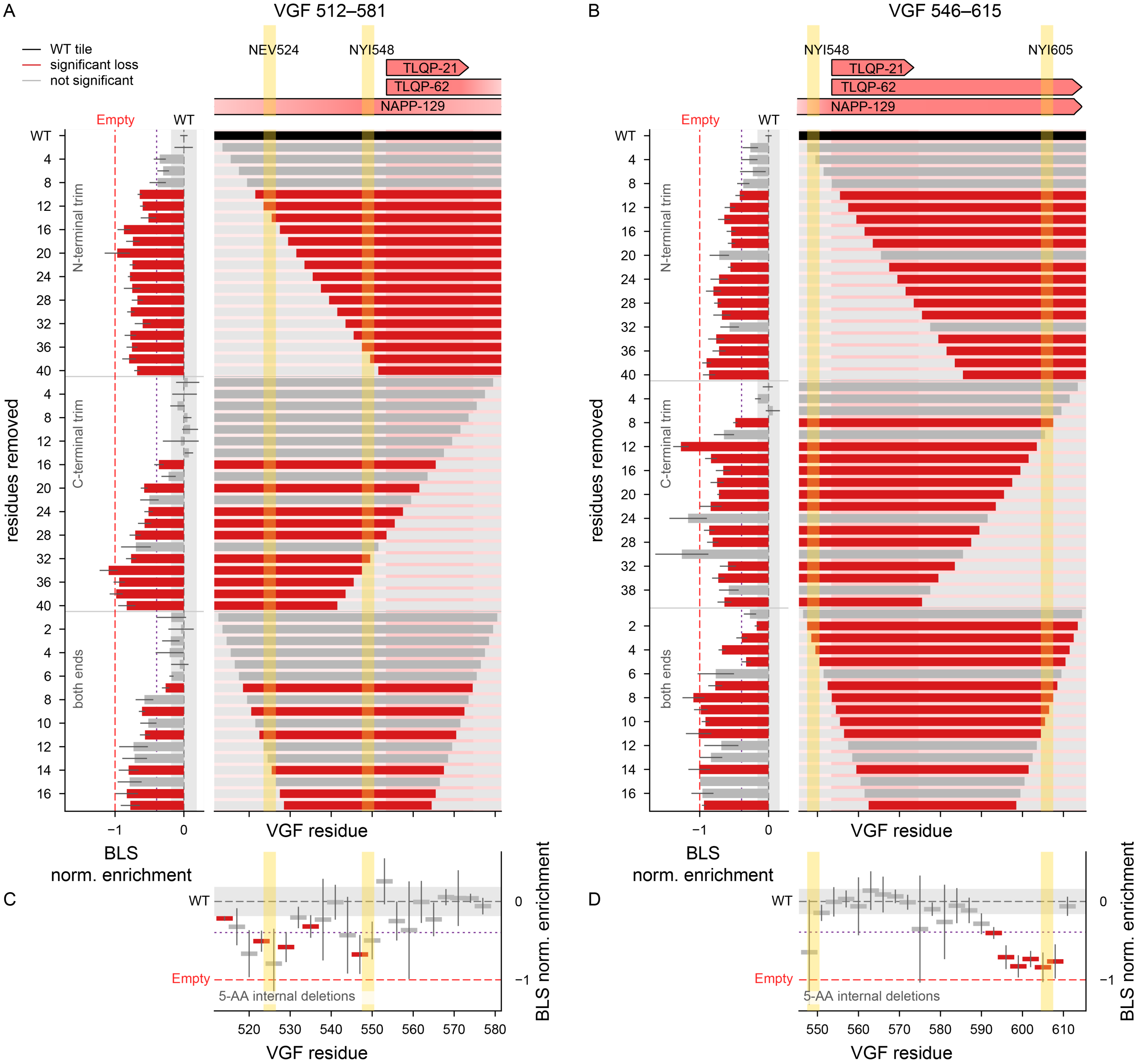


**Supplementary Figure 22. VGF terminal trim and internal deletion scans also identify N-x-[I/V] motifs, Related to Figure 6 (A)** BLS terminal truncation scan of $VGF_{512–581}$ on cortical cultures, with residues removed from the N terminus, the C terminus, or both ends. Bars show the mean normalized enrichment across barcodes, scaled so that 0 is the parent tile and −1 is the mean of the empty controls, and error bars show the standard error across barcodes. Bars are red where the variant is enriched significantly less than the parent tile (two-sided Welch’s *t*-test on per-barcode means, $p<0.01$) and the effect falls outside the WT ±1 SD band shown in grey (a median of 4 barcodes per variant, 17 barcodes for the parent tile). The grey dotted line shows the empty-control hit threshold. Right, the residue span retained by each variant, colored as in the bars. Yellow bands mark the N-x-[I/V] motifs and salmon boxes mark the processed peptides. **(B)** As in (A), for $VGF_{546–615}$, with 18 barcodes for the parent tile. **(C)** Internal 5-amino-acid deletion scan across $VGF_{512–581}$. Each horizontal mark spans the five deleted residues in VGF precursor numbering and shows the mean normalized enrichment across barcodes, and the vertical bar shows the standard deviation across barcodes at the window center. Colors, reference lines and the WT ±1 SD band are as in (A) ($n=22$ windows stepping by 3 residues, a median of 4 barcodes per deletion window). Yellow bands mark the N-x-[I/V] motifs as in (A). **(D)** As in (C), for $VGF_{546–615}$.

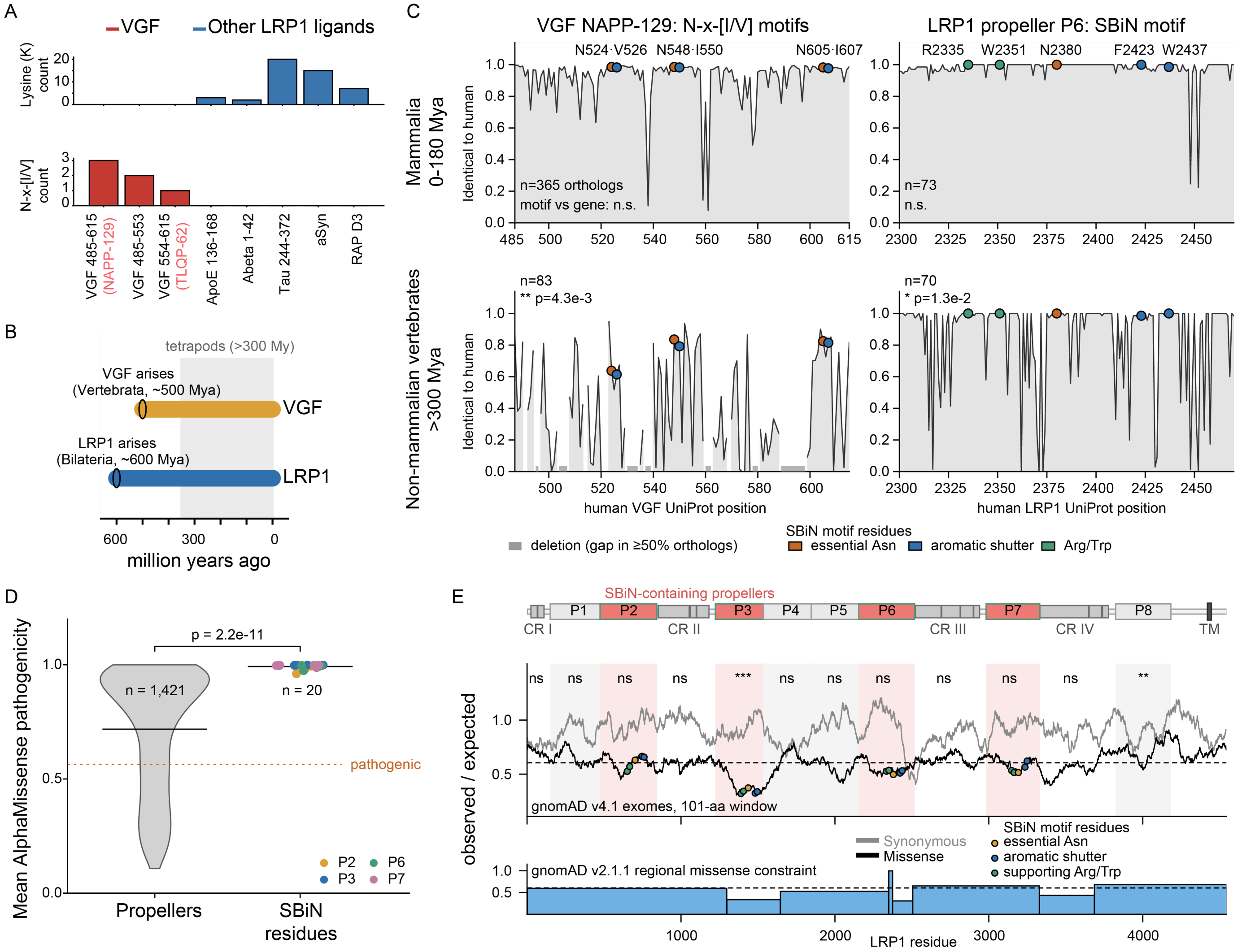


**Supplementary Figure 23. The VGF N-x-[I/V] and LRP1 SBiN motifs are evolutionarily conserved, and Propeller 3 is constrained in humans, Related to Figure 6 (A)** Counts of lysines and N-x-[I/V] motifs in LRP1 ligands. VGF boundaries per [140]. The remaining ligands are counted over their mapped LRP1-binding regions: the ApoE receptor-binding region (UniProt 154–186, mature 136–168) from P02649 [141], Aβ1–42 (APP 672–713) from P05067 [142], the Tau microtubule-binding repeats R1–R4 (244–372, 2N4R isoform P10636-8) from MAPT [46], full-length α-synuclein (1–140) from P37840, and RAP/LRPAP1 domain 3 (232–323) from P30533 [96]. **(B)** Orthologs of human VGF (O15240) and LRP1 (Q07954) obtained from OMA [143]. Gene age was taken as the deepest taxonomic level of each gene’s OMA Hierarchical Orthologous Group. Ovals mark the inferred origin, and bars extend to the present. **(C)** Per-residue conservation, as the fraction of orthologs identical to human, along the VGF C-terminus and LRP1 β-propeller P6, shown as the representative SBiN propeller, in mammals (top) and non-mammalian vertebrates (bottom). Circles mark the functional residues, colored by functional module within the binding interface. Grey baseline strips mark deletions (positions gapped in ≥50% of orthologs). *P* values show statistical significance for motif conservation (one-sided Mann–Whitney *U* test for motif residues versus all other gene positions). **(D)** Mean AlphaMissense pathogenicity of the SBiN motif residues ($n=20$) compared with all other residues of the four SBiN-containing LRP1 β-propellers P2, P3, P6, and P7 ($n=1,421$). One-sided Mann–Whitney U test. **(E)** Genetic constraint across LRP1 in humans. Lines show the observed over expected variant count in a 101-residue centered sliding window along the protein, for missense (black) and synonymous (grey) variants, and the dashed line shows the gene-wide missense ratio. Points on the missense line mark the SBiN residues, colored by functional module. Domain architecture is shown above with the four SBiN-containing β-propellers in salmon. Asterisks show a two-sided exact binomial test of each shaded region against the rest of the gene (*$p<0.05$, **$p<0.01$, ***$p<0.001$; ns=not significant). Variants are from gnomAD v4.1 exomes (730,947 individuals, allele frequency $<0.001$) and expected counts are corrected for trinucleotide context.

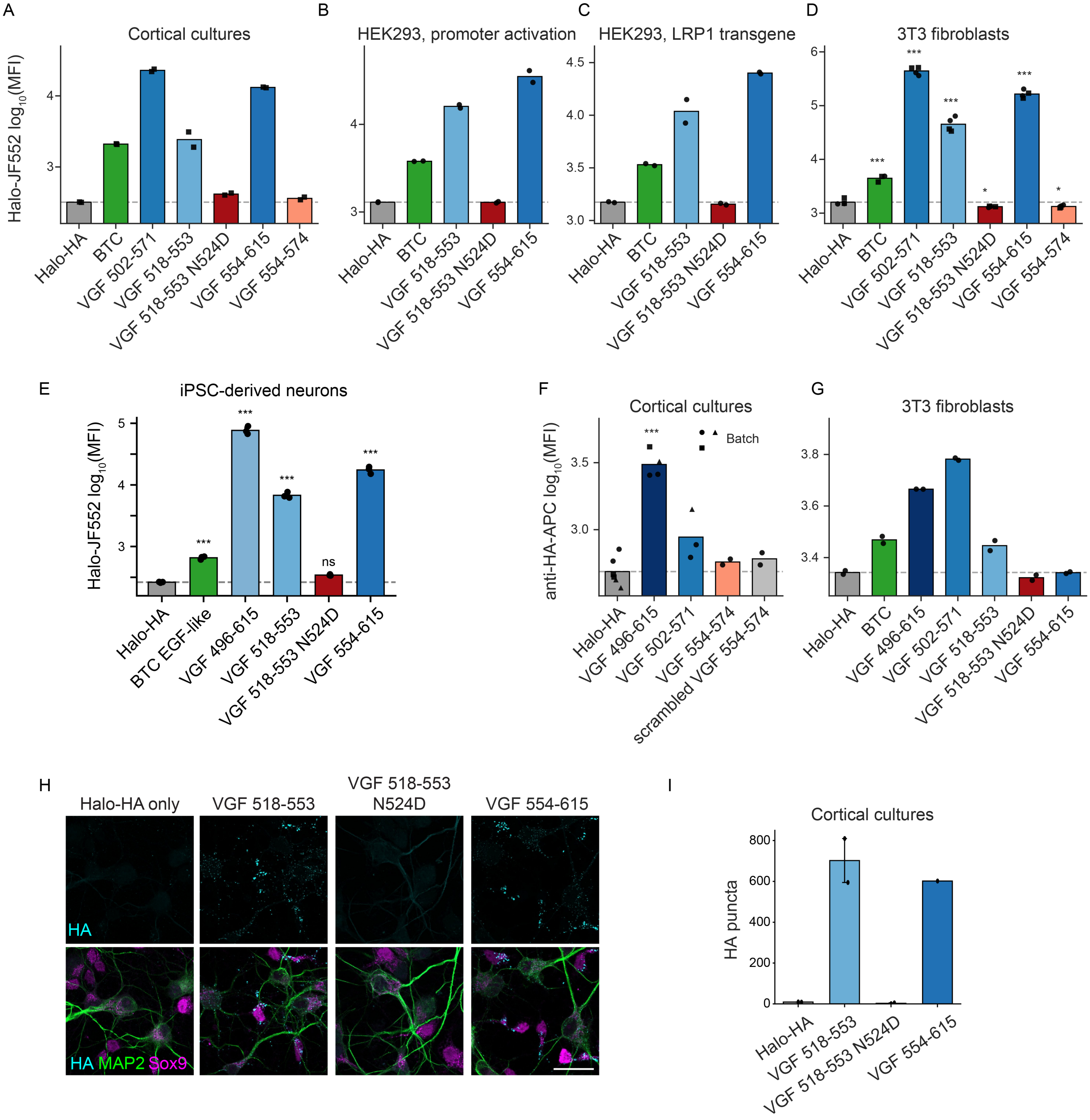

A
Cortical cultures
Halo-JF552 $log_{10}$(MFI)
4
3
Halo-HA
BTC
VGF 502-571
VGF 518-553
VGF 518-553 N524D
VGF 554-615
VGF 554-574
B
HEK293, promoter activation
4
3
Halo-HA
BTC
VGF 518-553
VGF 518-553 N524D
VGF 554-615
C
HEK293, LRP1 transgene
4.5
4.0
3.5
3.0
Halo-HA
BTC
VGF 518-553
VGF 518-553 N524D
VGF 554-615
D
3T3 fibroblasts
6
5
4
3
***
***
***
*
***
*
Halo-HA
BTC
VGF 502-571
VGF 518-553
VGF 518-553 N524D
VGF 554-615
VGF 554-574
E
iPSC-derived neurons
Halo-JF552 $log_{10}$(MFI)
5
4
3
***
***
***
ns
***
Halo-HA
BTC EGF-like
VGF 496-615
VGF 518-553
VGF 518-553 N524D
VGF 554-615
F
Cortical cultures
anti-HA-APC $log_{10}$(MFI)
3.5
3.0
***
Batch
Halo-HA
VGF 496-615
VGF 502-571
VGF 554-574
scrambled VGF 554-574
G
3T3 fibroblasts
3.8
3.6
3.4
Halo-HA
BTC
VGF 496-615
VGF 502-571
VGF 518-553
VGF 518-553 N524D
VGF 554-615
H
Halo-HA only
VGF 518-553
VGF 518-553 N524D
VGF 554-615
HA
HA MAP2 Sox9
I
Cortical cultures
HA puncta
800
600
400
200
0
Halo-HA
VGF 518-553
VGF 518-553 N524D
VGF 554-615

**Supplementary Figure 24. Two independent VGF fragments with required N-x-[I/V] motifs bind and are taken up by cells, Related to Figure 6 (A)** Halo-JF552-tagged VGF construct binding and uptake in primary cortical cultures measured by flow cytometry. DIV7 cortical cultures were treated at 37°C for 1 h with 180 nM pre-labeled Halo-JF552 ligand, then washed, dissociated, and analyzed. **(B)** Halo-JF552-ligand uptake in HEK293-6E cells with LRP1 promoter activation (endogenous LRP1 activated by genome editing to insert an EF1α promoter). Cells were incubated with 20 nM pre-labeled Halo-JF552 ligand at 37°C for 1 h, then washed, dissociated, and analyzed as in (A). **(C)** As in (B), for HEK293-6E cells carrying a stable LRP1 transgene ($n=2$). **(D)** Halo-JF552-ligand uptake in 3T3 fibroblasts incubated with 40 nM pre-labeled Halo-JF552 ligand at 37°C for 1 h, then washed, dissociated, and analyzed as in (A). Points show individual wells pooled from two independent experiments (marker shape indicates the experiment; $n=4$ wells, 3 for betacellulin). **(E)** Halo-JF552-ligand uptake in wild-type human iPSC-derived neurons at DIV18, incubated with 40 nM ligand at 37°C for 1 h, then analyzed as in (A). Points show individual wells ($n=3$) from one of the two batches in **Figure 5E**, and the dashed line marks the mean Halo-HA level. Student’s two-sample t-test on log10(MFI) against the Halo-HA wells of the same run (***$p<0.001$, ns=not significant). **(F)** Anti-HA-APC surface binding of VGF fragments on freshly dissociated cortical cultures. Cells were incubated with 10 µg/mL Halo-HA-tagged protein (201–259 nM, dose-matched by mass) at 37°C for 15 min, washed, stained with anti-HA-APC, and analyzed by flow cytometry. Bars show the mean of per-well median APC fluorescence intensity, points show individual wells pooled from three independent experiments (marker shape indicates the experiment), and the dashed line marks the mean Halo-HA level. Student’s two-sample *t*-test on log10(MFI) against the Halo-HA wells of the same experiments (***$p<0.001$). Constructs measured in a single experiment ($n=2$ wells) are shown without asterisks. **(G)** Anti-HA-APC surface binding of VGF constructs on dissociated 3T3 fibroblasts, treated with 2 µg/mL Halo-HA-tagged protein (40–52 nM, dose-matched by mass) at 37°C for 15 min and analyzed as in (F). **(H)** Representative confocal images of HA-tagged VGF ligand binding to primary cortical cultures. DIV7 cortical cultures were treated with 2 µg/mL Halo-HA-tagged protein (44–52 nM, dose-matched by mass) at 37°C for 1 h, washed, fixed, and immunostained for HA (cyan), MAP2 (green), and SOX9 (magenta). Scale bar, 20 µm. **(I)** Quantification of HA puncta for the constructs imaged in (**H**). Bars show mean total HA puncta, points show biological replicates ($n=1–2$ biological replicates), and error bars show range.

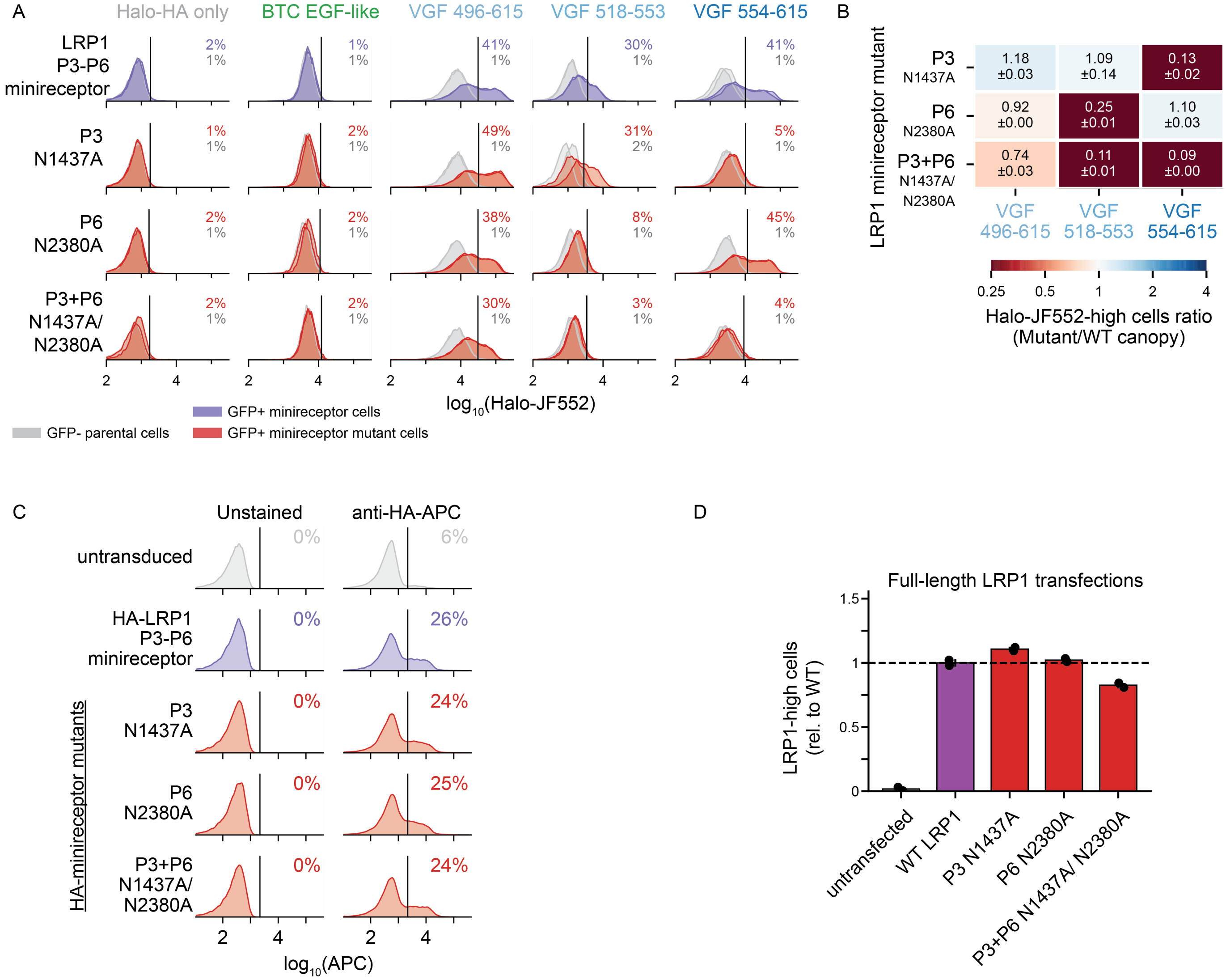


**Supplementary Figure 25. SBiN motif mutations in the LRP1 β-propeller canopy change VGF fragment uptake without changing receptor surface levels, Related to Figure 6 (A)** Halo-JF552-ligand uptake in HEK293T cells stably expressing GFP and the LRP1 P3-P6 β-propeller canopy minireceptor or its SBiN motif mutants (shown in color), each mixed with parental HEK293T as an internal control (shown in gray). Cells were treated with 75 nM pre-labeled Halo-JF552 ligand at 37°C for 1 h. Curves show replicates and percentages show JF552-high cells above the gate (vertical line), set per sample at the 99th percentile of the GFP- cells ($n=2$ replicates). **(B)** Heatmap shows the fraction of GFP+ cells above the 99th percentile of the GFP- cells of the same well, divided by the same fraction in the wild-type canopy line, for the same samples as in (A). Text shows the mean and standard deviation across wells ($n=2$ replicates per condition). **(C)** Anti-HA-APC surface staining of live HEK293T cells stably expressing the HA-tagged LRP1 P3-P6 β-propeller canopy minireceptor or its SBiN motif mutants. Curves show unstained and anti-HA-APC-stained cells, and percentages show cells above the APC-positive gate (vertical line) ($n=1$ replicate). **(D)** Surface LRP1 on HEK293T cells transiently transfected with wild-type full-length LRP1 or the indicated SBiN motif mutants, stained live and without permeabilization then measured by flow cytometry. Bars show the fraction of LRP1-high cells relative to the wild-type LRP1 transfection ($n=2$ technical replicates). The gate for LRP1-high is set at the 99.9th percentile of the untransfected cells.
